# Embolism before stomatal closure in *Triadica sebifera*: a same-site leaf-chamber microscope

**DOI:** 10.64898/2026.12.12.773595

**Authors:** Zhongyuan Wang, Jiangbo Xie, Hairong Qian, Mengyi Cai, Jinghua Niu, Yan Li

**Affiliations:** State Key Laboratory for Development and Utilization of Forest Food Resources, Hangzhou 311300, China; College of Forestry (College of Life Sciences), Zhejiang A&F University, Hangzhou 311300, China; Tianmushan Forest Ecosystem Orientation Observation and Research Station of Zhejiang Province, Hangzhou 311300, China

**Author notes:** Zhongyuan Wang and Jiangbo Xie contributed equally to this work.

**Keywords:** xylem embolism, optical vulnerability, NewXylem, Cavitools, same-site synchronized monitoring, hydraulic safety margin

## Abstract

Spatial separation, physiological-state decoupling and algorithmic blind spots in optical-vulnerability (OV) studies have left the temporal relationship between stomatal closure and leaf xylem embolism unresolved.

We developed a portable leaf-chamber microscope (PLCM) that serially connects to the LI-6800 gas-exchange system via a 6800-19 adapter, enabling same-leaf, same-site, same-microenvironment synchronized monitoring of *Triadica sebifera* leaves. The NewXylem platform offers two advances over traditional OV algorithms: enhanced minor-vein embolism detection and bidirectional detection of darkening and brightening.

Leaf-vein embolism proportion (PEP) at stomatal closure reached 63.04% (NewXylem) vs 22.01% (Cavitools; P = 0.001, d = 1.53). In all 11 runs of *T. sebifera*, Cavitools *Ψ_PEP_*_,12_ was more negative (median paired per-run difference = +0.24 MPa, P < 0.001), with a steeper Weibull shape parameter c (P < 0.001). In two short-dehydration runs, Cavitools reported near-zero normalized PEP (0.03% and 0.16%) vs 32.08% and 72.19% for NewXylem, while Cavitools itself confirmed 62.44% PEP at closure on a third run.

In *T. sebifera*, embolism can substantially precede closure under these conditions. The platform makes this timing question testable without spatial or microenvironmental decoupling and shows that algorithmic blind spots are conditional rather than universal.

## 1. Introduction

Under water stress, the carbon–water coupling strategy of plants is a core mechanism by which terrestrial ecosystems respond to drought (McDowell *et al*., 2008; Choat *et al*., 2018). Stomatal closure and xylem embolism are two critical hydraulic events, and their temporal sequence determines the drought survival threshold of individual plants (McDowell *et al*., 2008) and influences drought adaptation strategies and mortality risk predictions through the stomatal safety margin (Skelton *et al*., 2015; Petek-Petrik *et al*., 2023; Waite *et al*., 2024). The temporal sequence of stomatal closure and embolism has been debated for decades (Nardini & Salleo, 2000), and direct observations have now shown that stomatal closure typically precedes embolism in many species (Cardoso *et al*., 2019; Creek *et al*., 2019; Corso *et al*., 2020; Zhang *et al*., 2025). However, recent evidence suggests this sequence may vary across species (Salomón *et al*., 2025), organs (Skelton *et al*., 2018), and environmental conditions (Jin *et al*., 2023).

This debate traces back to two competing hypotheses proposed by Nardini and Salleo (2000). H_1_ (embolism-driven stomatal closure) posits that negative pressure in the xylem causes air seeding into stem/branch conduits, forming emboli, and the hydraulic signal passively triggers stomatal closure (Sperry & Tyree, 1988; Brodribb & Holbrook, 2003); H_2_ (stomatal closure prevents xylem embolism) posits that stomata actively cut off the transpiration pull before leaf vein embolism occurs (Choat *et al*., 2012; Martin-StPaul *et al*., 2017). H_2_ comprises two mechanistic variants: (a) chemical signal pre-activation—increased root-sourced ABA synthesis, transported via xylem to leaves, triggering stomatal closure, a mechanism not directly involving embolism timing (Liang *et al*., 1997); (b) physical causality—after stomatal closure, the transpiration pull is greatly reduced, and the rate of xylem negative pressure increase slows down, so that leaf vein embolism is delayed, predicting that leaf vein embolism proportion is still near 0% at the moment of stomatal closure (Hochberg *et al*., 2017; Martin-StPaul *et al*., 2017; Cardoso *et al*., 2019; Creek *et al*., 2019; Petek-Petrik *et al*., 2023). Conversely, Corso *et al*. (2020) found that stomatal closure in wheat is not driven by xylem embolism, as the first cavitation events occurred well after the decline in stomatal conductance, further challenging the embolism-driven hypothesis (H_1_). These hypotheses make distinguishable predictions: H_1_ predicts that PEP at stomatal closure (T_close_) is significantly greater than 0%; H_2_b predicts that PEP at T_close_ approaches 0%.

The literature testing these hypotheses presents a clear methodological evolution gradient (Table 1), revealing two major methodological problems: spatial separation and physiological-state decoupling. In Stage 1, Brodribb and Holbrook (2003) provided support for H_1_ through in vitro xylem hydraulic conductivity measurements (RKM), but excised conditions fundamentally differ from in vivo physiological states. In Stage 2, Hochberg *et al*. (2017), Creek *et al*. (2019), and Corso *et al*. (2020) employed *in vivo* optical vulnerability (OV) synchronized monitoring, reporting that embolism began only after stomatal closure, thereby supporting H_2_. However, these experiments placed stomatal conductance and embolism visualization on different leaves or different organs (stem vs. leaf); spatial separation created hydraulic gradient and physiological state differences, such that the two leaves followed different temporal paths to reach the same water potential during dynamic dehydration. In Stage 3, Allen *et al*. (2025) advanced measurements to different longitudinal segments of the same leaf, eliminating inter-leaf heterogeneity, but longitudinal hydraulic gradients, differences in light interception, cuvette microenvironments (controlled constant microenvironment) versus embolism-measurement microenvironments and mechanical stress (glass slide + tape fixation) still left the measured tissues in different physiological states. Moreover, optical vulnerability assessment was forced to be limited to major veins because leaf minor veins were obscured by bundle-sheath chlorophyll. Furthermore, recent studies including Salomón *et al*. (2025), Waite *et al*. (2024), Manandhar *et al*. (2024), and Stewart *et al*. (2025) mostly reported that stem embolism occurred later than leaf stomatal closure. However, because stems and leaves differ fundamentally in hydraulic state at the organ level, this temporal conclusion reflects inter-organ hydraulic gradients rather than a causal stoma–embolism relationship, and cannot serve as direct evidence for H_2_ (this study is limited to the temporal sequence between stomatal closure and leaf vein embolism).

**Table 1.**
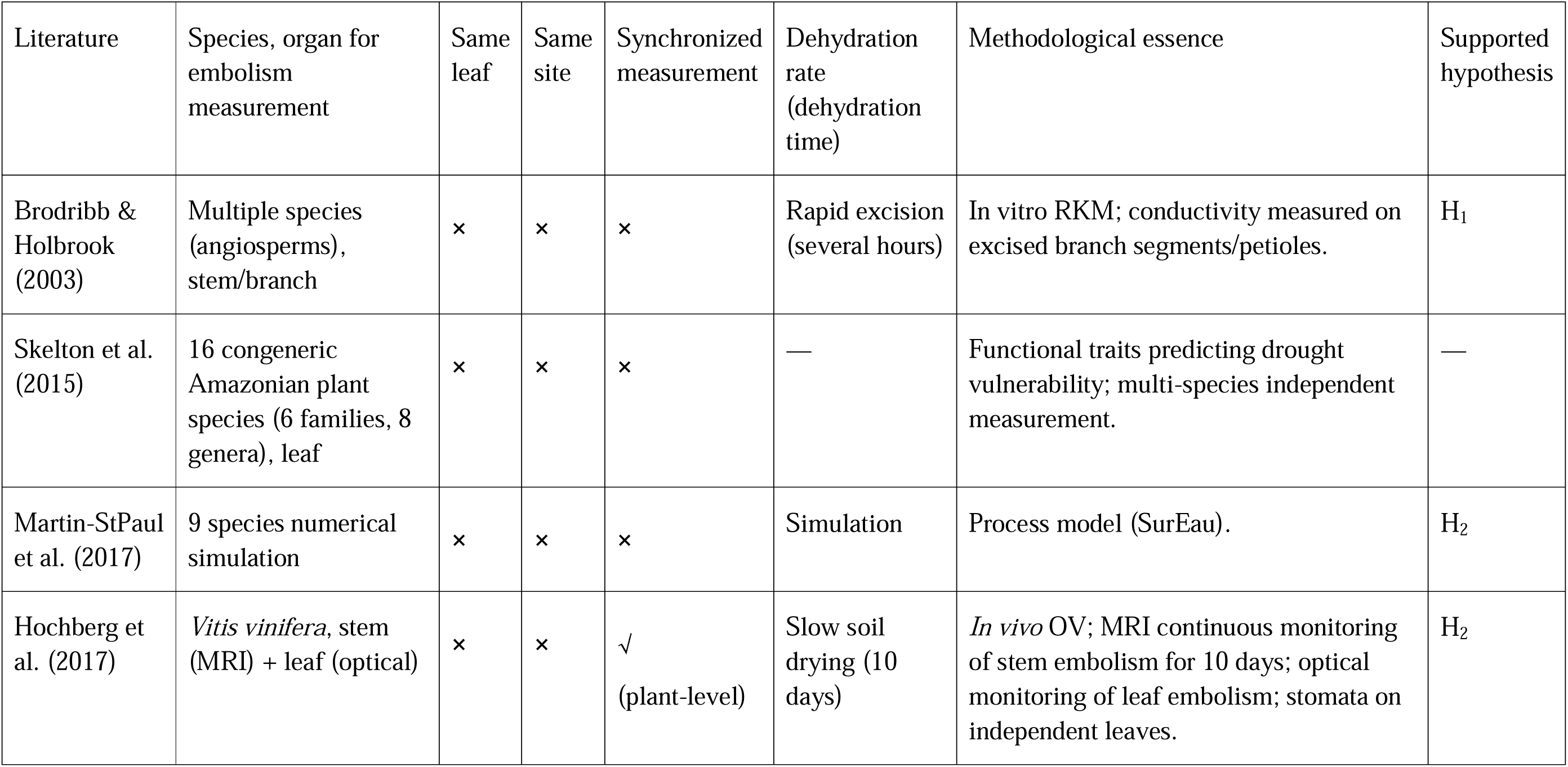
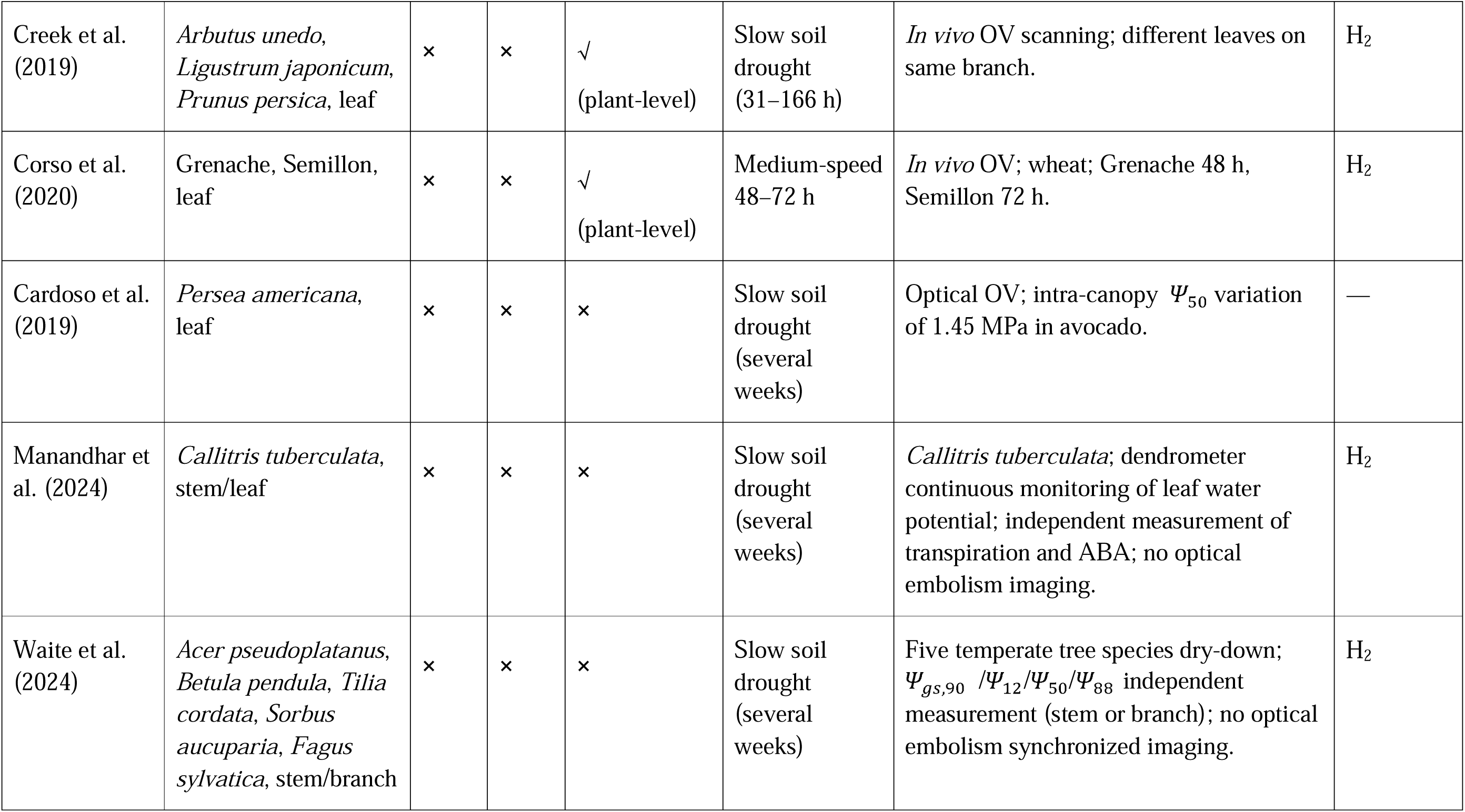
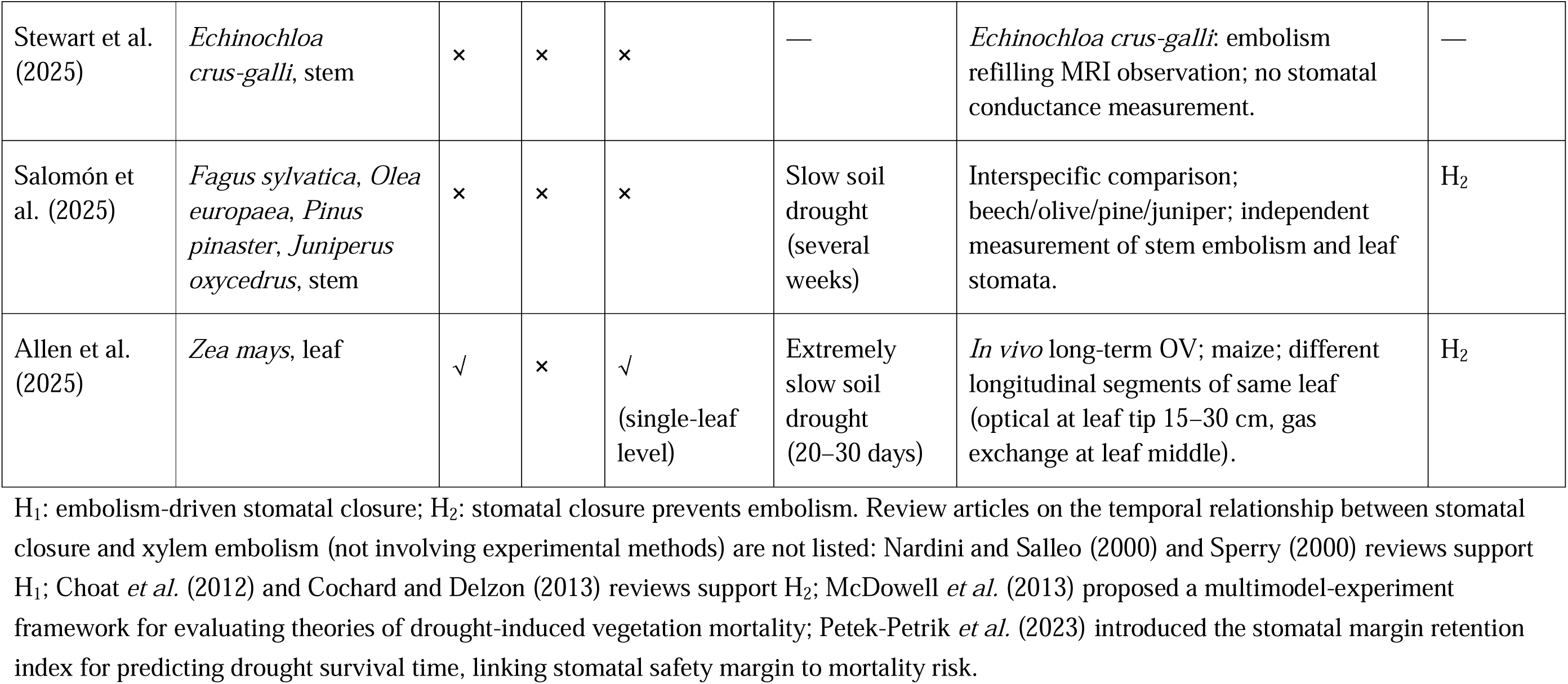
Comparison of measurement conditions for stomatal closure and xylem embolism in representative experimental literature.

A parallel *in vivo* optical tradition uses leaf optical dendrometry to track transpiration and water potential (Bourbia & Brodribb, 2023; Bourbia *et al*., 2023; Bourbia *et al*., 2025; Harrison Day *et al*., 2026). These studies establish the physiological and optical basis of *in vivo* optical monitoring, but they measure water potential/transpiration rather than embolism–stomatal timing. Here we focus on the latter; the two approaches are complementary, not equivalent; the dendrometry calibrations are empirical and organ-specific.

Beyond spatial separation and physiological-state decoupling, there is a deeper circularity concern. The conclusion that embolism begins only after stomatal closure rests largely on traditional OV algorithms (Hochberg *et al*., 2017; Creek *et al*., 2019). However, estimates from traditional OV algorithms can differ systematically from net-state methods, and the direction of this difference depends on species, organ, and xylem depth (Pratt *et al*., 2020; Guan *et al*., 2021; Feng *et al*., 2023; West *et al*., 2024; Losso *et al*., 2025; Miranda *et al*., 2026). If OV algorithms can differ systematically from other methods—and the direction itself varies—then using OV alone to establish the temporal sequence between embolism and stomatal closure is circular; the apparent delay may be an algorithmic or anatomical artifact. The companion review by Xie *et al*. (2026, concurrently posted on bioRxiv) provides the full theoretical derivation. This circularity concern is algorithmic in nature and cannot be resolved by hardware alone; it requires an improved algorithm. Nevertheless, before addressing the algorithmic limitation, the spatial-separation problem must first be eliminated. To first address the spatial separation and physiological-state decoupling described earlier, and to enable direct testing of the temporal sequence, this study developed a portable leaf-chamber microscope (PLCM) that serially connects to the LI-6800 gas-exchange system via a 6800-19 adapter, enabling “three-same” (same-leaf, same-site, same-microenvironment) monitoring (Fig. 1). The PLCM design and synchronized monitoring protocol are described in Methods.

**Fig. 1.**
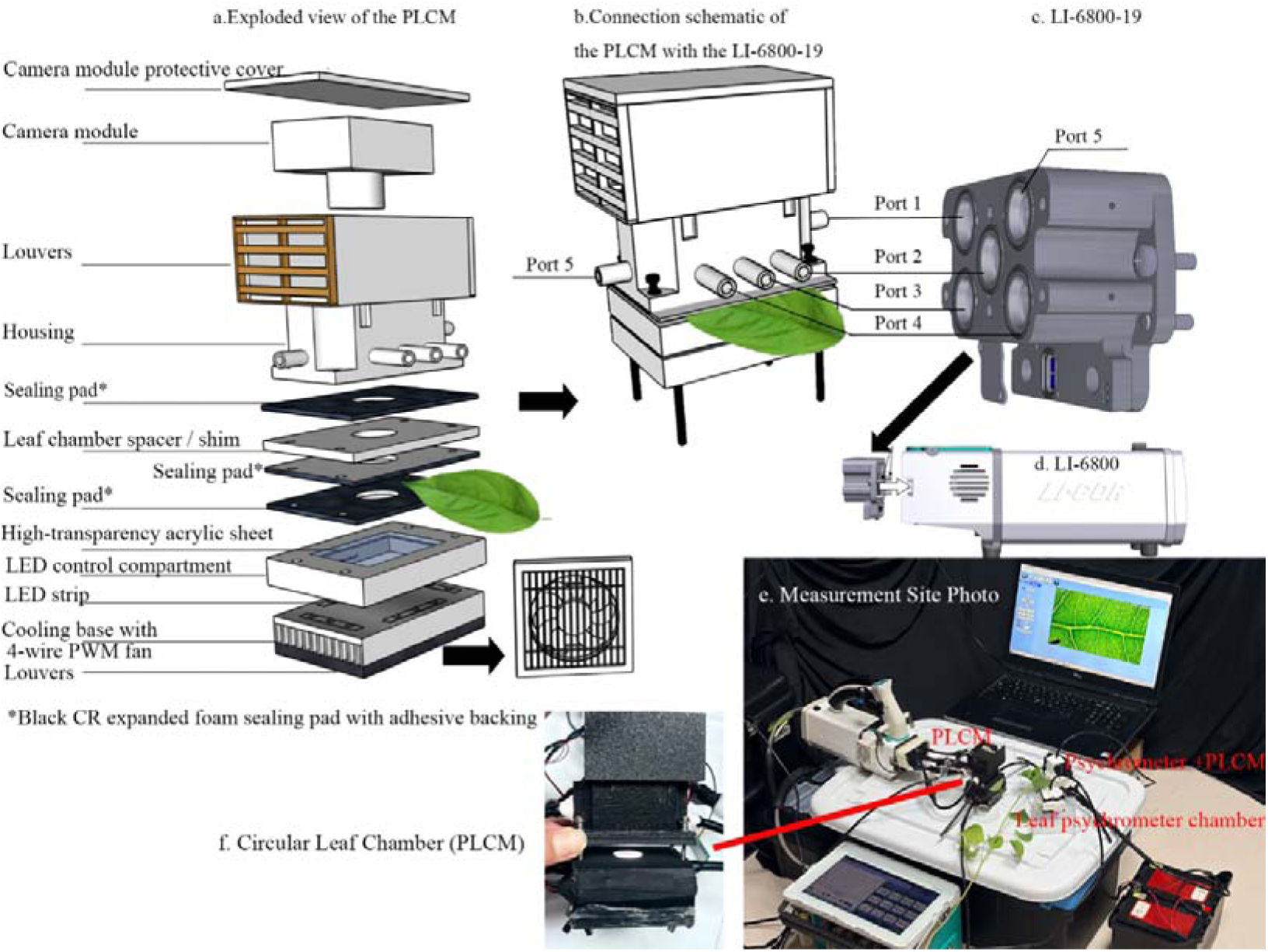
Schematic of the portable leaf-chamber microscope (PLCM) serially connected to the LI-6800. (a) Exploded view of the PLCM (light-source control chamber, heat-dissipation module, circular leaf chamber, macro camera, and LI-6800 interface); (b) PLCM–6800-19 connection diagram; (c) LI-6800-19; d. LI-6800; e. Photograph of the experimental setup showing the PLCM serially connected to the LI-6800 for synchronized embolism and gas-exchange monitoring; the psychrometer (PSY1) replacing the PLCM camera for leaf water-potential measurement; and the original PSY1 leaf chamber for water-potential measurement; f. The circular leaf chamber of the PLCM. The PLCM employs a circular leaf chamber with upper and lower annular soft-foam sealing pads that provide uniform normal clamping force, suppressing edge warping and image shift during dehydration. The circular–annular design offers radially symmetric mechanical advantage over rectangular chambers. Serial connection via the 6800-19 adapter ensures identical microenvironmental conditions (VPD, temperature, humidity, CO_2_) for optical imaging and gas-exchange measurements. PLCM captures transmitted-light images at 10 s intervals while the LI-6800 records stomatal conductance (g_s_), net photosynthetic rate (A), transpiration rate (E), and leaf temperature (T_leaf_) at 1 min intervals, aligned to t = 0.

However, even when spatial separation and physiological-state decoupling are completely eliminated, detection blind spots in traditional OV algorithms can still produce a “synchronized yet still invisible” paradox: Cavitools (Giese *et al*., 2024) can miss early minor-vein embolism under rapid dehydration because its gate acts on the adjacent-frame increment: a fixed grayscale threshold (default 5 gray levels per 10-s interval) truncates slowly darkening early events, and a fixed median kernel (default 9) erodes the small, dispersed events that do cross the gate; whereas OSOV relies on operator-subjective global thresholds, making the retention of early minor-vein embolism highly uncertain (Method S1, Sections 1-3). The blind spot has a physical basis: air entry into xylem conduits begins at nanoscale pore constrictions in intervessel pit membranes (Kaack et al., 2021), so the earliest embolism events occupy minute conduit volumes and are intrinsically small-area and slow-darkening—precisely the class of events that an increment gate cannot see. These algorithmic limitations of traditional OV can shift *ψ*_12_ toward more negative values in species where early embolism is systematically missed (Venturas *et al*., 2019; Feng *et al*., 2023), while accumulated early embolism signals are suddenly detected later, producing stepwise jumps or artefactually steep vulnerability curves at more negative water potentials (Lamarque *et al*., 2018; Venturas *et al*., 2019; Peters & Choat, 2025). Traditional OV algorithms further use unidirectional detection, recording only embolism accumulation and ignoring brightening, which biases PEP toward cumulative events rather than net embolism state (Xie *et al*., 2026). To address these algorithmic limitations, we developed the NewXylem v1.0 platform (MATLAB implementation), which implements adaptive threshold calibration and bidirectional detection to capture minor-vein embolism and putative refilling event (Fig. 2). Full technical details are provided in Methods.

**Fig. 2.**
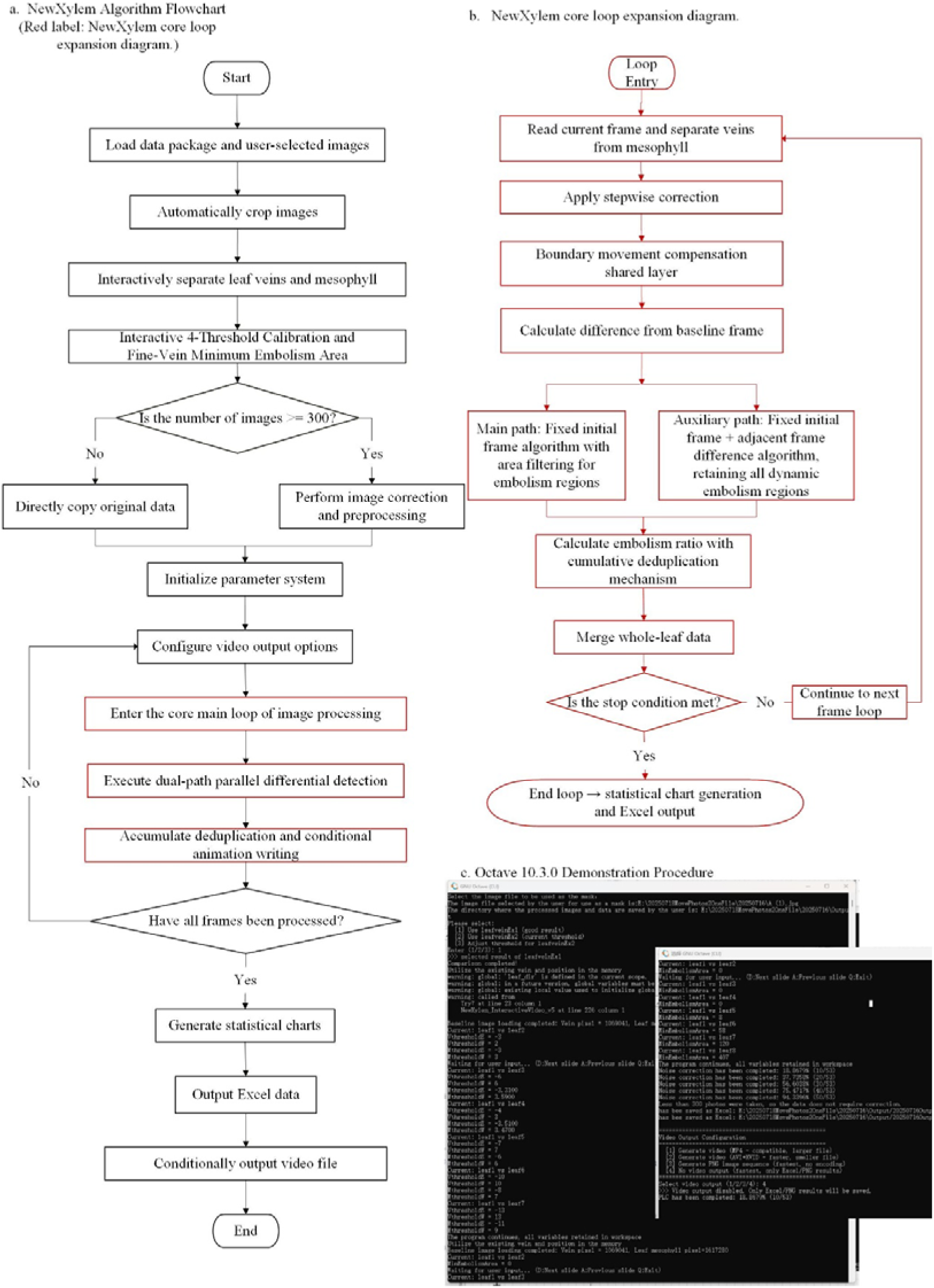
NewXylem v1.0 algorithm flowchart. The MATLAB, GNU Octave, and Python implementations use the same algorithm (interface screenshot: GNU Octave 10.3.0). Following interactive vein/mesophyll separation, the pipeline comprises two calibration stages and one automated processing stage. Across the complete workflow, five operations are user-adjustable: vein extraction, threshold calibration, initial minimum-embolism-area setting, displacement-compensation adjustment, and frame-varying minimum-embolism-area scheduling. The main path combines fixed-initial-frame differencing with adaptive area filtering and bidirectional detection of darkening and brightening; the auxiliary path additionally uses adjacent-frame differencing without area filtering. Detailed operating procedures are provided in Method S2 and Method S3.

It is important to emphasize that the synchronized hardware (PLCM) itself is sufficient to partially test both hypotheses: by placing optical embolism monitoring and gas-exchange measurement under same-leaf, same-site, same-microenvironment conditions, even the traditional Cavitools algorithm can directly test whether spatial/physiological-state decoupling has led to over-support of H_2_. If Cavitools still shows low embolism under synchronized conditions, this supports the physiological basis of H_2_; if Cavitools can detect significant embolism under synchronized conditions, this indicates that the experimental support for H_2_ is at least partially constrained by methodological conditions. However, synchronized hardware can only answer “whether spatial separation caused missed detection” not “whether traditional OV algorithms themselves have blind spots”. The value of *NewXylem* lies in revealing under what conditions Cavitools may miss detections—specifically, the detection blind spot—on run with short T_close_ (rapid dehydration trajectories) and early small-embolism stages. Therefore, the evidence chain of this study comprises two independent layers: (1) the PLCM synchronized design tests the methodological basis of H□; (2) NewXylem shows the conditional algorithmic blind spots of Cavitools, expanding detectable conditions. Together they constitute complementary evidence, rather than the sensitivity advantage of a single algorithm.

Here we test these predictions using the PLCM in *Triadica sebifera*. Even with the traditional Cavitools algorithm, PEP at stomatal closure is far above zero, which challenges H2b under these conditions. NewXylem further shows that Cavitools can underestimate early embolism under rapid dehydration, expanding the detectable range of embolism dynamics.

## 2. Materials and Methods

### 2.1 Plant material and pre-treatment

The experimental material was *Triadica sebifera* (L.) Small, a deciduous tree of the family Euphorbiaceae that is widely distributed in subtropical China and invasive in the southeastern United States. Thirty 2-year-old potted seedlings were used, planted in plastic pots (30 cm diameter, 35 cm height) with a substrate of nutrient soil : perlite = 3 : 1 (v/v). Plants were maintained under standard greenhouse conditions and fully irrigated half-strength Hoagland solution (Hoagland & Arnon, 1938).

Over the experiment period, eleven plants were tested individually. Before each experiment, one randomly selected plant was moved to a growth chamber (25 °C, 60% relative humidity, 400 µmol m^-2^ s^-1^ photosynthetic photon flux density) for a one-week acclimation period, and was then measured over a ∼24-h period from morning to the following morning.

### 2.2 Controlled progressive dehydration protocol

On the evening before each measurement, the plant was irrigated to saturation and kept in complete darkness overnight, so that leaf water potential equilibrated near zero (no transpiration) before dehydration began. The next morning, mounting (pot removal, root wrapping, PLCM installation and leak check) was completed before the chamber light was switched on; imaging and gas exchange recording started simultaneously with illumination.

The intact seedlings were carefully removed from pots (avoiding root damage) and the root system was loosely wrapped in wet paper towels, and the whole plant placed in the growth chamber for continuous dehydration (modified whole-plant air dehydration; Harrison Day *et al*., 2023), with monitoring lasting ≥ 24 h (until the leaf showed obvious wilting or desiccation).

The PLCM is an optical monitoring platform independently designed by our laboratory (see below). It serially connects to the LI-6800 gas-exchange system via a 6800-19 adapter, enabling “three-same” (same-leaf, same-site, same-microenvironment) monitoring (Fig. 1). The plant was fixed on the PLCM platform, and a mature functional leaf (the 4th–6th fully expanded leaf from the top) was mounted in the PLCM, and the coupled PLCM–LI-6800 system was sealed and leak-checked (Flow leak = 0). Imaging used transmitted-mode, constant-current white LED illumination (matched to the LI-6800 protocol: PPFD 400 µmol m^-2^ s^-1^). Leaf-chamber temperature was set at 25 °C, CO□concentration maintained at 400 μmol mol^-1^ (achieved by rapid replacement of small cylinders; the replacement process caused only a few data points of atmospheric CO□fluctuation, which were included in data quality control), relative humidity at 60%, and VPD at 1.5 kPa

### 2.3 Portable leaf-chamber microscope (PLCM) and synchronized monitoring protocol

To obtain a fixed-reference optical embolism measure expressed relative to the initial hydrated state on a fixed vein-mask denominator, the NewXylem main path adopts a fixed-initial-frame differential algorithm, which presupposes a drift-free field of view. The PLCM meets this requirement with a circular leaf chamber (optical window area ∼2.27 cm^2^): a CR expanded foam sealing pad is placed above and below the leaf, with a rectangular outer profile and a central circular optical aperture of 17 mm diameter; the elastic compression of the foam provides uniform normal clamping force, and the adhesive backing prevents pad slippage during dehydration. With an optical-window-to-leaf-area ratio of ∼0.07, most of the leaf area is constrained by radially symmetric elastic clamping, effectively suppressing edge warping and image shift during dehydration-induced shrinkage (see Fig. 1). The clamping effectiveness is verified quantitatively in Method S1 (Section 4.3): residual vein-interior displacement is ≤ 0.19 px at the 95th percentile and whole-network rigid translation ≤ 0.06 px across the eleven 2026 runs, keeping displacement-attributable false PEP below 1.9%. The perimeter clamp suppresses rigid-body boundary displacement, not tissue-level deformation; see Method S1, Sections 4.1 and 4.4.

The PLCM’s core components include: (1) a custom leaf chamber with an integrated LED light source (intensity adjustable), leaf temperature sensor (Type-E thermocouple, matched and connected to the LI-6800, calibrated with an ice-water mixture before use; humidity and CO_2_ sensors are integrated inside the LI-6800); (2) a high-resolution CMOS camera; (3) an LI-6800 gas-exchange system. The PLCM is serially connected to the LI-6800 gas circuit via a gas-tube connector (6800-19 interface), enabling synchronized acquisition of photosynthetic parameters. The optical imaging area and gas-exchange area completely overlap (same leaf, same site, ∼2.27 cm²), eliminating the longitudinal gradient difference of “leaf-tip optical imaging vs. leaf-middle gas exchange” in the design of Allen et al. (2025).

Leaf water potential (*ψ_leaf_*) was measured with a psychrometer (PSY1, ICT International) on a leaf adjacent to the photosynthetically measured leaf, serving as a hydraulic-state reference. To conduct water-potential measurements under controlled light conditions, we installed the PSY1 probe in a custom leaf chamber replacing the PLCM CMOS camera (this chamber therefore performed no optical imaging), but retained the LED light source (same intensity as the PLCM chamber) and the annular soft-rubber sealing pad. Throughout the measurement, the plant remained in a constant-temperature and constant-humidity growth chamber, with temperature and humidity settings consistent with the LI-6800 chamber parameters, ensuring that the modified PSY1 chamber and the PLCM chamber were under identical background environmental conditions. The temporal relationship between PEP and stomatal closure was based on the PLCM’s independent closed-loop gas circuit and was unaffected by the PSY1 water-potential measurement leaf; the only affected items were the *ψ_leaf_* –PEP curve and its parameters (*ψ_PEP,_*_12_/*ψ_PEP,_*_50_/*ψ_PEP,_*_88_, i.e. the leaf water potential at optical embolism proportions of 12%/50%/88%).

Because water potential was referenced to an adjacent leaf rather than to the imaged leaf itself, all water-potential-derived vulnerability parameters (*ψ_PEP,_*_12_/*ψ_PEP,_*_50_/*ψ_PEP,_*_88_) carry an organ-referencing uncertainty. Details of the organ-referenced water-potential comparison, including interpolation and statistics, are given in Method S1. The embolism–closure temporal conclusion, in contrast, rests on the PLCM’s independent closed-loop time axis (Fig. 3) and is unaffected by this referencing.

**Fig. 3.**
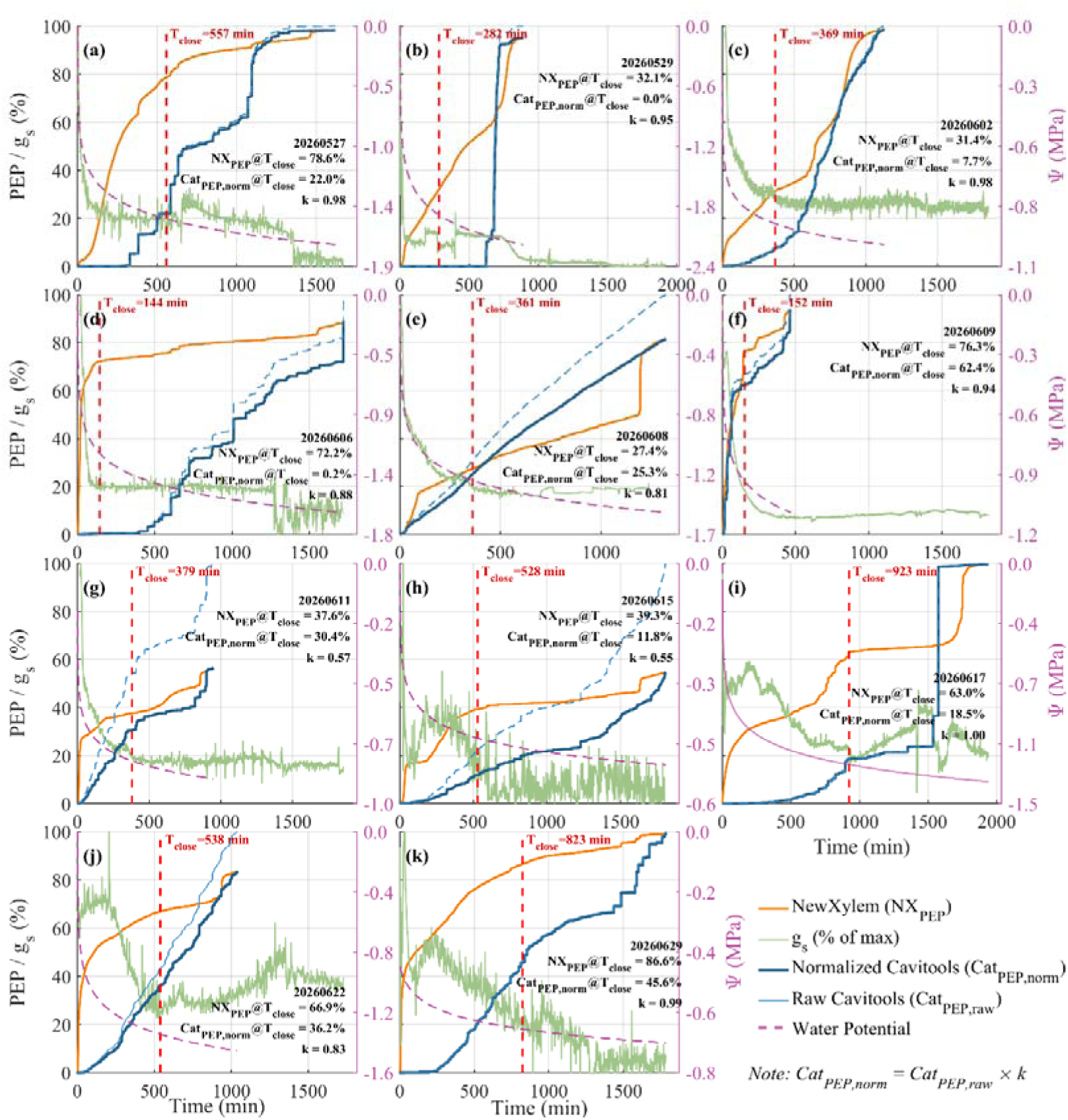
Temporal dynamics of leaf vein embolism, stomatal conductance, and water potential across 11 dehydration experiments. Orange, NewXylem PEP; raw Cavitools PEP (dashed Blue) vs. normalized Cavitools PEP (solid Blue); Light Green, *g*_s,rel_; purple dashed, leaf water potential. Red dashed line, T_close_. The purple dashed curve is the adjacent-leaf PSY1 water-potential reference; the embolism–closure temporal conclusion is drawn on the independent PLCM time axis and does not depend on this reference.

**Fig. 4.**
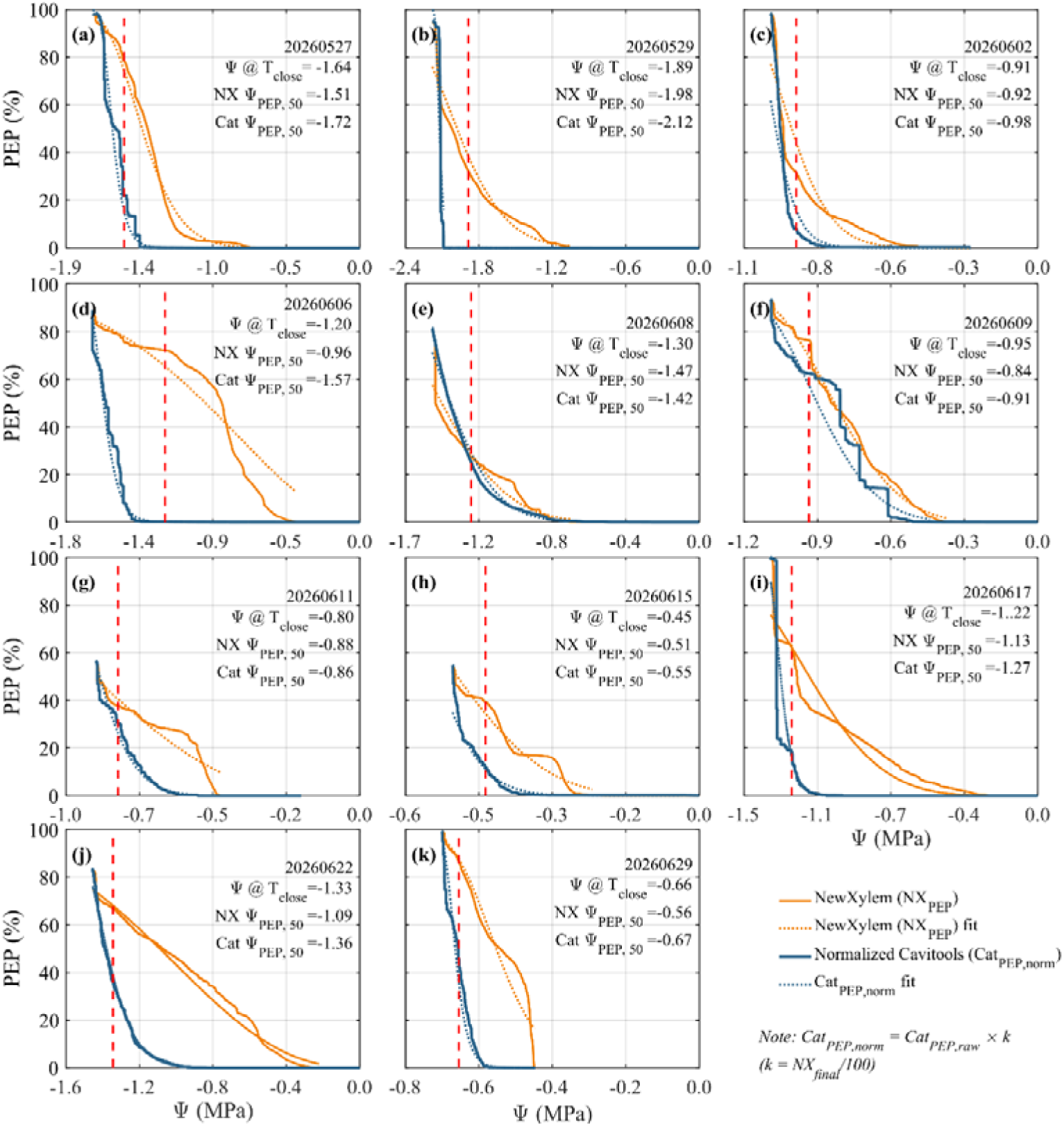
Weibull fits of PEP versus leaf water potential. Orange, NewXylem; blue, normalized Cavitools PEP. Points show observations and dotted curves show Weibull fits; red dashed vertical lines mark leaf water potential at T_close_.

Synchronized timestamp protocol: LI-6800 data were recorded at 1-min intervals, PLCM images were captured at 10-s intervals (controlled by a hardware timer, independent of NewXylem software settings), and PSY1 readings were taken every 10 min. All timestamps were uniformly calibrated to the experimental start time (t = 0, after the plant was placed in the chamber and stabilized).

### 2.4 Optical embolism dynamic tracking algorithm (NewXylem)

The design of NewXylem addresses two systematic limitations of traditional OV algorithms identified in the companion review (Xie et al., 2026): increment-gated suppression of early fine-vein embolism (a fixed grayscale threshold on the adjacent-frame increment, compounded by median filtering), and unidirectional detection that ignores brightening. The full theoretical derivation is provided there; here we describe the implementation.

All analyses in this study were performed with NewXylem v1.0 (MATLAB implementation). The compiled MATLAB Runtime executable, Octave-compatible source, and Python port accompany this preprint. Detailed PLCM and NewXylem documentation is available at https://newxylem.com/. NewXylem provides enhanced minor-vein embolism detection and bidirectional detection of darkening and brightening. After interactive vein/mesophyll separation, the pipeline comprises two calibration stages and one automated processing stage. Across the complete workflow, five operations are user-adjustable: vein extraction, threshold calibration, initial minimum-embolism-area setting, displacement-compensation adjustment, and frame-varying minimum-embolism-area scheduling.

Supporting Information. Method S1 validates the measurement architecture and benchmarks it against the published pipelines: the source-level comparison of the three pipelines, the detection-gate taxonomy and the full operational comparison (Tables S1–S3), the interval-dependence of increment-gated detection (Section 3.3, Table S4, Fig. S1), the state-versus-flow invariance duality (Table S5), and the displacement-attributable false-PEP bound (Section 4.3, Table S6, Figs S2–S3), reference-leaf and organ-referenced water-potential comparisons (Figs S4–S6; Table S7), and the vein-width negative control (Figs S7–S9; Table S8). Method S2 documents the operation of the pipeline: run-folder structure and output dictionary (Tables S9–S11) and the step-by-step GUI workflow (Figs S10–S17). Method S3 documents the normalization principles and inferential constraints for dual-algorithm comparison (Tables S12–S13).

**(1) Threshold and initial minimum-embolism-area calibration:** Using the fixed-initial-frame as the baseline, the statistical distribution of grayscale intensity changes between the current frame and the baseline frame is calculated separately for vein and mesophyll. The 1st and 99th percentiles are automatically extracted as initial search boundaries; pixels with grayscale decrease below the 1st percentile are marked as embolism candidates, and pixels with grayscale increase above the 99th percentile are marked as brightening candidates. These percentile boundaries are interactively optimized to adapt to different batches of lighting conditions and vein contrast. Then, still using the fixed-initial-frame as the baseline, the operator observes whether the differential image shows patchy embolism in the minor-vein region (red overlay covering continuous minor-vein networks rather than scattered noise), and sets the minimum embolism-area threshold accordingly (reference range ∼200–260 pixels, corresponding to the minimum pixel observation of patchy minor-vein embolism).
**(2) Dynamic displacement and minimum-area parameter setting:** The transition morphology of the stepwise dynamic area control and the dilation range of the boundary dilation compensation can both be interactively adjusted to adapt to different species’ dehydration rates and vein-wrinkling degrees. Although the PLCM’s physical design has largely suppressed macroscopic displacement, residual microscopic wrinkling is still corrected by the boundary dilation compensation algorithm: a logistic-derivative form generates a frame-varying boundary dilation radius, inspired by the S-shaped time course of leaf shrinkage observed during dehydration (Fig. 3d in Brodribb et al., 2021). This form captures the characteristic shrinkage dynamics—slow initial deformation, rapid shrinkage during the cavitation phase, and plateau after severe dehydration—so that the dilation radius tracks the shrinkage rate and suppresses vein-wrinkling movement artefacts accordingly.
**(3) Automated bidirectional darkening/brightening detection and filtering** adopt a dual-path parallel detection architecture. First, the main path uses the fixed-initial-frame differential algorithm—a fixed-initial-frame, fixed-denominator optical measure (Method S1, Table S5); the interactively calibrated parameters are automatically executed across the full sequence, including first-occurrence determination (a pixel is confirmed only when it first meets the grayscale-decrease condition in the current frame and has not been marked before, avoiding duplicate counting of the same embolism cavity) and connected-component area filtering (excluding isolated noise below the minimum embolism-area threshold, retaining patchy embolism events). In early stages, a high area threshold is maintained to strictly filter noise; after large-area embolism onset, the threshold is stepwise released to fully capture embolism spread. Second, the auxiliary path simultaneously adopts a dual-baseline strategy of fixed-initial-frame differential plus adjacent-frame differential, without applying area filtering, outputting two independent embolism dynamic curves and embolism animations. This dual-path architecture enables three-way cross-validation within a single algorithmic framework: (i) the fixed-initial-frame component of the auxiliary path cross-validates the main path, isolating the effect of area filtering; (ii) the adjacent-frame component of the auxiliary path shares the same differencing scheme as Cavitools, isolating the effect of threshold strategy (adaptive percentile thresholds + stepwise area control vs. hard-coded increment gating: fixed grayscale threshold + fixed median kernel) and detection direction (bidirectional vs. unidirectional); (iii) the main path can be compared directly with Cavitools to quantify the combined effect of differencing scheme, detection direction, and threshold strategy. Because all three strategies operate on the same PLCM image sequences and the same vein mask, any difference in their outputs can be attributed to specific algorithmic components rather than to input data differences. NewXylem processing of a 10 000-frame sequence requires approximately 8 h, with peak memory usage of approximately 20 GB RAM, reflecting the computational cost of dual-path parallel detection and fixed-initial-frame analysis.

NewXylem defines the optical embolism proportion (PEP) as the percentage of embolism pixels relative to the total pixels of the fixed vein mask, i.e. PEP = embolism area / total vein-mask area × 100%. PEP in NewXylem is computed by differencing each frame against the initial (fully hydrated) frame with first-occurrence accounting: a vein pixel enters the embolized count the first time its greyscale falls below the calibrated threshold, and the cumulative register is never decremented—re-darkening of an already-recorded pixel is not re-counted even if the pixel has re-brightened in between—so the output is a cumulative first-event measure that is non-decreasing by construction. Both pathways register candidate re-brightening events in separate diagnostic channels; the auxiliary adjacent-frame path additionally captures fine-scale brightness increases below the main path’s area threshold. In the analyses reported here, these diagnostics are not conditioned on a verified prior embolism register and therefore do not constitute strict post-embolism refilling events. They represent candidate optical recovery rather than confirmed conduit refilling. For the present unidirectional dehydration experiments, the primary endpoint was the cumulative first-event optical embolism percentage within the fixed leaf-vein mask (PEP), because the analysis targeted accumulated embolism history and avoided duplicate counting of previously registered pixels. This cumulative endpoint is not decremented by brightening and therefore does not represent the current net embolism state; history-aware net-state and strict post-embolism refilling metrics are intended primarily for dehydration–rehydration or fluctuating-water-potential designs (Method S2, Table S9).

By contrast, Cavitools (Giese et al., 2024) uses adjacent-frame differencing with a fixed grayscale increment threshold and median filtering, outputting a relative cumulative proportion (dynamic denominator). Both algorithms use the same set of PLCM image sequences (10-s interval) and the same vein mask; input conditions are completely identical, and detection differences are attributable to the algorithmic threshold strategy itself. The identical sampling interval is a deliberate and necessary control: because adjacent-frame pipelines gate on the per-interval increment, results at different intervals are not directly comparable (Method S1, Section 3). For visual comparison, this study reports both the raw Cavitools values and values converted by a normalization coefficient (the normalization coefficient is the ratio of NewXylem final PEP to 100; Method S3; Tables S12-S13). This normalization is only for auxiliary understanding of scale differences and does not represent an equivalent conversion between the two algorithms—Cavitools’ increment gate causes early embolism to be missed, which normalization cannot repair (see Method S1, Section 2.4 for details).

The detailed threshold strategies and detection-gate differences among NewXylem, OSOV (http://www.opensourceov.org), and Cavitools (Giese et al., 2024) are shown in Method S1 (Tables S1-S3). OSOV, the reference-standard Fiji/ImageJ workflow for optical vulnerability, was not included in the quantitative comparison. We attempted to implement OSOV’s standard protocol on PLCM datasets, but the stack-import step repeatedly failed for sequences of ∼10 000 frames, and the frame-by-frame manual cleaning (Clear Slices / Selection Brush) required by OSOV’s documented workflow was operationally unfeasible at this scale. Consequently, Cavitools—which processes frames sequentially via Python/OpenCV in a fully automated pipeline—was selected as the benchmark algorithm for comparison with NewXylem.

### 2.5 Stomatal closure determination criteria

Physiological evidence indicates that residual conductance (*g*_min_ = *g*_sw,min_ + *g*_cuticular_) persists after stomatal closure(Garen & Michaletz, 2025). For *Triadica sebifera*, on 9 of 11 runs *g*_s_ at T_close_ remained between ∼18% and ∼30% of *g*_s,max_; on two runs (20260529 and 20260615) *g*_s_ at T_close_ had already fallen to ∼8% and ∼5% of *g*_s,max_, respectively, reflecting deeper closure before the first stable plateau was reached. Therefore, defining “closure” as *g*_s_ < 10% *g*_s,max_ (the *g*_s90_ criterion) is biologically unattainable as a general definition—on most runs, by the time *g*_s_ approaches 10% of *g*_s,max_ the stomata have already closed, and what is measured is residual transpiration and cuticular conductance, not stomatal behavior itself. Accordingly, the *g*_s90_ criterion typically yields a time point later than the plateau-onset point (because *g*_s_ must decline further to satisfy the 10% threshold), except on the two runs above where deeper closure preceded the first plateau. This study therefore abandoned the *g*_s90_ criterion and adopted the plateau-onset method.

Specific algorithm: *g*_s_ was smoothed with an 11-point moving average and expressed as g_s,rel_ = g_s_/g_s,max_ × 100%; a 31-point local linear slope was then calculated. T_close_ was the first point with g_s,rel_ < 20% and slope > −0.2 %max min^-1^. If no point met both criteria, the first point with g_s,rel_ < 30% was used; otherwise, the minimum-*g*_s_ point was used. The closure method is annotated as g_s,plateau_, *g*_s,fallback30pct_, or *g*_s,min,fallback_.

### 2.6 Statistical analysis and hypothesis testing

Wilcoxon signed-rank tests (paired samples) were used to compare PEP differences between NewXylem and Cavitools on the same date, with significance level α = 0.05.

Vulnerability curve fitting: The Weibull function was used to fit the relationship between optical embolism proportion (PEP) and leaf water potential (Ψ_leaf_):

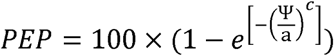

where *a* is the scale parameter (related to the water potential at optical embolism proportions of 50%, *ψ_PEP,_*_50_), and *c* is the Shape parameter (dimensionless) controlling curve steepness. Fitting used transformed linear regression, with constrained nonlinear fitting as fallback when necessary. *ψ_PEP,_*_12_, *ψ_PEP,_*_50_ and *ψ_PEP,_*_88_ were derived from the fitted parameters under the standard Weibull convention. The difference in *ψ_PEP,_*_12_ between NewXylem and Cavitools (Δ *ψ_PEP,_*_12_ = NX *ψ_PEP,_*_12_ – Cat *ψ_PEP,_*_12_; positive = NewXylem less negative = earlier detection) was calculated for each observation run.

Effect size: For paired comparisons of PEP at stomatal closure (T_close_) between NewXylem and Cavitools, Cohen’s d for paired samples was calculated as the mean difference divided by the standard deviation of the differences, with interpretation following conventional benchmarks: 0.2 = small, 0.5 = medium, 0.8 = large.

Between-group comparisons: because dehydration rate was not experimentally controlled, runs were classified by measured time to stomatal closure (T_close_): short-T_close_ (< 5 h, 144–282 min, n = 3) and long-T_close_ (≥ 5 h, 361–923 min, n = 8), separated by the widest gap in the observed distribution (Table 3). Grouping was used for stratified description and inference. Comparisons of fitted parameters (*ψ_PEP,_*_12_, *ψ_PEP,_*_50_,*ψ_PEP,_*_88_ and *c* values) between groups used Mann–Whitney *U* tests; paired NewXylem–Cavitools comparisons used Wilcoxon signed-rank tests (two-tailed). All statistical analyses were conducted in MATLAB R2016a (MathWorks, Natick, MA, USA) with α = 0.05.

## 3. Results

### 3.1 Leaf vein embolism at stomatal closure

Across 11 independent observation runs, the portable leaf-chamber microscope (PLCM) achieved synchronized monitoring of stomatal conductance and leaf vein embolism on the same leaf at the same site. Stomatal closure time (T_close_) was determined by the onset of the first stable plateau in relative stomatal conductance (g_s,rel_). On two runs, the primary joint criterion was not met, so the fallback logic was applied (< 30% threshold or minimum-value point). Leaf water potential (purple dashed curves in Fig. 3, details see Fig. S4) declined rapidly early in each run and progressively more slowly thereafter under chamber dehydration. In the additional same-plant dataset, water-potential trajectories differed between PLCM and no-PLCM conditions and among organs, even when mean values were similar in some runs (Method S1; Figs S5, S6; Table S7). This trajectory shape further supports using the time axis, rather than the water-potential axis, as the basis of the temporal analysis.

At stomatal closure, the leaf-vein embolism proportion (PEP) detected by NewXylem reached a median of 63.04% (IQR: 34.86–74.24%), significantly higher than Cavitools’ 22.01% (IQR: 9.78–33.30%; Wilcoxon signed-rank test, P = 0.001, Cohen’s d = 1.53). In all 11 runs of *T. sebifera* (11/11), NewXylem PEP exceeded Cavitools, with a large effect size (Fig. 3, Table 2).

**Table 2.**
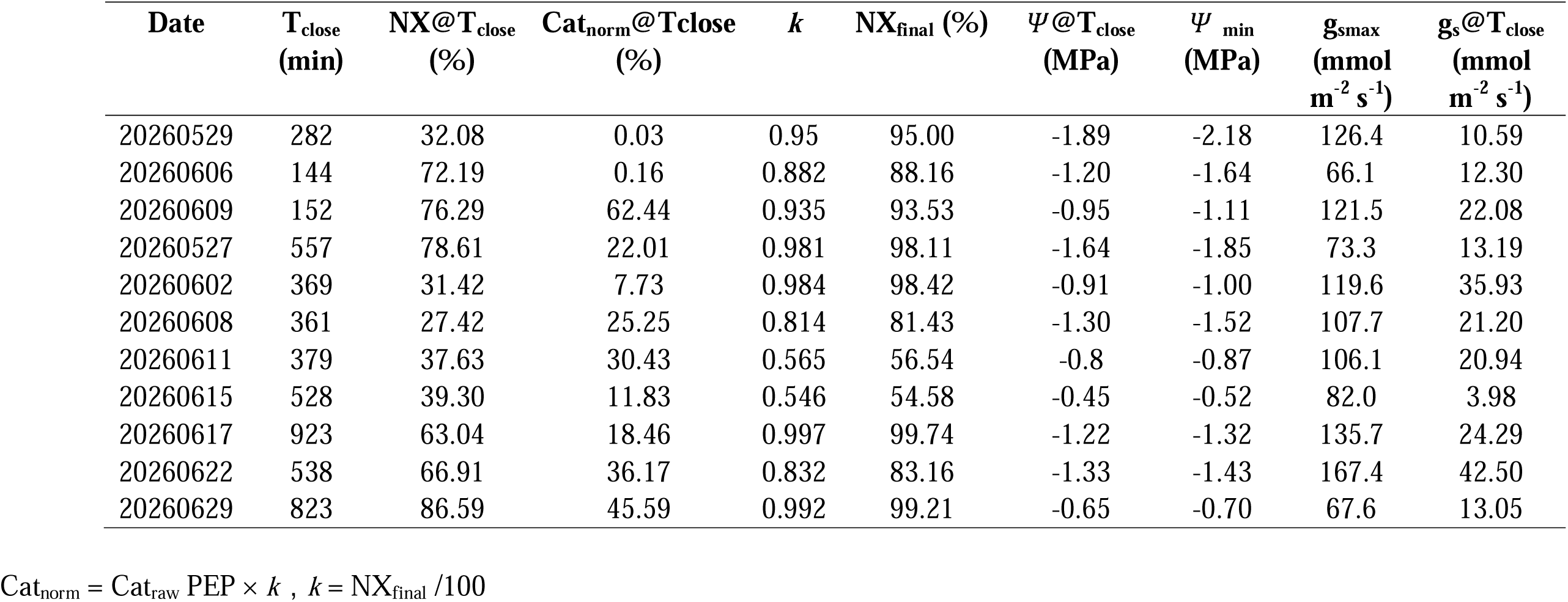
Leaf vein embolism at stomatal closure across 11 observation runs.

| **Date** | **T<sub>close</sub> (min)** | **NX@T<sub>close</sub> (%)** | **Cat<sub>norm</sub>@Tclose (%)** | ***k*** | **NX<sub>final</sub> (%)** | ***Ψ*@T<sub>close</sub> (MPa)** | ***Ψ* <sub>min</sub> (MPa)** | **g<sub>smax</sub> (mmol m<sup>-2</sup> s<sup>-1</sup>)** | **g<sub>s</sub>@T<sub>close</sub> (mmol m<sup>-2</sup> s<sup>-1</sup>)** |
|---|---|---|---|---|---|---|---|---|---|
| 20260529 | 282 | 32.08 | 0.03 | 0.95 | 95.00 | -1.89 | -2.18 | 126.4 | 10.59 |
| 20260606 | 144 | 72.19 | 0.16 | 0.882 | 88.16 | -1.20 | -1.64 | 66.1 | 12.30 |
| 20260609 | 152 | 76.29 | 62.44 | 0.935 | 93.53 | -0.95 | -1.11 | 121.5 | 22.08 |
| 20260527 | 557 | 78.61 | 22.01 | 0.981 | 98.11 | -1.64 | -1.85 | 73.3 | 13.19 |
| 20260602 | 369 | 31.42 | 7.73 | 0.984 | 98.42 | -0.91 | -1.00 | 119.6 | 35.93 |
| 20260608 | 361 | 27.42 | 25.25 | 0.814 | 81.43 | -1.30 | -1.52 | 107.7 | 21.20 |
| 20260611 | 379 | 37.63 | 30.43 | 0.565 | 56.54 | -0.8 | -0.87 | 106.1 | 20.94 |
| 20260615 | 528 | 39.30 | 11.83 | 0.546 | 54.58 | -0.45 | -0.52 | 82.0 | 3.98 |
| 20260617 | 923 | 63.04 | 18.46 | 0.997 | 99.74 | -1.22 | -1.32 | 135.7 | 24.29 |
| 20260622 | 538 | 66.91 | 36.17 | 0.832 | 83.16 | -1.33 | -1.43 | 167.4 | 42.50 |
| 20260629 | 823 | 86.59 | 45.59 | 0.992 | 99.21 | -0.65 | -0.70 | 67.6 | 13.05 |

Cat<sub>norm</sub> = Cat<sub>raw</sub> PEP × *k* , *k* = NX<sub>final</sub> /100

On 20260609, even on the run most favourable to agreement, Cavitools independently confirmed 62.44% embolism at closure versus 76.29% by NewXylem, demonstrating that high pre-closure embolism is not an artefact of NewXylem oversensitivity but a biologically real phenomenon detectable by an independent algorithm on identical optical input. In contrast, on 20260529 and 20260606 Cavitools reported near-zero embolism (0.03% and 0.16%), whereas NewXylem detected 32.08% and 72.19%, illustrating Cavitools’ blind spot in early embolism at its most extreme: at a 10-s sampling interval, the adjacent-frame increment of slowly developing early embolism remains below the fixed grayscale gate, so almost nothing enters the cumulative curve on runs with short T_close_ (Method S1, Section 3).

These results directly challenge the H_2_b hypothesis (stomatal closure prevents leaf vein embolism; Creek *et al*., 2019). If this hypothesis were true, leaf vein PEP at stomatal closure should approach 0%; yet the observed median was 63.04% (NewXylem) or **22.01%** (Cavitools), both contradicting the H_2_b prediction.

### 3.2 Differences in *ψ_PEP,_*_12_ and curve shape between Cavitools and NewXylem

The same set of PLCM time-series images were analysed by Cavitools and NewXylem, and Weibull fitting was performed against water potential to extract vulnerability-curve characteristic parameters. Runs were grouped post hoc by the measured dehydration trajectory itself: short T_close_ (< 5 h; 144–282 min, n = 3: 20260529, 20260606, 20260609) vs. long T_close_ (≥ 5 h; 361–923 min, n = 8) (Table 3).

**Table 3.** Comparison of Weibull-fitting parameters between the two algorithms on the same dataset.

| Date | T<sub>close</sub> group | **NX** *Ψ<sub>PEP,12</sub>* **(MPa)** | **Cat** *Ψ<sub>PEP,12</sub>* **(MPa)** | **Δ***Ψ<sub>PEP,12</sub>* **(NX-Cat)** | **NX Shape(c)** | **Cat Shape(c)** |
|---|---|---|---|---|---|---|
| 20260529 | Short | −1.57 | −2.08 | +0.51 | 7.37 | 87.86 |
| 20260606 | Short | −0.38 | −1.47 | +1.09 | 1.87 | 25.19 |
| 20260609 | Short | −0.58 | −0.68 | +0.10 | 4.54 | 5.58 |
| 20260527 | Long | −1.17 | −1.54 | +0.36 | 8.53 | 29.54 |
| 20260602 | Long | −0.77 | −0.89 | +0.12 | 9.19 | 17.60 |
| 20260608 | Long | −1.09 | −1.14 | +0.05 | 5.84 | 8.13 |
| 20260611 | Long | −0.50 | −0.74 | +0.24 | 2.95 | 11.32 |
| 20260615 | Long | −0.34 | −0.45 | +0.12 | 3.98 | 9.03 |
| 20260617 | Long | -0.78 | -1.21 | +0.42 | 4.61 | 31.27 |
| 20260622 | Long | −0.57 | −1.21 | +0.64 | 2.61 | 14.69 |
| 20260629 | Long | −0.43 | −0.63 | +0.20 | 6.54 | 29.28 |

**Δ***Ψ<sub>PEP,12</sub>* = NX − Cat; positive values indicate Cavitools more negative, i.e. earlier detection by NewXylem.
Runs grouped by T<sub>close</sub> (short < 5 h, long ≥ 5 h).
Cat columns: Weibull fits of the *k*-normalized Cavitools curves (Table 2).

On runs with short T_close_ (n = 3), Cavitools *ψ_PEP,_*_12_ was markedly more negative than NewXylem (median Δ *ψ_PEP,_*_12_ = +0.50 MPa, range +0.09 to +1.08; Cavitools median −1.47 vs. NewXylem −0.58 MPa); on runs with long T_close_ (n = 8) the shift was smaller (median Δ *ψ_PEP,_*_12_ = +0.22 MPa, range +0.05 to +0.64; Cavitools −1.02 vs. NewXylem −0.67 MPa); across all 11 runs, Cavitools *ψ_PEP,_*_12_ was significantly more negative than NewXylem (median Δ *ψ_PEP,_*_12_ = +0.24 MPa, IQR +0.12 to +0.46; Wilcoxon signed-rank test, P < 0.001, 11/11 runs in the same direction).

Across all 11 runs, the shape parameter (c) of Cavitools (median 17.60, IQR 10.25–30.23) was significantly larger than that of NewXylem (median 4.61, IQR 3.49–7.25; Wilcoxon P < 0.001), producing artefactually steep vulnerability curves driven by missing early-embolism data. The largest Cavitools c values occurred on runs with short T_close_ (87.86 on 20260529), reflecting near-total absence of early-embolism detection, although the short–long group difference was not significant (median 25.19 vs 16.14, Mann–Whitney P = 0.92); NewXylem c did not vary between groups (median 4.54 vs. 5.23, P = 0.63). Within groups, Cavitools c significantly exceeded NewXylem on runs with long T_close_ (exact Wilcoxon P = 0.0078) but not on runs with short T_close_ (exact P = 0.25, n = 3).

### 3.3 Algorithmic differences and dehydration-rate effects

Dehydration trajectory, as indexed by stomatal closure time (T_close_), varied more than six-fold across the 11 independent plants (range: 144–923 min; Fig. 3). This variation likely reflects inter-plant hydraulic heterogeneity—differences in root architecture, vein density, stomatal distribution, and initial water status among individual seedlings—rather than a simple irradiance effect. Two of the three shortest-T_close_ runs (20260606, 144 min; 20260529, 282 min) showed the largest NX–Cat discrepancies (72.19% vs. 0.16% and 32.08% vs. 0.03%), suggesting that rapid dehydration trajectories generate numerous early minor-vein embolism events that Cavitools’ increment gate and fixed median kernel systematically exclude slow, small early events; the third short-T_close_ run (20260609, 152 min) instead converged (76.29% vs. 62.44%), indicating that dehydration rate sets the stage but the per-interval darkening increment and event size ultimately determine whether an event enters the cumulative curve. Conversely, runs with longer T_close_ (e.g. 20260629, 823 min; 20260617, 923 min) showed narrowed NX–Cat ratios (1.9–3.4×) rather than orders-of-magnitude gaps, indicating that extended dehydration time allows embolism to progress to major-vein stages with typical morphology. Crucially, this pattern was not predictable from dehydration rate alone: for example, 20260609 (152 min) had a far shorter T_close_ than 20260629 (823 min), demonstrating that inter-plant hydraulic architecture overrides irradiance as the determinant of dehydration rate. This finding directly validates the necessity of same-plant, same-leaf measurement: when embolism and stomatal conductance are measured on different plants, divergent hydraulic trajectories produce artefactual temporal misalignment.

## 4. Discussion

### 4.1 Experimental test of the two competing hypotheses

Using the “three-same” design (same leaf, same site, same microenvironment), this study provides same-site synchronized observations of the temporal relationship between stomatal conductance and optical embolism on a living leaf—to our knowledge, the first such same-site record in *T. sebifera*. It directly tests the two competing hypotheses under these conditions.

Hypothesis 2 (closure precedes embolism) was not supported. Even with the traditional Cavitools algorithm under synchronized conditions, PEP at stomatal closure reached 22.01% (median), challenging the H_2_b prediction that PEP at T_close_ approaches 0%. This demonstrates that spatial/physiological-state decoupling is a major methodological background for the experimental support of H_2_. In other words, the low embolism shown by traditional OV studies under asynchronous measurement conditions stems at least partly from hydraulic-trajectory differences between different leaves/microenvironments, rather than an absolute law of plant physiology.

NewXylem provides a second layer of evidence on this basis: on the shortest-T_close_ run (20260606, 144 min), Cavitools can underestimate early embolism under rapid dehydration through its increment-gated detection (Method S1, Sections 2–3, Tables S2 and S3), reporting only 0.16% PEP, whereas NewXylem detected 72.19%. This difference cannot be attributed to “NewXylem oversensitivity” because: (1) on 20260609, Cavitools also reached 62.44% under synchronized conditions, proving that it is not *inherently* insensitive; (2) both algorithms ran under completely identical input conditions (same vein mask, same time series, same spatial range), so the difference is purely from the algorithmic threshold strategy itself, not from input data differences; (3) the difference is concentrated on runs with short T_close_ and in early embolism stages, suggesting that Cavitools’ blind spot is *conditional*—when the per-interval darkening increment is slow and events are small and dispersed, detection is missed; when embolism is fully developed, detection returns to normal. Therefore, the PLCM hardware alone provides the primary constraint against H_2_b; NewXylem provides a quantitative refinement of the magnitude by which Cavitools underestimates early embolism under rapid dehydration.

### 4.2 Methodological constraints

Four constraints affect the “stomatal closure–embolism timing” judgement.

First, spatial separation. Hochberg *et al*. (2017), Creek *et al*. (2019), and Corso *et al*. (2020) measured stomatal conductance and embolism on different leaves or different branches; hydraulic trajectories ( *ψ*–t) of different branches may differ due to canopy microenvironment variations. Cardoso *et al*. (2019) has confirmed that intra-canopy leaf *ψ_50_* differences can reach 1.45 MPa, and spatial separation is sufficient to misread the state “leaf A is embolized while leaf B is not” as “embolism begins only after stomatal closure”. Hochberg *et al*. (2017) combined MRI stem monitoring with optical leaf monitoring and gas exchange on independent leaves; the stem and leaf measurements were on different organs with fundamentally different hydraulic states. Our PLCM same-leaf, same-site design eliminates this decoupling.

Second, physiological-state decoupling. Creek *et al*. (2019) performed optical scanning under sub-saturating light, whereas gas-exchange leaves were under saturating light (1200–1500 μmol m^-2^ s^-1^), producing different hydraulic trajectories. Allen *et al*. (2025) reduced measurement to the same leaf, but longitudinal gradients between leaf tip and leaf middle persisted. Our PLCM design places the optical window and gas-exchange chamber in complete spatial overlap (∼2.27 cm^2^), with identical microenvironmental conditions ensured by serial connection via the 6800-19 adapter, eliminating the residual decoupling in Allen et al. (2025). This residual decoupling is further compounded by algorithmic blind spots discussed below.

Third, early fine-vein embolism detection artefacts. The comparison between Cavitools and NewXylem in this study was conducted under completely identical input conditions: both used the same vein mask (mesophyll fully removed), same time series (10-s interval), and same spatial range. Therefore, any detection difference can be attributed to the algorithmic threshold strategy itself, not to input data differences (Method S1, Tables S1-S3). Under this strict control, Cavitools’ increment-gated detection (adjacent-frame differencing with a fixed grayscale increment threshold, default 5 gray levels per frame interval; 10-s intervals in this study; fixed median kernel size 9; Giese et al., 2024) systematically excludes early small embolism events: their per-interval darkening increment falls below the fixed gate, and the small, dispersed events that do cross the gate are eroded by the median stage, leaving fine-vein embolism unresolved (Method S1, Sections 2–3). OSOV, by contrast, relies on operator-subjective global thresholds, which similarly classify weak transmittance changes in minor-vein regions as noise or background, making the retention of early fine-vein embolism highly uncertain. This conditional loss is not unique to Cavitools; OSOV-based studies that rely on manual thresholds face a similar risk, with the outcome depending on the operator’s threshold choice (http://www.opensourceov.org) rather than an inherent algorithmic property. Consistent with this, Allen et al. (2025) reported that their optical assessment was limited to major veins, leaving early fine-vein embolism undetected. Cavitools’ hard-coded filtering parameters—the grayscale increments gate and the median kernel—are fixed empirical values; regardless of the species or imaging conditions on which they were optimized, globally fixed gates inherently lack species specificity, dehydration-rate dependency, and physical-scale adaptability—this is precisely the systematic bias source revealed by this study through 11 independent plants and different dehydration rates. These factors hold early PEP readings near 0%, shifts fitted *ψ_PEP_*_,12_ to more negative values, and creates an algorithmic blind spot of “no early embolism”. NewXylem’s interactive percentile threshold strategy and predefined vein masks eliminate this blind spot, detecting 72.19% PEP on the shortest-T_close_ run (20260606) compared with Cavitools’ 0.16%. On 20260609, Cavitools also reached 62.44% when embolism was fully developed, confirming that the blind spot is conditional and stage-dependent.

The same increment-gated architecture makes OV pipelines interval-dependent detectors: re-extracting the same archived 2026 sequences at 20–120 s intervals multiply Cavitools’ per-frame detected area by up to ×295.6 (median ×18.1) and advances the apparent onset of embolism by up to 30-fold (20260606: 605 to 20 min) (Method S1, Section 3.3; Table S4, Fig. S1). We therefore propose a comparability standard for OV studies: vulnerability curves are comparable across algorithms or studies only at identical sampling intervals; curves acquired at different intervals are not directly comparable, regardless of the detection software used.

Fourth, water-potential axis referencing. In most published OV studies, the water-potential axis is anchored to a different organ from the imaged tissue—measured with a pressure chamber on the petiole, branch or stem, or with a stem psychrometer assumed to equilibrate with the imaged leaf; while water flow continues, the two organs occupy different positions on the same hydraulic gradient and their water potentials are not interchangeable (Brodribb *et al*., 2017; Rodriguez-Dominguez *et al*., 2018; Ziegler *et al*., 2024). Our design does not fully escape this limitation: the PSY1 referenced an adjacent leaf in an identical chamber microenvironment—a deliberate compromise that removes microenvironmental decoupling but not organ identity, because attaching a psychrometer to the imaged leaf itself would interfere with imaging and gas exchange. Allen et al. (2025), by contrast, achieved same-leaf water-potential referencing in maize (Tier-1 standard), at the cost of clamping constraints on the imaged segment. Because vulnerability parameters are extracted from the *ψ*–PEP relationship, any divergence between the water-potential trajectory of the reference organ and that of the imaged leaf propagates directly into the fitted parameters.

Continuous water-potential proxies do not remove this caveat. *In situ* optical dendrometry estimates water potential from a geometric proxy calibrated against pressure-chamber or psychrometer measurements on neighboring organs (Bourbia & Brodribb, 2023; Bourbia *et al*., 2023; Bourbia & Brodribb, 2024; Bourbia *et al*., 2025; Harrison Day *et al*., 2026). Because these calibrations are empirical and can vary with organ and physiological state, high-frequency proxy data do not by themselves remove the organ-referencing uncertainty. Consistent with this, the additional same-plant dataset showed distinct stem, leaf and adjacent-leaf water-potential trajectories despite similar means in some runs (Figs S5, S6; Table S7). We also tested vein width within the optical window as a possible continuous *ψ* proxy. The three edge definitions agreed in the slow trend but not at the frame-to-frame level, and the width–*ψ* calibration was not consistent across runs (Figs S7–S9; Table S8); width was therefore not used as the primary axis.

A second, independent limitation concerns the shape of the water-potential trajectory itself. In all 11 runs leaf water potential declined rapidly at the beginning of each run and progressively more slowly thereafter (Figs. 3; Method S1, Fig S4a, b): a steep early descent followed by a long asymptotic tail. This trajectory is consistent with drying under near-constant evaporative demand—documented continuously by the LI-6800 VPD record—together with the nonlinear relationship between water content and water potential (Tyree & Hammel, 1972). VPD-weighted desiccation time has been used in other dry-down studies to account for variation in evaporative demand (Blackman *et al*., 2019). Consequently, the early, embolism-active segment (0 to *ca.* -2 MPa) is traversed in a small fraction of run time and is the most sparsely sampled region of the 10-min psychrometry record, while the nearly static tail occupies most of the record even though embolism continues to accumulate. Same-organ referencing would not remove this distortion, because it arises from the trajectory’s shape, not from organ mismatch.

We therefore draw the temporal conclusion from the time axis (Fig. 3) and treat

*ψ_PEP_*_,12_/*ψ_PEP_*_,50_/*ψ_PEP_*_,88_ as reference-organ-dependent indices rather than absolute hydraulic thresholds (quantified in a companion study and concurrently posted on bioRxiv, Wang et al., 2026).

### 4.3 Algorithmic limitations and their applicability in this study

The companion review (Xie et al., 2026) identifies two algorithmic limitations of traditional OV: increment-gated suppression of early fine-vein embolism, and unidirectional detection that ignores refilling. Our data allow us to assess the applicability of both limitations in the current experimental system.

Early fine-vein embolism exclusion: quantitative signature. Cavitools *ψ_PEP_*_,12_ was more negative than NewXylem across all 11 runs (median Δ *ψ_PEP_*_,12_ = +0.24 MPa, IQR+0.12 to +0.46), with the largest differences on runs with short T_close_. Cavitools shape parameter c (median 17.60, IQR 10.25–30.23) was significantly larger than NewXylem (median 4.61, IQR 3.49–7.25; Wilcoxon P < 0.001), producing steep curves consistent with the predicted compression bias. This matches the review’s (Xie *et al*., 2026) prediction: excluding early small-area embolism shifts the fitted 12% threshold to more negative water potentials and compresses the *ψ*-span. This is quantitatively consistent with Guan et al. (2021), Feng et al. (2023), and Venturas et al. (2019). The difference at *ψ_PEP_*_,88_ was smaller and directionally mixed (median paired difference = −0.09 MPa; exact Wilcoxon P = 0.054; NewXylem was less negative in 4 of 11 runs), consistent with a narrowing of algorithmic divergence as embolism progressed. This pattern is self-consistent with the increment-gate origin: events past the gate are no longer size-limited.

Brightening events in unidirectional dehydration: common but subordinate. Re-brightening events (pixels newly brighter than the hydrated reference frame) were detected in all 11 samples, with a per-frame peak of 1.11% of vein pixels (median; IQR 0.75–1.61%); full reversal above the reference frame was rarer still (median per-frame proportion 0.09%). Their candidate mechanisms are expected to decline as dehydration progresses (Schenk *et al*., 2021): in the early and middle stages, the surrounding tissue remains relatively hydrated and local water-potential gradients may still drive water into embolized conduits (Knipfer *et al*., 2016; Brodersen *et al*., 2018), although the absolute magnitude is limited by the small embolism area; in the late stage, the leaf is severely dehydrated, the surrounding tissue can no longer supply water, and conduit refilling becomes negligible (Trifilò *et al*., 2023). NewXylem logs re-brightening events in a separate diagnostic channel while PEP itself is a cumulative first-event measure that is never decremented (Methods), so it is non-decreasing by construction; Cavitools accumulates darkening events only and is blind to brightening. The attribution of Cavitools’ early deficit to missed detection is secured by a directional bound: because a unidirectional pipeline outputs the cumulative maximum of the net trajectory, ignored brightening can only bias Cavitools toward higher, never lower, PEP; the observed early gap places Cavitools far below NewXylem and therefore cannot be generated by any re-brightening process. The dominant algorithmic limitation in our experiments is thus the systematic exclusion of early fine-vein embolism, although we cannot rule out a contribution from local refilling in the early and middle stages. In experiments with rewatering or fluctuating water potential, refilling would become physiologically significant (Knipfer et al., 2015; Stewart et al., 2025), and NewXylem’s bidirectional detection would provide a critical advantage that Cavitools and OSOV lack.

The quantitative comparison of *ψ_PEP_*_,12_, *ψ_PEP_*_,50_ and shape parameter c provides a direct measure of the algorithmic improvement. Because both algorithms analysed the same field of view and the same physiological trajectory, these differences cannot be attributed to biological variation; they must originate from the detection side. A separate companion study (Wang *et al*., 2026) further validates the algorithm’s physical consistency through water-conservation analysis; here we focus on the time-series and detection-performance evidence.

## 5. Conclusion

This study delimits both what the data establish and what they do not. In *T. sebifera*, leaf-vein embolism preceded stomatal closure (median PEP at T_close_ 63.04% by NewXylem vs 22.01% by Cavitools), and Cavitools underestimated early embolism under rapid dehydration (NewXylem’s *ψ_PEP_*_,12_ was less negative by 0.24 MPa). The experimental support for the closure-prevention hypothesis (H2) therefore stems at least partly from the four methodological constraints identified here. The data do not establish whether embolism is the sole driver of stomatal closure, nor the relative contributions of chemical (ABA) and hydraulic signals. Recent stem-level studies (Manandhar *et al*., 2024; Waite *et al*., 2024; Salomón *et al*., 2025; Stewart *et al*., 2025) reported later stem embolism than leaf stomatal closure, but this reflects inter-organ hydraulic gradients and cannot serve as direct evidence for H2; this study is deliberately limited to leaf-vein embolism.

Together, these results provide an architecture that makes embolism–stomata timing testable without spatial or microenvironmental decoupling, and show that algorithmic blind spots are conditional rather than universal. In *T. sebifera*, this platform shows that leaf-vein embolism can substantially precede stomatal closure, challenging the closure-prevention hypothesis under these conditions and indicating that previous support was partly methodological.

Future experiments include: (1) ABA-synthesis inhibition (fluridone) to test chemical signal pre-activation; (2) concurrent mesophyll conductance (gm) measurement; (3) micro-CT validation of the minor-vein-priority embolism hypothesis (Brodersen, 2013); (4) multi-species comparisons to test whether “embolism precedes closure” is a cross-species universal rule.

## Supporting information

Method S1: Validation of the fixed-initial-frame optical state measurement and sampling-interval dependence of adjacent-frame detection

Method S2: Operating procedure, file structure and outputs of the NewXylem pipeline

Method S3: Normalization principles and inferential constraints for dual-algorithm comparison

## Acknowledgements

This research was funded by the National Natural Science Foundation of China (Nos. 32371662 and 42330503).

## Author contributions

JX conceived the study, designed the hardware and developed NewXylem; ZW analyzed the data and drafted the manuscript; HQ, MC and JN conducted the experiments and collected the data; YL and JX revised the manuscript.

## Data and code availability

The source-verified datasets, analysis code, and documentation supporting the figures, tables, and numerical results reported in the main text and Supplementary Information are archived on Figshare at https://doi.org/10.6084/m9.figshare.35151535. The repository includes the main reproduction package (M2_backup.rar) and the image-sequence demonstration subset for run 20260606 (20260606_subset600s.rar). The reproduction package accompanying this preprint contains the curated 2026 input data for all 11 runs, restricted to the variables used in the analyses, the MATLAB R2016b analysis code, and the processed image-derived caches required to reconstruct Figs S1–S3. These materials reproduce Figs 3 and 4, Figs S1–S4, and the associated numerical tables without requiring de novo pixel-level processing. The NewXylem software releases comprise a compiled MATLAB Runtime executable, GNU Octave-compatible source code, and a Python implementation. All three implementations are available from the NewXylem website (https://newxylem.com/). The original JPG image sequences (estimated at approximately 220 GB) and the derived PNG working sequences used for Figs S1–S3 (approximately 60 GB across the 11 runs) are not included in the reproduction package. De novo pixel-level reanalysis requires these image sequences, which are available from the corresponding author upon reasonable request. A 173-frame software-output demonstration subset (one frame per 600 s, run 20260606) is included in the Figshare repository as 20260606_subset600s.rar. This demonstration subset was not recalibrated and is intended only to illustrate the software output; it is not intended to reproduce the quantitative results reported in this study.

## AI-use disclosure

The conceptual framework, core hypotheses, and experimental platform of this work originated from the authors’ own research program and predate any AI involvement. The NewXylem image-analysis platform continues the authors’ own software lineage, originally developed as GetPLC in 2021; its MATLAB implementation was completed in November 2024, together with the PLCM hardware, and a GNU Octave port followed in February 2025. The key hypotheses of this series — including the *ψ_50_*-convergence / *ψ_12_*-*ψ_88_*-and-slope-divergence pattern across embolism-measurement methods, the spatial and physiological-state decoupling critique of optical-vulnerability studies, and the proposal that embolism estimates should be validated by their coupling with measured water flux and their predictive performance — were first formulated in the authors’ own Chinese-language research documents and manuscript drafts of 2025, which predate any AI involvement. AI assistance entered only at the stage of manuscript development, mathematical formalization, and code implementation. In preparing this manuscript and its Supporting Information, the authors used the AI assistant Kimi (Moonshot AI) for language polishing and for drafting descriptive text and mathematical derivations under the authors’ direction and repeated verification—including drafting of Results and Discussion paragraphs, the abstract, and the normalization-principles section of the Supporting Information. All research ideas, experimental design, the design and fabrication of the portable leaf-chamber microscope (PLCM) hardware, data collection, figures, statistical decisions, and interpretations are the authors’ own work. All AI-assisted text and code were reviewed, substantially edited, and verified by the authors, who take full responsibility for the content, including every cited reference. No AI tool was used to generate the experimental data or images, and no AI tool was listed as an author.

