## Supplementary material for "Embolism before stomatal closure in *Triadica sebifera*: a same-site leaf-chamber microscope": Method S1: Validation of the fixed-initial-frame optical state measurement and sampling-interval dependence of adjacent-frame detection

This document validates the two prerequisites of the NewXylem fixed-initial-frame optical state measurement. Section 2 compares the available optical pipelines at source level. Section 3 analyses the structural sampling-interval dependence of adjacent-frame (event-accumulation) paradigms on the archived 2026 sequences. Section 4 validates the boundary condition experimentally: the clamping effect of the PLCM circular leaf chamber in suppressing leaf displacement during dehydration, the effectiveness of NewXylem’s boundary-band suppression, and a measured bound on displacement-driven false PEP, together with the empirical validation protocol—thereby showing that the fixed-initial-frame algorithm is feasible in the PLCM + NewXylem system. The algorithmic basis is summarized in Section 1.1; the full operating procedure, file structure and output dictionaries are given in Method S2. It accompanies the “Image analysis” subsection of Materials and Methods.

**1. The NewXylem processing pipeline**

**1.1 Algorithmic basis: a filtered state path and a parallel unfiltered pair**

NewXylem processes the PLCM image stack (10 s frame interval, hardware-timed) through five modules — image input, vein extraction, threshold acquisition, illumination/noise correction with water-dynamics computation, and vulnerability-curve generation; the full operating procedure is given in Method S2.

Two analysis paths run on the same corrected images and the same threshold set:

**The main path** (the _v0 sheets of <run>Output.xlsx; <run> denotes the run ID (yyyymmdd); in this example run = 20260606) is a fixed-initial-frame, fixed-denominator optical measure referenced to the initial hydrated frame—carrying the stepwise minimum-embolism-area filter (Method S2, Section 1.5): each frame is differenced against the first (fully hydrated) frame, and a pixel is registered the first time it meets the calibrated darkening criterion; the output is therefore a cumulative first-detection proportion on a fixed vein-mask denominator, non-decreasing by construction. This design presupposes a drift-free field of view across the entire sequence, enforced by the PLCM’s circular leaf chamber, which clamps the leaf margin over its full perimeter; residual displacement and shift response are measured, not assumed, in Section 4.3 (Figs S2–S3);

**The auxiliary path** runs two algorithms in parallel on the same corrected images, both without the area filter—a fixed-initial-frame state measurement and an adjacent-frame event measurement (each frame differenced against its predecessor)—and is used for comparison animations and sensitivity displays only.

All NewXylem quantitative data in the companion manuscripts (PEP time series, PEP at stomatal closure, $\Psi_{PEP,12}$, $\Psi_{PEP,50}$, $\Psi_{PEP,88}$, Weibull shape parameter c, and the coupling coefficient $\bar{C}$ in the companion validation study) derive from the main path; no manuscript datum derives from the auxiliary path.

**1.2 What the two paths can and cannot establish**

PEP is an optical proportion of embolized vein pixels and is not dimensionally equivalent to hydraulic PLC. Both are expressed relative to an initial hydrated reference, but they differ in physical quantity and bookkeeping: PLC describes current hydraulic conductivity loss, whereas the present PEP is a cumulative first-event optical record on a fixed vein-mask denominator. Their fitted vulnerability-curve parameters may be compared descriptively across methods, but such comparison does not establish numerical or biological equivalence.

Mesophyll-layer dynamics mix extra-xylary water loss, cell shrinkage, and chlorophyll degradation, and are used as a reference layer only. Pixel-level brightening is not leaf-level functional recovery. NewXylem is positioned for relative comparison with Cavitools/OSOV and for conservation-compatible state measurement, not as an absolute reference.

**2. Source-level comparison of optical pipelines**

**2.1 The optical-vulnerability lineage is event-based**

OSOV (Brodribb *et al.*, 2016) detects pixel changes between successive images and accumulates them by Z-projection; Cavitools (Giese *et al.*, 2024)differences consecutive frames with a saturating subtraction. Neither measures embolized state directly: both infer cumulative embolism as a running account of detected events. The published optical-vulnerability lineage thus shares one architecture— thresholding of frame-to-frame increments—while differing in what defines the gate (Tables S1–S3).

**2.2 Cavitools: leaf mode vs stem mode**

Inspection of the distributed Cavitools source (process_leaf_cavitation.py, process_stem_cavitation.py) shows that the morphology filter (>300 px·image_ratio minimum area, aspect ratio 4/7) and the cavitation-event classifier execute only in stem mode (LABELING = True). In leaf mode (LABELING = False; “no algorithm to detect leaf cavitations yet”) the operative gates are a fixed grayscale threshold (range 2–6, default 5, applied to the frame difference) and a fixed median kernel (range 3–11, default 9); leaf-mode morphology filtering never runs. Parameter calibration presents a preview grid of the 20 thresholds × kernel combinations and ranks candidates by connected-component count, systematically favoring heavy-smoothing settings that minimize per-frame fragments at the cost of early-event sensitivity (Section 3.2). RelArea (the Cavitools relative-area output) is forced to 100% at the final frame of every sequence.

**2.3 Three detection-gate families in published leaf OV**

The three pipelines are compared at the source level in Table S1. Published leaf optical-vulnerability implementations register early embolism only through three distinct gate types (Table S2)—each a deliberate design choice with its own strengths. The full operational comparison of the three pipelines is given in Table S3 (Owing to its size, Table S3 is provided separately in Table S3.docx). OSOV gates on the operator (manual region cleaning; detection is conditional on operator experience, trading reproducibility for flexibility). The flatbed-scanner implementation of Ocheltree *et al.* (2020) gates on an absolute gray level: the binarization threshold is calibrated on the first frame and held fixed, so a vein pixel registers only after darkening nearly to background level—progressive embolism is delayed, not lost, and illumination drift acts directly on the state reading; the authors note that shrinkage-driven movement “prevented automated analysis”, i.e., operator cleaning was required throughout. Cavitools leaf mode gates on the per-interval increment (Section 3). NewXylem replaces all three gates with data-adaptive change percentiles, and replaces operator cleaning with physical clamping plus model-based boundary suppression plus the analytical bound of Section 4.

**Table S1 Source-level comparison of the three optical image-analysis pipelines.**

| **Dimension** | **Cavitools (Giese et al., 2024)** | **OSOV (Brodribb et al., 2016)** | **NewXylem (this study)** |
| --- | --- | --- | --- |
| Native vein segmentation | None; morphology filter only in stem mode (>300 px·ratio, aspect >4/7) | None; manual cleaning by operator | Pre-defined binary mask; fixed across sequence |
| Reference frame | Adjacent (consecutive saturating subtraction) | Adjacent (successive-image subtraction + Z-projection) | Fixed initial frame (main path) + adjacent (the adjacent component of the dual-baseline auxiliary path) |
| Threshold strategy | Leaf: grayscale 2–6 (default 5) × median 3–11 (default 9); stem adds morphology; preview ranked by connected-component count | Global threshold + operator judgement | Data-adaptive 1st/99th percentiles + interactive fine-tuning; bidirectional |
| Minor-vein embolism | Detectable only if per-interval increment exceeds fixed gates | Conditional on operator | Step-decreasing area threshold actively admits |
| Illumination correction | None | None | Adaptive step correction |
| Vein movement compensation | Whole-frame motion correction (enhanced correlation coefficient, ECC) | None (manual) | extendVM logistic-derivative band (Section 1.5; custom NewXylem function) + full-perimeter clamp |
| Endpoint normalization | RelArea forced to 100% (need *k*-correction) | Final frame anchored as 0% function | Absolute pixel proportion; no forced normalization |
| Directionality | Unidirectional (darkening only) | Unidirectional (darkening only) | Bidirectional (embolism + refilling) |
| Interval sensitivity | Structural (Section 3) | Structural | State value insensitive (time-axis aliasing only) |
| Output | RelArea (%); stem-mode event timing | Cumulative embolism %; $\Psi_{PEP,12}$, $\Psi_{PEP,50}$, $\Psi_{PEP,88}$ | 14 per-frame metrics; $\Psi_{PEP,12}$, $\Psi_{PEP,50}$, $\Psi_{PEP,88}$; Weibull a, c |

Leaf-mode facts from process_leaf_cavitation.py; stem-mode facts from process_stem_cavitation.py.

OSOV facts from Brodribb et al. (2016) and the OSOV toolbox documentation.

The two leaf-mode gates act as reciprocal multipliers on the surviving pixel fraction; connected-component-ranked calibration pushes selection toward the heavy-smoothing corner (Section 3.2).

**Table S2. Detection-gate taxonomy of published leaf OV implementations.**

| **Implementation** | **Detection gate** | **Displacement handling** | **Structural blind spot** | **Representative outcome** |
| --- | --- | --- | --- | --- |
| OSOV (Brodribb et al., 2016) | Operator (manual cleaning) | Manual | Conditional misses, operator-dependent | Vulnerability curves from event counts |
| Scanner absolute-threshold (Ocheltree et al., 2020) | Absolute gray level (fixed binarization threshold) | Manual (automation “prevented” by shrinkage) | Level gate: registration delayed until near-complete darkening | ~88% *K*_leaf_ loss before any detected embolism; closure–embolism gap |
| Cavitools leaf mode (Giese et al., 2024) | Per-interval increment (fixed grayscale × median gates) | Whole-frame ECC | Increment gate: early progressive events lost permanently; interval-dependent | Near-zero early PEP on short-interval sequences (main text) |
| NewXylem main path (this study) | Change percentile (1st/99th of frame difference) | Full-perimeter clamp + extendVM band (Section 1.5) + analytical bound (Section 4) | None structural; residual displacement bounded < **2**% false PEP | Substantial embolism before stomatal closure (main text) |

**2.4 Why the event-accumulation architecture cannot carry conservation validation**

Three structural properties follow. First, event loss is permanent: an increment below threshold in one interval is never recovered; the cumulative account undercounts and no rescaling restore it. Second, absolute scale is destroyed: endpoint forcing to 100% defines PEP relative to the terminal state, inflating any water-loss coupling coefficient by 1/*k* (quantified in Supplementary Document 1 and the companion validation study). Third, both architectures produce cumulative records that are non-decreasing by construction, so monotonicity alone cannot discriminate between them. The advantage of the fixed-initial-frame path is therefore not evidential monotonicity, but its fixed denominator and absolute-scale cumulative record, which permit quantitative testing of coupling with cumulative water loss ($\mathrm{PEP}=\bar{C}\cdot\Delta W_{\Omega}+b$; where $\Delta W_{\Omega}$ is cumulative water loss within the imaged window; the coupling coefficient $\bar{C}$ measures response efficiency to water loss; *b*, intercept). Positive coupling, rather than monotonicity, is the discriminating test.

**3. Sampling-interval mismatch in adjacent-frame paradigms**

**3.1 The 12× mechanism**

For progressive embolism (air expanding through a conduit, embolus spreading along a vein), the optically visible increment per frame interval is proportional to the interval τ. Because adjacent-frame pipelines threshold the increment rather than the state, detected area scales with τ: at 10 s intervals the per-frame increment is twelve times smaller than at 120 s, and early progressive embolism—whose increments are smallest—falls below threshold precisely where detection matters most. Instantaneous whole-conduit events are exempt (they exceed threshold regardless of τ) but dominate only the late segment. The net signature is interval-dependent early-segment depression: delayed rise, more negative apparent $\Psi_{PEP,12}$, inflated shape parameter c. By contrast, the fixed-reference state signal equals the cumulative change since *t*_0_, so its per-pixel magnitude grows with elapsed time: early embolism is differenced against a distant reference and remains detectable; coarser sampling only re-samples the same state trajectory (time-axis aliasing), it does not bias the state values. Formally, the adjacent-frame signal, L(t − τ) − L(t), carries τ explicitly—for a constant darkening rate r it equals r·τ — whereas the fixed-reference signal, L(*t*₀) − L(t), contains no τ; Section 3.3 tests this prediction on the archived 2026 sequences.

**3.2 The calibration-objective dilemma**

Cavitools’ two leaf-mode gates are reciprocal multipliers on the surviving pixel fraction: lowering the grayscale threshold admits more real signal but fragments events into more connected components; enlarging the median kernel re-merges fragments but erodes small events. Because preview calibration ranks the 20 combinations by connected-component count, selection is pushed toward the heavy-smoothing corner (a large kernel compensated by a lower threshold). This is a property of the calibration objective, not of user skill; no grid point escapes the trade-off.

**3.3 Empirical test: interval subsampling of real sequences**

Eleven archived sequences of the 2026 batch—the full dataset analyzed in the main text, spanning 2,812–11,633 frames (7.8–32.3 h) per run. The eleven sequences were re-extracted at effective intervals of 20, 60 and 120 s (frame steps 2, 6 and 12 on the native 10 s acquisition; the 10 s arm is the original sequence) and each arm was processed through a faithful replica of Cavitools leaf mode ($saturating subtraction \to grayscale gate T = 5 \to median filter 9 \to element-wise minimum \to Otsu binarization; RelArea output$). Stabilization was disabled because the whole-network rigid displacement of this batch is ≤ 0.06 px (Section 4.3), so frame-by-frame correction would be ≈ 0.

The prediction of Section 3.1 is confirmed across the batch (Table S4, Fig. S1). Mean per-frame detected area increased monotonically with the interval in all eleven runs—×5.6 to ×295.6 (median ×18.1) from 10 s to 120 s; e.g. run 20260629: 110.4 to 1,614.5 px per frame. The same interval dependence appears in the time domain as an unstable apparent onset. Here *t*(PEP,x) denotes the time at which the cumulative RelArea curve of a given arm—normalized to 100% at its final frame—crosses x%; it is a method-internal onset index, not a biological time (Table S4 note). For panel (b) of Fig. S1 the onset shift $\Delta t(PEP,12; arm) = t(PEP,12; arm) - t(PEP,12; 10s arm)$is plotted against the interval, so that all arms share the origin of the native 10-s sequence; this is a change of reference zero only and does not alter the sign or magnitude of the interval effect. $\Delta t(PEP,12)$ advanced by −585 min in run 20260606 (604.8 to 20 min), by −412 min in run 20260629 (431.5 to 20 min), −83 min in run 20260611 (91.2 to 8 min) and −11 min in run 20260609 (15 to 4 min), but was delayed instead by +166 min in run 20260602 (462.3 to 628 min) and by +95 min in run 20260529 (664.8 to 760 min).

The direction and magnitude of the onset shift vary between runs—including between leaves of the same species in this batch—and are associated with each run’s individual dehydration trajectory and embolism-event morphology (main text Discussion); a mechanistic account of this leaf-level interaction is beyond the scope of this validation and deserves dedicated study. Run 20260608 stayed near zero at every interval (0.2 to 3.6 px per frame)—the only run in which near-zero detection is itself interval-insensitive. By contrast, the two runs whose Cavitools PEP at stomatal closure is near zero in the main text (20260529, 20260606; Section 3.4) are among the most interval-sensitive here: their detected area inflated ×295.6 and ×20.7 from 10 s to 120 s. What is not leaf-specific is the qualitative signature itself: in all eleven runs, one and the same dehydration sequence, processed by one and the same pipeline, yields systematically different early-segment behavior depending only on the sampling interval. Applying the same subsampling to the NewXylem paths is technically trivial but adds no information: the main path measures state against the fixed initial reference, so re-sampling the same archived sequence at a coarser interval reads the same state trajectory more sparsely without changing any frame's reading — the interval dependence quantified above is a property of the adjacent-frame measurement, not of calibration skill (Section 3.1), and the adjacent-frame algorithm of the auxiliary path shares the architecture whose interval dependence is quantified above.

**Table S4. Interval subsampling of the eleven archived 2026 runs through the Cavitools leaf-mode pipeline (T5N9).**

| Run | Interval (s) | n frames | Detected area per frame, mean (px) | Cumulative detected area (px) | *t*(PEP,12) (min) | *t*(PEP,50) (min) |
| --- | --- | --- | --- | --- | --- | --- |
| 20260527 (27.0 h) | 10 | 9,728 | 36 | 351,551 | 380.7 | 682.5 |
|  | 20 | 4,864 | 81 | 394,853 | 381 | 733.3 |
|  | 60 | 1,622 | 266 | 430,844 | 381 | 813 |
|  | 120 | 811 | 561 | 454,715 | 382 | 852 |
| 20260529 (14.9 h) | 10 | 5,355 | 40 | 214,829 | 664.8 | 685.3 |
|  | 20 | 2,678 | 92 | 245,279 | 665 | 691.3 |
|  | 60 | 893 | 2,868 | 2,558,241 | 763 | 798 |
|  | 120 | 447 | 11,824 | 5,273,415 | 760 | 794 |
| 20260602 (18.8 h) | 10 | 6,774 | 71 | 480,833 | 462.3 | 739.3 |
|  | 20 | 3,387 | 154 | 519,833 | 465.3 | 748.7 |
|  | 60 | 1,129 | 641 | 722,729 | 502 | 795 |
|  | 120 | 565 | 3,256 | 1,836,672 | 628 | 894 |
| 20260606 (28.7 h) | 10 | 10,339 | 42 | 432,973 | 604.8 | 1011.2 |
|  | 20 | 5,170 | 107 | 553,935 | 605 | 1091.7 |
|  | 60 | 1,724 | 381 | 656,811 | 453 | 942 |
|  | 120 | 862 | 866 | 745,292 | 20 | 660 |
| 20260608 (22.0 h) | 10 | 7,935 | 0 | 1,617 | 44.7 | 310.2 |
|  | 20 | 3,968 | 0 | 1,844 | 29.3 | 205.3 |
|  | 60 | 1,323 | 1 | 1,094 | 30 | 236 |
|  | 120 | 662 | 4 | 2,389 | 30 | 30 |
| 20260609 (7.8 h) | 10 | 2,812 | 24 | 67,993 | 15 | 61.5 |
|  | 20 | 1,406 | 40 | 56,555 | 42 | 61.7 |
|  | 60 | 469 | 117 | 54,893 | 15 | 79 |
|  | 120 | 235 | 574 | 134,423 | 4 | 58 |
| 20260611 (15.8 h) | 10 | 5,678 | 67 | 379,795 | 91.2 | 334.2 |
|  | 20 | 2,839 | 137 | 389,058 | 91.3 | 334.3 |
|  | 60 | 947 | 550 | 520,040 | 7 | 261 |
|  | 120 | 474 | 1,452 | 686,613 | 8 | 102 |
| 20260615 (30.2 h) | 10 | 10,871 | 50 | 538,749 | 334.2 | 1298.5 |
|  | 20 | 5,436 | 94 | 510,598 | 318 | 1231.3 |
|  | 60 | 1,812 | 277 | 500,899 | 318 | 1225 |
|  | 120 | 906 | 569 | 515,332 | 318 | 1182 |
| 20260617 (32.3 h) | 10 | 11,633 | 104 | 1,204,303 | 824.2 | 1574 |
|  | 20 | 5,817 | 170 | 989,136 | 798.3 | 1574 |
|  | 60 | 1,939 | 350 | 678,252 | 712 | 1541 |
|  | 120 | 970 | 583 | 565,143 | 680 | 1178 |
| 20260622 (17.3 h) | 10 | 6,227 | 87 | 541,620 | 234.2 | 591 |
|  | 20 | 3,114 | 175 | 545,402 | 233.3 | 591 |
|  | 60 | 1,038 | 530 | 549,476 | 184 | 591 |
|  | 120 | 519 | 1,083 | 560,867 | 142 | 570 |
| 20260629 (29.8 h) | 10 | 10,718 | 110 | 1,183,641 | 431.5 | 951.5 |
|  | 20 | 5,359 | 230 | 1,234,976 | 421.7 | 966.3 |
|  | 60 | 1,787 | 746 | 1,331,929 | 328 | 897 |
|  | 120 | 894 | 1,614 | 1,441,735 | 20 | 854 |

Note: *t*(PEP,x) is the time at which the cumulative curve, normalized to 100% at the final frame of each arm (Cavitools RelArea convention), crosses x%. Normalization is per arm, so *t*(PEP,x) is a method-internal onset index, not a biological time; the unnormalised area columns carry the absolute comparison.

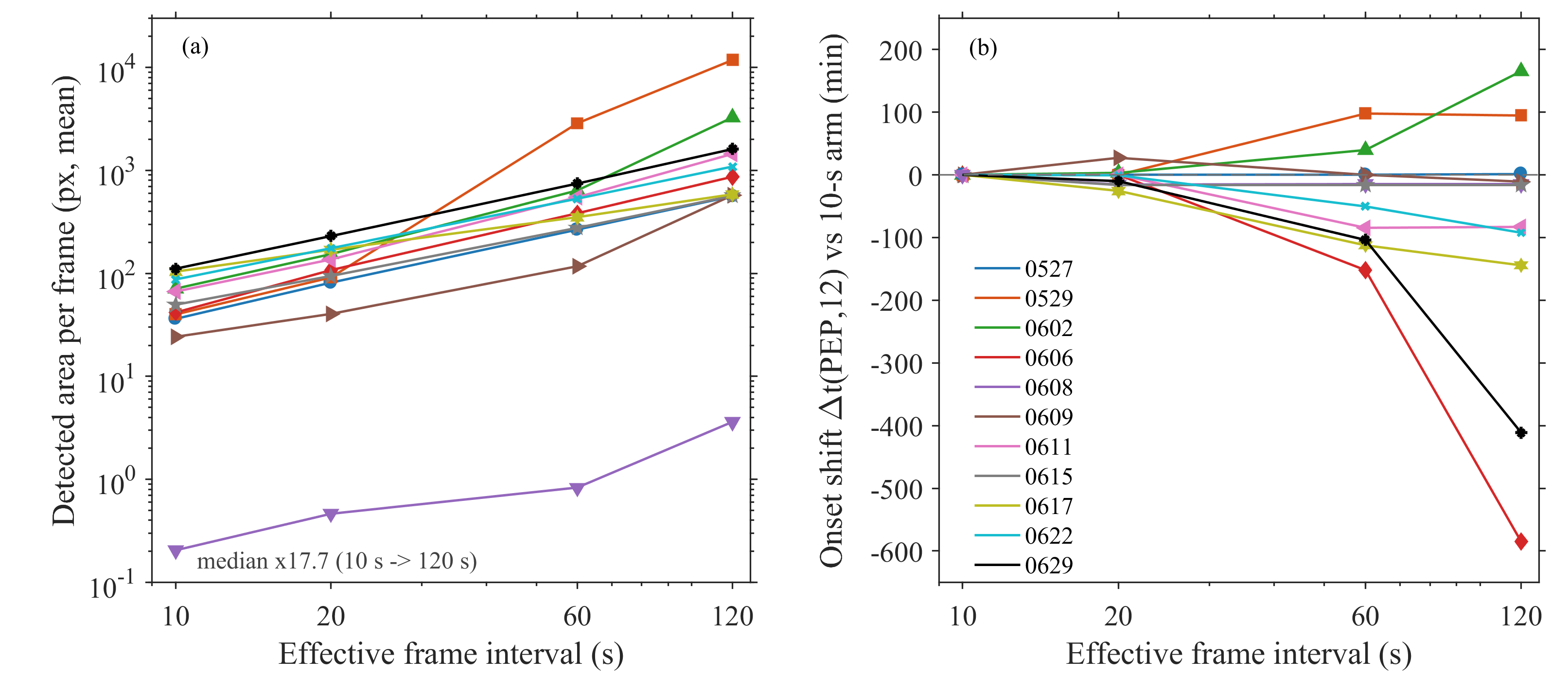

**Fig. S1 Interval dependence of Cavitools leaf-mode detection on the 2026 sequences.** (a) Mean detected area per frame vs effective frame interval (log-scaled y-axis): monotone increase in all eleven runs, ×5.6–×295.6 (median ×18.1) from 10 s to 120 s. (b) Onset shift $\Delta t(PEP,12)$relative to the native 10-s arm vs interval: all arms share the origin of the original sequence; onset timing shifts by up to −585 min (run 20260606) or, in runs with strong terminal darkening, is delayed instead (run 20260602, +166 min)—interval-dependent in both directions.

**3.4 Implication for the published OV record**

Published optical studies have typically acquired at ≥ 2 min intervals—the regime in which adjacent-frame detection is least impaired. The interval subsampling of Section 3.3 now quantifies this interaction on the 2026 sequences: one and the same run, re-extracted at 20–120 s intervals, yields up to ×295.6 more detected area per frame (median ×18.1) and an apparent onset of embolism shifted by up to −585 min or +166 min, depending on the run (Table S4, Fig. S1). The near-zero normalized PEP reported by Cavitools on the two short-T_close_ runs (20260529 and 20260606) of this study (0.03% and 0.16% vs 32.08% and 72.19% by NewXylem) is therefore the signature of the increment gate meeting a weak, slow signal—a paradigm-level limitation that no sampling interval can repair. A corollary is that adjacent-frame OV curves acquired at different sampling intervals are not directly comparable—a caution for quantitative cross-study comparison of the published OV record.

**3.5 The invariance duality: state measurement versus flow measurement**

The interval dependence of Section 3 and the displacement requirement of Section 4 are two faces of one measurement-theoretic distinction. Adjacent-frame pipelines measure flow: per-interval increments above a detection gate. Fixed-initial-frame pipelines measure state: the cumulative deviation of each frame from the initial, fully hydrated reference. Because gating and accumulation do not commute—the sum of gated increments is not the gate of the summed state—no post-hoc processing can convert one family’s output into the others, and each family trades a complementary invariance (Table S5):

**Table S5. The invariance duality: adjacent-frame (flow) versus fixed-initial-frame (state) measurement.**

| Property | Adjacent-frame differencing (flow) | Fixed-initial-frame differencing (state) |
| --- | --- | --- |
| Invariant to | Spatial drift (static anatomy cancels between consecutive frames) | Temporal sampling (state at retained frames is intrinsic, so subsampling does not move the curve) |
| Sensitive to | Sampling interval (per-interval increment scales with the interval) | Spatial drift (boundary misalignment accumulates as false embolism signal) |
| Output quantity | Normalized accumulation; terminal frame anchored at 100% by construction | Cumulative first-detected embolized fraction on a static vein-mask denominator |
| Commensurability with PLC | Indirect: a flow proxy whose end-point normalization discards absolute magnitude | Shared initial-reference percentage scale only: PLC describes current hydraulic conductivity loss, whereas the present PEP is a cumulative first-event optical proportion on a fixed vein-mask denominator. The two are neither numerically interchangeable nor biologically equivalent. |
| Information content | Memoryless increments; early truncation below the gate is irreversible | Complete state series; per-interval increments recoverable afterward by differencing |
| Brightening (refilling) | Structurally invisible (only darkening is accumulated) | Directly measurable against the initial reference |

Two consequences follow. First, the fixed-initial-frame design provides a cumulative optical record on a fixed vein-mask denominator, avoiding endpoint normalization and enabling quantitative analysis of its coupling with cumulative water loss. This does not make PEP numerically or biologically equivalent to hydraulic PLC, and monotonicity alone is not discriminatory because both cumulative architectures are non-decreasing by construction. Second, this advantage is conditional: fixed-reference measurement presupposes a stationary field of view at the sub-pixel scale throughout the run. The analyses in Sections 3.3 and 4.3 evaluate these complementary requirements of temporal-sampling invariance and spatial stability.

**4. Boundary-displacement control and a measured bound on false PEP**

**4.1 Design-level suppression**

The circular PLCM chamber clamps the leaf margin over its full perimeter. Clamping against dehydration-induced movement is standard practice in optical vulnerability imaging—the commercial CaviCAMS system uses a rectangular chamber with soft rubber pads “to eliminate or substantially reduce movement” (cavicams.com), and Brodribb *et al.* (2021) deliberately left leaves unclamped only because their aim was to calibrate leaf width as a hydration proxy. What has been missing in every published system, clamped or not, is a quantitative verification that the boundary condition actually holds. The circular geometry adds one structural advantage over a rectangular chamber: the clamped boundary is rotationally symmetric, leaving no free-edge midpoint where bulging could survive. Two further considerations shrink the expected residual. First, shrinkage is overwhelmingly a mesophyll phenomenon—leaf thinning and airspace collapse, reversible within minutes (Scoffoni *et al.*, 2014; Brodribb *et al.*, 2021)—whereas the analyzed structure is the lignified vein network, the stiffest component of the lamina. Second, free-leaf width shrinkage is ≈ 2.6% MPa^-1^ (Brodribb et al. 2021, their supplementary Fig. S4a), so the forces the clamp must oppose are modest.

It is important to distinguish rigid-body boundary displacement from tissue-level deformation. The clamp primarily suppresses the former; it does not eliminate the latter. The vein wall/network can still shrink and swell as water potential declines, and vein-width and embolism signals are local optical changes at the vein scale. The clamp therefore does not preclude relative vein-width tracking, although it may reduce the amplitude of free-leaf width shrinkage relative to an unclamped leaf (Brodribb et al., 2021); absolute amplitudes of width change in clamped leaves are therefore not directly comparable with those in unclamped leaves. Section 4.3 bounds the residual displacement (≤0.19 px; false PEP ≤1.83%), and Section 4.4 shows that this residual is itself a dehydration signal.

**4.2 Model-based suppression**

extendVM (custom NewXylem boundary-band function; Method S2, Section 1.5) places an adaptive band around the vein-mask boundary and zeroes all brightening-direction signal inside it. The purpose is to block false refilling reports: boundary pixels are class-ambiguous (vein or mesophyll), and as dehydration proceeds their grey level can drift in either direction—a brightening drift inside the mask would be logged as refilling even though no conduit has refilled. The band width adapts per frame, widening when the leaf is shrinking fastest, as estimated from the leaf-width trajectory (default range 5–20 px, GUI-adjustable).

extendVM is complementary to, and independent of, the perimeter clamp (Section 4.1) and the displacement bound (Section 4.3). The clamp suppresses actual motion of the leaf; extendVM handles grey-level drift at the boundary, which occurs even in the absence of motion and which the vein-interior displacement landmarks (≥ 4 px from the boundary) do not sample. Because the two controls cover different failure modes, both are retained as deliberate defense in depth; all data in this study were analyzed with extendVM enabled.

**4.3 Measured residual displacement and measured shift-response**

Residual displacement is measured, not assumed at the point level. On the eleven 2026 runs (20260527, 20260529, 20260602, 20260606, 20260608, 20260609, 20260611, 20260615, 20260617, 20260622, 20260629), 793–1,367 vein-interior landmarks (≥ 4 px from the mask boundary, grid-subsampled) were tracked by 64 × 64 patch-wise phase correlation against each run’s initial frame (60 frames per run; Fig. S2). Per-landmark time-mean displacement magnitude: median 0.007–0.035 px; p95 (the 95th percentile across landmarks—the displacement magnitude below which 95% of all tracked landmarks fall) ≤ 0.19 px, run mean 0.111 px; single-frame max 0.63 px. We report p95 as the operative upper bound, following the standard practice of robust statistics and engineering metrology, where tolerance analysis, epidemiological reference intervals and image-registration accuracy assessment conventionally quote the 95th (or 95th/99th) percentile; medical image registration, for instance, is almost universally evaluated by the 95% Hausdorff distance. The statistic is chosen deliberately against the two alternatives: the single-frame maximum is excluded because isolated sub-pixel excursions are estimation noise of phase correlation in weakly textured or repetitive-texture regions, not sustained motion (control (i) below); the median is excluded because our purpose is a conservative bound on the boundary displacement that could generate false PEP, and the median would average away exactly the boundary-adjacent tail that matters for that risk. Two controls rule out hidden local hotspots. (i) Persistence: no landmark sustains a time-mean above 0.30 px—the isolated single-frame excursions are estimation noise, not motion. (ii) Coherence: phase correlation over the central 1024 × 1024 measurement box (pixel coordinates [981, 535, 2005, 1559]) yields whole-network rigid translation ≤ 0.06 px at every sampled time point—no coherent drift. We therefore bound the class-relevant relative displacement at any vein boundary by the point-level p95, i.e. the displacement magnitude$\delta\lesssim0.19$px locally (whole-network rigid translation ≤ 0.06 px, above). The geometry of Section 4.1 means the class-swap-relevant component is smaller still; we conservatively count the full magnitude.

The shift response is measured per run, not assumed. For each of the eleven runs, the initial frame was translated by 0.5–20 px (bilinear interpolation, four cardinal directions) against the run’s own fixed rect-Otsu vein mask and scored through the identical threshold stage of the main path at three thresholds (−76, −15, −13), bracketing the archived 1st-percentile replica and the typical GUI range; the worst direction at each step defines each response curve of Fig. S3 (a–k). Because the vein–mesophyll transmission contrast is steep, displaced boundary pixels cross even the strictest threshold: at 0.5 px imposed shift, false PEP reaches 10.30% at most (run 20260608, threshold −13; Table S6), while the strict replica threshold (−76) stays far lower (Table S6). Scoring each run’s measured curve at its own measured p95 displacement (origin-linear bound through the measured response) gives a displacement-driven false-PEP bound ≤ 1.83% (worst: run 20260622; Table S6). Mask geometry does not drive the result: mask areas span 628,017–1,397,570 px across runs (Table S6).

**Combining the two measurements:**

false PEP < 1.9% (worst case: origin-linear bound at the measured p95 of run 20260622, 1.83%).

This upper bound is more than an order of magnitude below the NewXylem–Cavitools divergences reported in the main text (32–72% vs 0.03–0.16% on the short-Tclose runs; 63.04% vs 22.01% median PEP at stomatal closure), so the main-text conclusions are insensitive to displacement contamination. The same clamping configuration was verified in an independent 2025 batch (unpublished data), and the displacement check on the 2026 archive—now reported above—confirms that the boundary condition holds for every analyzed run reported in the main text.

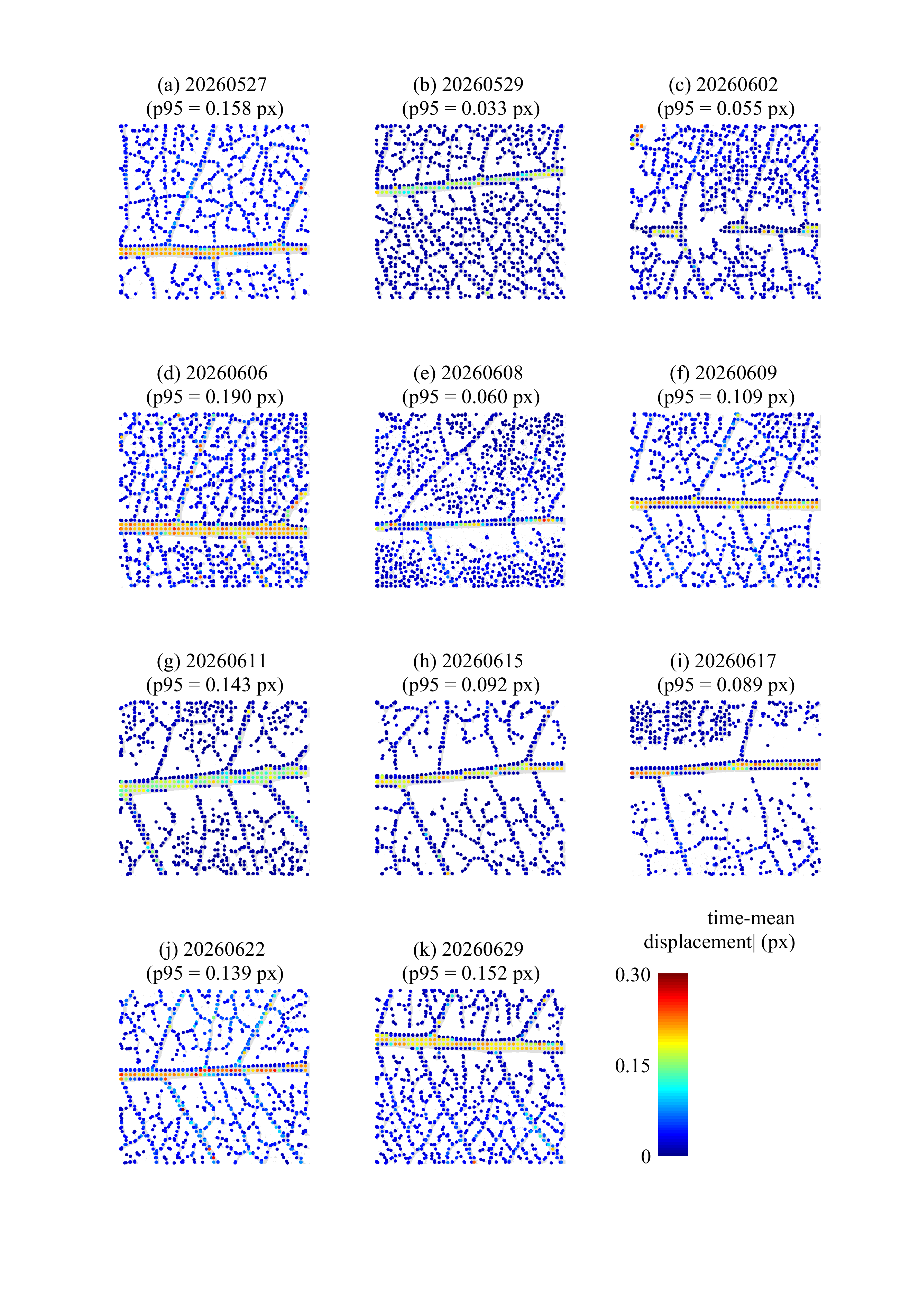

**Fig. S2 Vein-network flow across the eleven 2026 runs.** Vein-interior landmarks (dots; ≥ 4 px inside the rect-Otsu vein-mask boundary, 48-px grid; 793–1,367 per run), tracked by 64 × 64 Hann-windowed phase correlation vs the initial frame; 60 frames spanning each sequence; peak-QC > 0.05. Colour: per-landmark time-mean |displacement| in px (vertical scale bar, last cell; panel titles give per-run p95). p95 (landmarks) / rigid (central 1024 × 1024 box), px: 20260527 0.158/0.034, 20260529 0.033/0.005, 20260602 0.055/0.006, 20260606 0.190/0.013, 20260608 0.060/0.020, 20260609 0.109/0.019, 20260611 0.143/0.001, 20260615 0.092/0.002, 20260617 0.089/0.005, 20260622 0.139/0.055, 20260629 0.152/0.020; mean 0.111/0.016 px. Per-run medians 0.007–0.035 px; single-frame max 0.63 px; no spatially coherent drift. Vein-network motion under the PLCM full-perimeter clamping is bounded far below the pixel scale, validating the fixed-initial-frame state measurement of the main path. The summary strip beneath the panels is provided for data cross-checking during revision and is removed in production.

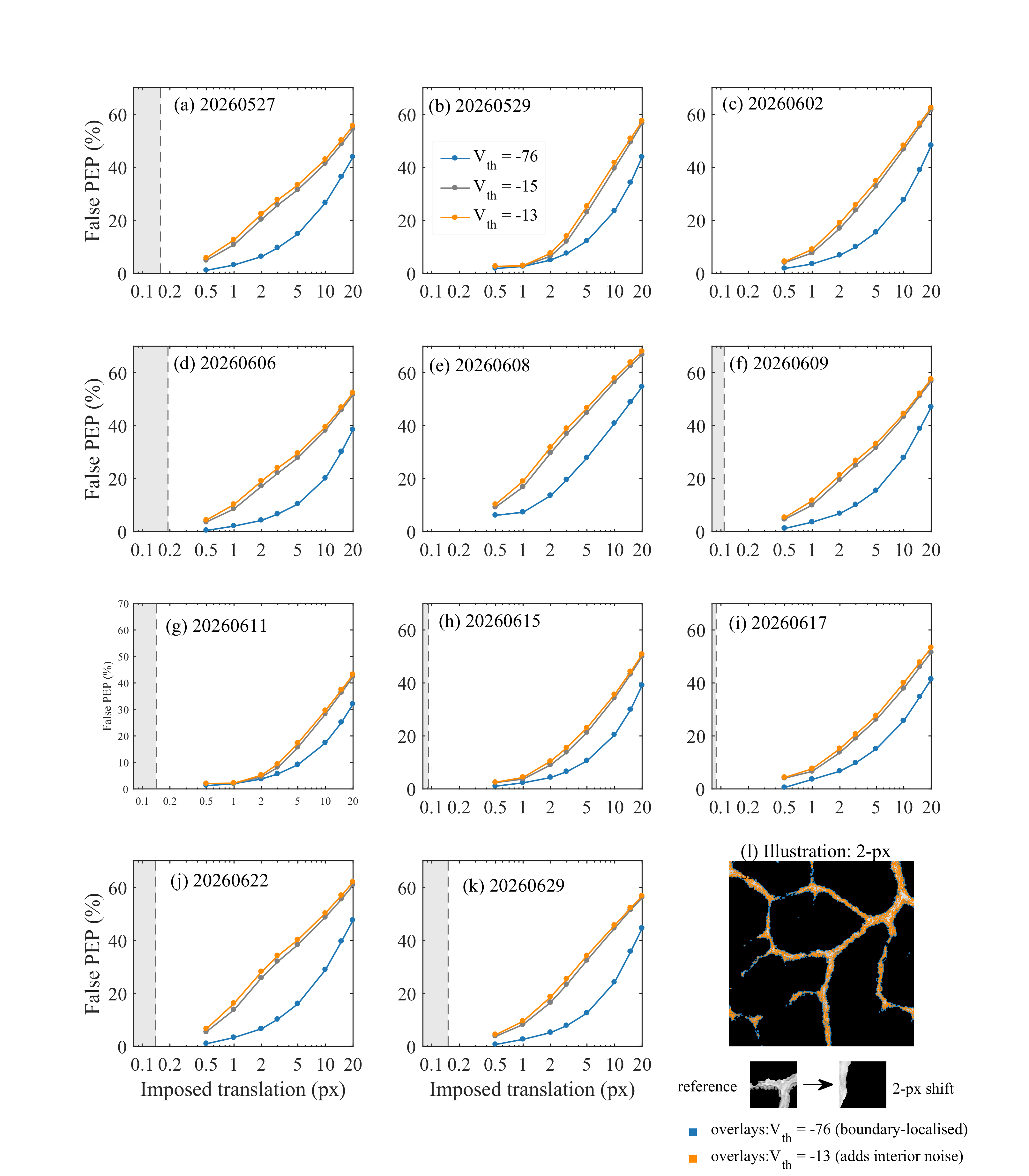

**Fig. S3 False-PEP response to imposed translation, measured per run.** (a–k) Response curves for the eleven 2026 runs: each run’s initial frame translated by 0.5–20 px (worst of the four cardinal directions, bilinear interpolation) against the run’s own fixed rect-Otsu vein mask, scored through the identical main-path threshold stage at three thresholds (−76, blue; −15, grey; −13, orange); x-axis logarithmic. The grey vertical band in each panel marks that run’s measured residual displacement (point-level p95, Fig. S2; ≤ 0.19 px). (l) Schematic of the mechanism, drawn from run 20260608: the absolute frame difference between the initial frame and its 2-px translation forms the background, with false pixels at the strict replica threshold −76 overlaid in blue (boundary-localised) and the additional false pixels at the loosest GUI threshold −13 in orange (invading the vein interior); the white arrow marks the imposed shift (length ×10 for visibility). The two thumbnails below panel (l) are the reference and the 2-px-shifted source crops (100 × 100 px, shown at 1:1 magnification) of the same region.

**Table S6 Shift-response summary for the eleven 2026 runs.** Each run’s initial frame was translated by 0.5–20 px in four cardinal directions against the run’s own rect-Otsu vein mask of the initial frame and scored through the identical main-path threshold stage at three thresholds (−76, −15, −13); the worst direction at each step defines the response. Columns: vein-mask area; measured point-level p95 displacement (Fig. S2); false PEP at the smallest imposed shift (0.5 px) at the loosest threshold (−13, worst direction); and the origin-linear bound at the run’s own measured p95, false PEP ≲ (response at 0.5 px) × (p95 / 0.5 px), worst direction and worst threshold.

| Run | Vein-mask area (px) | p95 displacement (px) | False PEP at 0.5 px, worst direction (%) | False-PEP bound at own p95 (%) |
| --- | --- | --- | --- | --- |
| 20260527 | 837,686 | 0.158 | 5.71 | 1.80 |
| 20260529 | 1,047,761 | 0.033 | 2.60 | 0.17 |
| 20260602 | 998,218 | 0.055 | 4.43 | 0.49 |
| 20260606 | 1,397,570 | 0.190 | 4.31 | 1.63 |
| 20260608 | 832,415 | 0.060 | 10.30 | 1.23 |
| 20260609 | 864,362 | 0.109 | 5.32 | 1.16 |
| 20260611 | 958,322 | 0.143 | 2.02 | 0.57 |
| 20260615 | 728,455 | 0.092 | 2.50 | 0.46 |
| 20260617 | 628,017 | 0.089 | 4.34 | 0.77 |
| 20260622 | 801,588 | 0.139 | 6.56 | 1.83 |
| 20260629 | 1,048,663 | 0.152 | 4.42 | 1.34 |

The bound column of Table S6 is the operative displacement-attributable false-PEP bound: it never exceeds 1.83% (run 20260622).

**4.4 The deepest layer: displacement is also a dehydration signal**

Residual displacement is not external noise: it is caused by the same water loss that causes embolism, and tissue gray level itself declines with water potential (Brodribb et al. 2021, their supplementary Fig. S4b; Scoffoni et al., 2014). A conservation screen therefore cannot exclude displacement contamination a priori. What the screen establishes is that the optically detected embolized fraction tracks cumulative water loss on an absolute scale; the displacement-attributable fraction of that tracking is bounded above by Section 4.3 — a bounded, measurable imperfection — whereas the event-accumulation alternative’s losses are structural, invisible in its output, and unbounded. We regard this asymmetry as the honest framing of the paradigm trade-off.

**4.5 Empirical validation methods**

All three measurements of Section 4.3 were executed on archived data; the protocols are recorded here for reproducibility. (A) Point-level landmark flow: for each of the eleven 2026 runs, 793–1,367 vein-interior landmarks (≥ 4 px inside the mask boundary) were tracked by 64 × 64 Hann-windowed patch-wise phase correlation (cross-power spectrum, 3 × 3 weighted-centroid sub-pixel peak) against 60 frames evenly spanning the sequence; per-landmark time-mean magnitudes were summarized (Fig. S2). (B) Whole-network motion: phase correlation on the central 1024 × 1024 measurement box [981 535 2005 1559] (rigid translation). (C) Shift-response simulation: for each run, the initial frame was translated by 0.5–20 px (bilinear interpolation) in four cardinal directions against the run’s own rect-Otsu mask of the initial frame and scored at three thresholds (−76, −15, −13); the worst direction at each step defines each response curve of Fig. S3. None required new experiments.

**Parameter rationale (Section 4.3 protocols).** Each setting above is a deliberate choice, not a default: (i) 48-px grid, ≥ 4 px inside the mask boundary—spacing comparable to the 64-px patch keeps landmark neighborhoods quasi-independent while yielding 793–1367 points per run (ample for stable percentiles), and the 4-px interior margin excludes the boundary band where segmentation error and vein–mesophyll class ambiguity live, i.e. exactly the pixels whose displacement the false-PEP bound must not conflate with mask error; (ii) 64 × 64 Hann window—large enough to contain several vein–mesophyll texture periods (vein spacing is tens of pixels), small enough for the local-rigidity assumption to hold, with the Hann taper suppressing spectral-leakage artefacts in the cross-power spectrum (standard practice in phase-correlation registration); (iii) peak-QC > 0.05 and 3 × 3 weighted-centroid sub-pixel peak—the quality gate rejects ambiguous correlation peaks arising from the repetitive texture of parallel minor veins (a repetitive pattern yields multiple comparable peaks, and a weak primary peak is precisely the failure mode that fabricates large displacements), and weighted-centroid localization is the standard unbiased sub-pixel estimator once the peak is validated; (iv) 60 frames evenly spanning the sequence—the full trajectory (up to 32.3 h) is covered including the late segment where shrinkage and embolism are maximal, at a computational cost that permits dense tracking (every landmark × 60 frames), with even spacing preventing any dehydration phase from being over- or under-represented in the time-mean; (v) central-box phase correlation—the box is the central 1024 × 1024 measurement field of the published pipeline, so the whole-network check is strictly internal to the analyzed region; the estimator recovers the coherent rigid component of motion, which point-wise landmark tracking is blind to as translation; it is a zero-parameter estimator, so the whole-network check carries no calibration freedom; (vi) translation range 0.5–20 px with the worst cardinal direction reported — 0.5 px is the smallest shift at which interpolation-induced false signal appears (sub-pixel response is the relevant regime, since measured displacement is ≤ 0.19 px), 20 px exceeds any plausible residual by two orders of magnitude and maps the full response curve for the bound; reporting the worst direction makes the bound direction-independent.

**4.5.1 Reference-leaf water-potential measurement and temporal alignment**

Leaf water potential ($\Psi_{leaf}$) was measured using a stem psychrometer (PSY1, ICT International) on a reference leaf adjacent to the imaged leaf and logged at 10-min intervals. For temporal alignment with the PEP series, psychrometer records were quality-controlled and anomalous readings were excluded. The pre-dawn fully hydrated state at imaging start was used as the sequence anchor ($\Psi_{leaf}$ ≈ 0 MPa), rather than being inferred from the initial PEP state. The retained 10-min records were interpolated to the image-frame times, and the interpolated $\Psi_{leaf}$ record was constrained near the initial anchor to avoid positive values. Interpolation was used only for temporal alignment and does not imply finer effective temporal resolution of the water-potential measurements. The original, non-interpolated psychrometer measurements and the cumulative-decline curves derived from the interpolated records are shown in Fig. S4a and Fig. S4b, respectively. Chamber microclimate stability, quantified as the VPD coefficient of variation and leaf-temperature range over the validation window (defined as the interval from run start to T_close_), is shown in Fig. S4c.

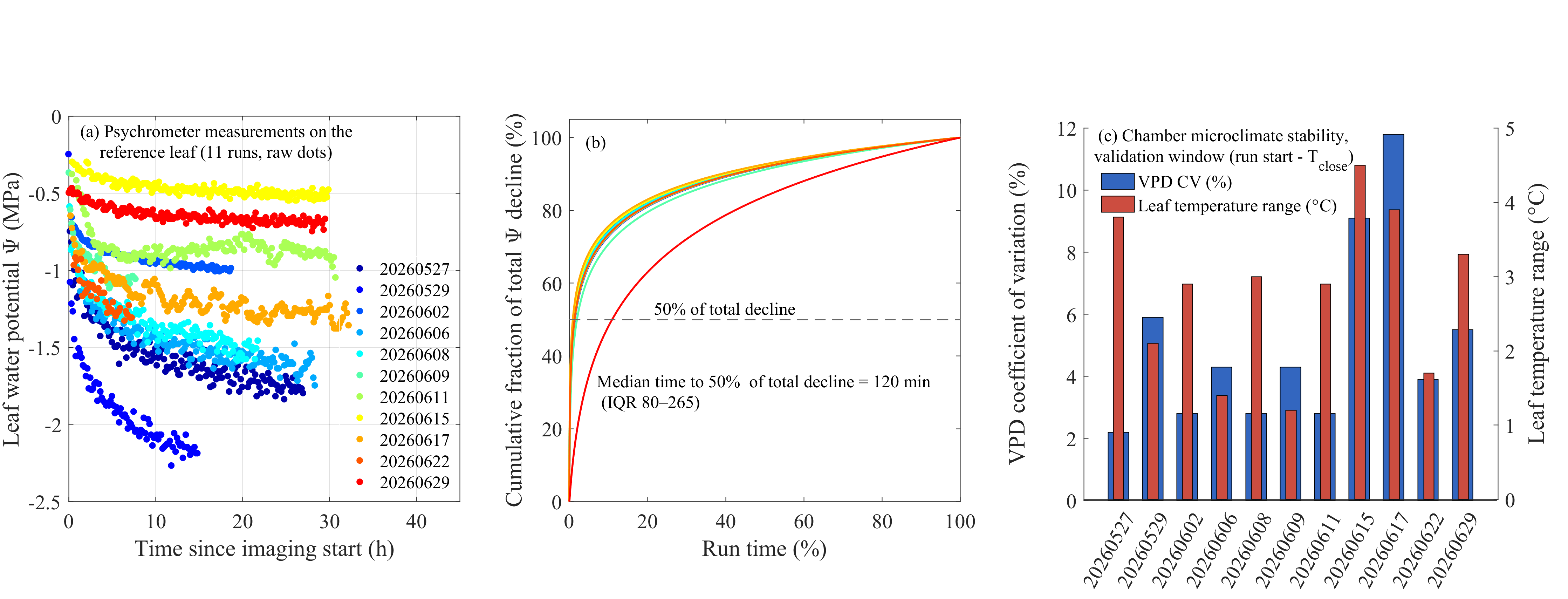

**Fig. S4 Reference-leaf water-potential trajectories and chamber microclimate stability for the 2026 batch (n = 11 runs).** (a) Original, non-interpolated psychrometer measurements of reference-leaf water potential ($\Psi_{leaf}$) during each dehydration run, shown as discrete points. Water potential generally declined rapidly during the initial phase and more slowly thereafter, whereas embolism continued to accumulate throughout the runs. (b) Cumulative fraction of total $\Psi_{leaf}$ decline versus normalized run time, calculated from the quality-controlled records after interpolation to the image-frame times. The dashed line marks 50% of total decline; the median time to reach this threshold was 120 min (IQR 80–265 min). Thus, the rapid early-decline phase occupies a relatively small fraction of total run time and is sampled less densely per unit change in $\Psi_{leaf}$ by 10-min psychrometry. Continuous proxy measurements, such as optical dendrometry, may complement this sampling limitation, but their temporal density does not constitute increased temporal resolution of $\Psi_{leaf}$ itself. (c) Chamber microclimate stability over the validation window (run start to T_close_): VPD coefficient of variation (blue bars, left axis) and leaf-temperature range (red bars, right axis) for each run.

**4.5.2 Organ-referenced water-potential comparison**

PLCM and no-PLCM leaf water potentials were compared across all 11 experimental runs. In an additional same-plant dataset, stem and leaf water potentials were measured with the same PSY1 protocol, with adjacent-leaf measurements where available. All series were linearly interpolated onto a 10-min grid without extrapolation. Paired differences were summarized by median and bootstrap 95% confidence intervals, and tested with Wilcoxon signed-rank tests. No leaf-width data were used in these comparisons. The additional same-plant dataset was collected on 2026-11-29, 2026-12-02 and 2026-12-08.

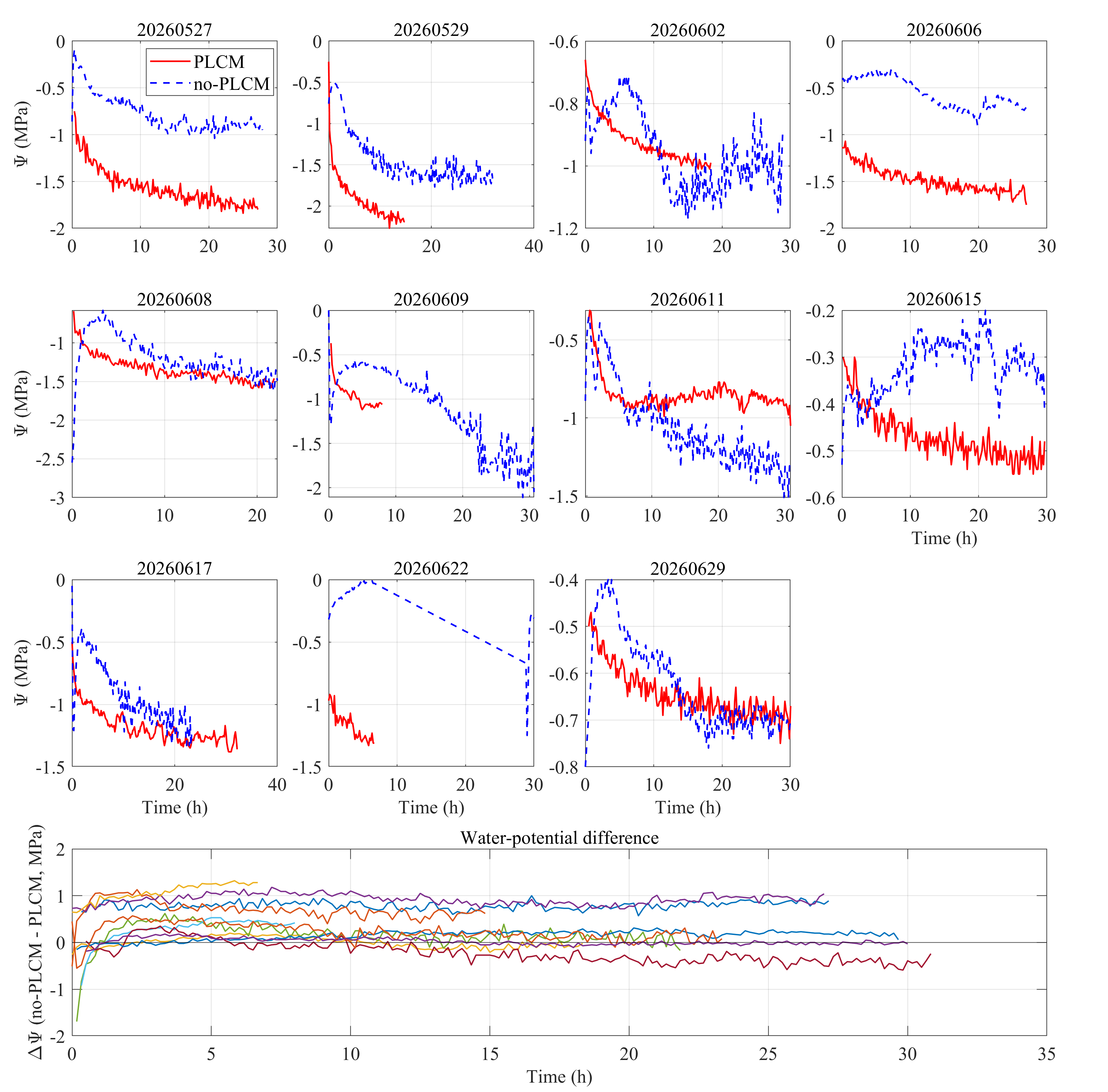

**Fig. S5 PLCM vs no-PLCM leaf water-potential trajectories for the 11 experimental runs.** PLCM, PSY1 psychrometer mounted in the modified PLCM chamber (same LED illumination and annular sealing pad; the CMOS camera position was replaced by the psychrometer). no-PLCM, PSY1 measurement of a leaf outside the PLCM chamber/clamp in the same growth chamber. Both are reference-leaf measurements on the same plant, not measurements of the imaged leaf itself. Trajectories differ even where mean values are close.

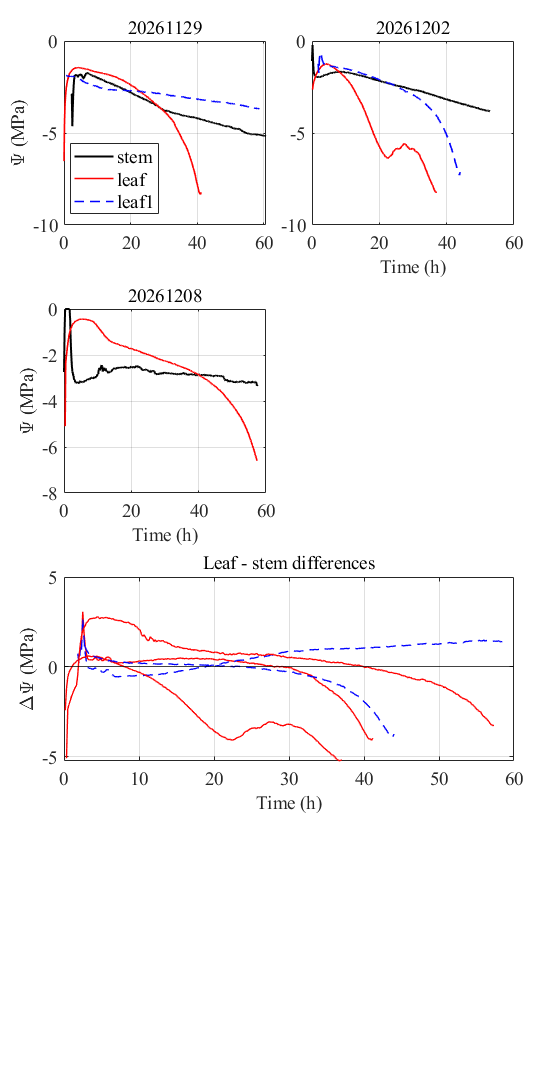

**Fig. S6 Stem, leaf and adjacent-leaf water-potential trajectories from the same plant.** stem, stem water potential; leaf, leaf water potential; leaf1, water potential of a second, adjacent leaf. All three were measured with the PSY1 psychrometer using its standard leaf chamber; the PLCM chamber was not used. Different organs show distinct trajectories; some runs have similar means but not identical curves. Adjacent-leaf data were not available for 20261208.

**Table S7 Summary statistics for the comparisons shown in Figs S5 and S6.**

| Comparison | Run | n | Median $\Delta\Psi$ (CIs) | P |
| --- | --- | --- | --- | --- |
| PLCM vs no-PLCM | 20260527 | 162 | 0.79 (0.77, 0.82) | < 0.001 |
| PLCM vs no-PLCM | 20260529 | 90 | 0.68 (0.67, 0.71) | < 0.001 |
| PLCM vs no-PLCM | 20260602 | 111 | -0.01 (-0.04, 0.02) | 0.71 |
| PLCM vs no-PLCM | 20260606 | 163 | 0.92 (0.89, 0.94) | < 0.001 |
| PLCM vs no-PLCM | 20260608 | 131 | 0.17 (0.13, 0.20) | < 0.001 |
| PLCM vs no-PLCM | 20260609 | 47 | 0.36 (0.30, 0.39) | < 0.001 |
| PLCM vs no-PLCM | 20260611 | 183 | -0.27 (-0.3, -0.21) | < 0.001 |
| PLCM vs no-PLCM | 20260615 | 178 | 0.18 (0.17, 0.20) | < 0.001 |
| PLCM vs no-PLCM | 20260617 | 141 | 0.22 (0.18, 0.22) | < 0.001 |
| PLCM vs no-PLCM | 20260622 | 41 | 1.09 (1.00, 1.21) | < 0.001 |
| PLCM vs no-PLCM | 20260629 | 178 | 0.01 (0, 0.03) | < 0.001 |
| leaf - stem | 20261129 | 234 | 0.26 (0.21, 0.31) | 0.046 |
| leaf1 - stem | 20261129 | 339 | 0.88 (0.68, 0.95) | < 0.001 |
| leaf - stem | 20261202 | 222 | -3.05 (-3.21, -2.13) | < 0.001 |
| leaf1 - stem | 20261202 | 254 | 0.02 (-0.08, 0.05) | < 0.001 |
| leaf - stem | 20261208 | 343 | 0.5 (0.39, 0.65) | < 0.001 |

PLCM vs no-PLCM compares leaf water potential under the two experimental conditions; leaf − stem and leaf1 − stem compare organs from the same plant. All water-potential measurements used the PSY1 psychrometer with its standard leaf chamber. n is the number of paired 10-min observations after linear interpolation, limited by the overlap of the two series in each comparison. CIs are bootstrap 95% confidence intervals; P values are from two-sided Wilcoxon signed-rank tests.

**4.6 Vein width as a potential water-potential proxy: an exploratory test**

Vein width was defined as the distance between the two optical edges along the local vein normal, not as a conduit diameter. Three edge definitions were compared. Otsu thresholding selects a histogram-based threshold within each ROI and measures the bright-band width after binarization; it provides continuity with the legacy pipeline but is sensitive to illumination and ROI placement. Half-maximum edge detection defines the left and right edges at 50% of the local background-to-plateau contrast and interpolates the crossings to subpixel resolution. The two-edge error-function (Erf) model fits the blurred vein edges as two error-function transitions, returning subpixel edge positions, edge blur, contrast and background; it is the primary estimator. Each algorithm was normalized to its own hydrated baseline, and the per-frame median across the three normalized outputs was used as the fusion width. QC included ROI placement, valid-profile counts, Erf root-mean-square error (RMSE), edge blur, ROI normalized cross-correlation (NCC) and rigid displacement. Because all three edge definitions share the same ROIs and profiles, their agreement is a robustness check of edge definition, not independent validation.

Across the 11 PLCM runs, the linear width–$\Psi$ relationship ranged from absent to strong (R^2^ = 0.015–0.657), with slopes from −17.6 to +79.6 % MPa^-1^. Some runs had a high R^2^ but a negative slope (20260608 and 20260622), so a high R^2^ alone does not establish a usable proxy. The three edge definitions tracked the same slow dehydration trend (raw Pearson r = 0.950–0.982), but their first-difference correlations were close to zero (−0.001–0.038) and zero-lag detrended correlations were moderate (0.566–0.811). The high raw r therefore reflects the shared monotonic trend, not frame-to-frame agreement. The best width–$\Psi$ lag was often 9–12 h or at the ±720-min search boundary, so the relationship was not an instantaneous calibration. A run-specific fit would use the same data both to calibrate and to apply the proxy, which is a post hoc calibration rather than an independent measurement; selecting the well-fitting runs would be circular. Because vein width in the embolizing window can also change through embolism and turgor, it is not an independent $\Psi$ proxy. We therefore retained the image time axis and mass conservation as the primary anchors and report vein width only as an exploratory negative control (Figs S7–S9; Table S8).

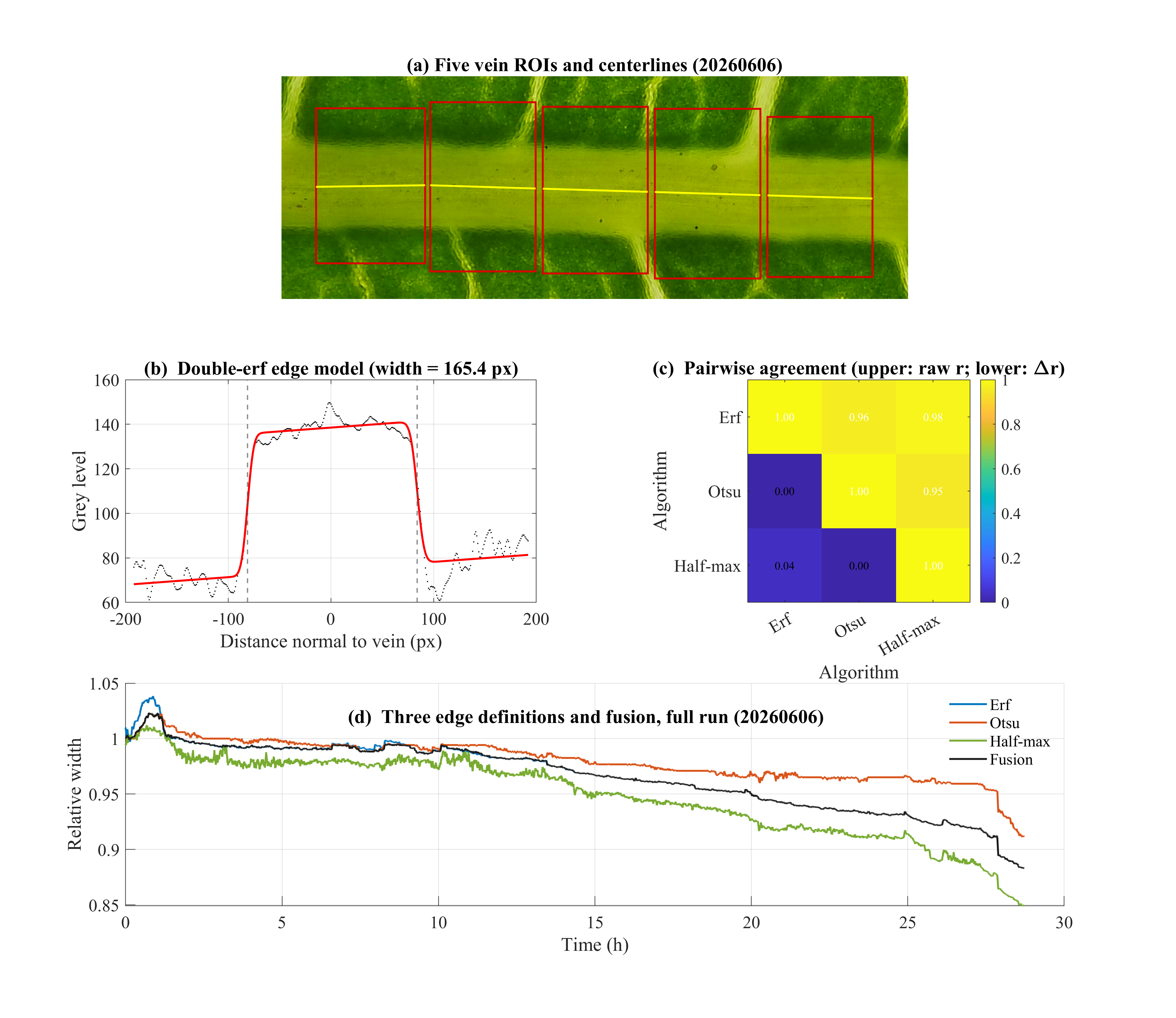
 **Fig. S7 Vein-width tracking: ROI placement, double-Erf edge model and**

**algorithm agreement.** (a) Five vein ROIs (red rectangles) and measurement centerlines (yellow lines) on a representative frame (20260606, frame 1). Segments were placed between vein junctions; junction markers are shown in Fig. S8. (b) Normal grey-level profile through segment 3 (grey dots) and the fitted two-edge Erf model (red line; width = 165.4 px; edge blur σ_1_ = 4.8 px, σ_2_= 5.3 px; RMSE = 5.4 grey levels). Dashed lines mark the fitted 50% edges. (c) Pairwise agreement among the three edge definitions. Upper triangle: Pearson r of raw relative widths; lower triangle: Pearson r of first differences. Raw r = 0.950–0.982; first-difference r = −0.001–0.038; zero-lag detrended r = 0.566–0.811. The high raw r is dominated by the shared slow dehydration trend, whereas the near-zero first-difference r shows that the algorithms do not agree at the frame-to-frame level. (d) Relative width from Erf, Otsu, half-max and fusion over the full 20260606 run (28.7 h, 10,339 frames). All four track the same slow decline, but diverge in magnitude at late dehydration; Otsu shows threshold-related steps. Fusion is the per-frame median of the three baseline-normalized algorithms; it is therefore a consensus rule, not a fourth algorithm. The three edge definitions are Otsu thresholding, half-maximum edge detection, and a two-edge error-function (Erf) model; fusion is the per-frame median of the three baseline-normalized outputs. The three edge definitions share the same ROIs and profiles and are therefore not independent; panel c is a robustness check of edge definition, not independent validation. Width is a relative optical band width, not a conduit diameter.

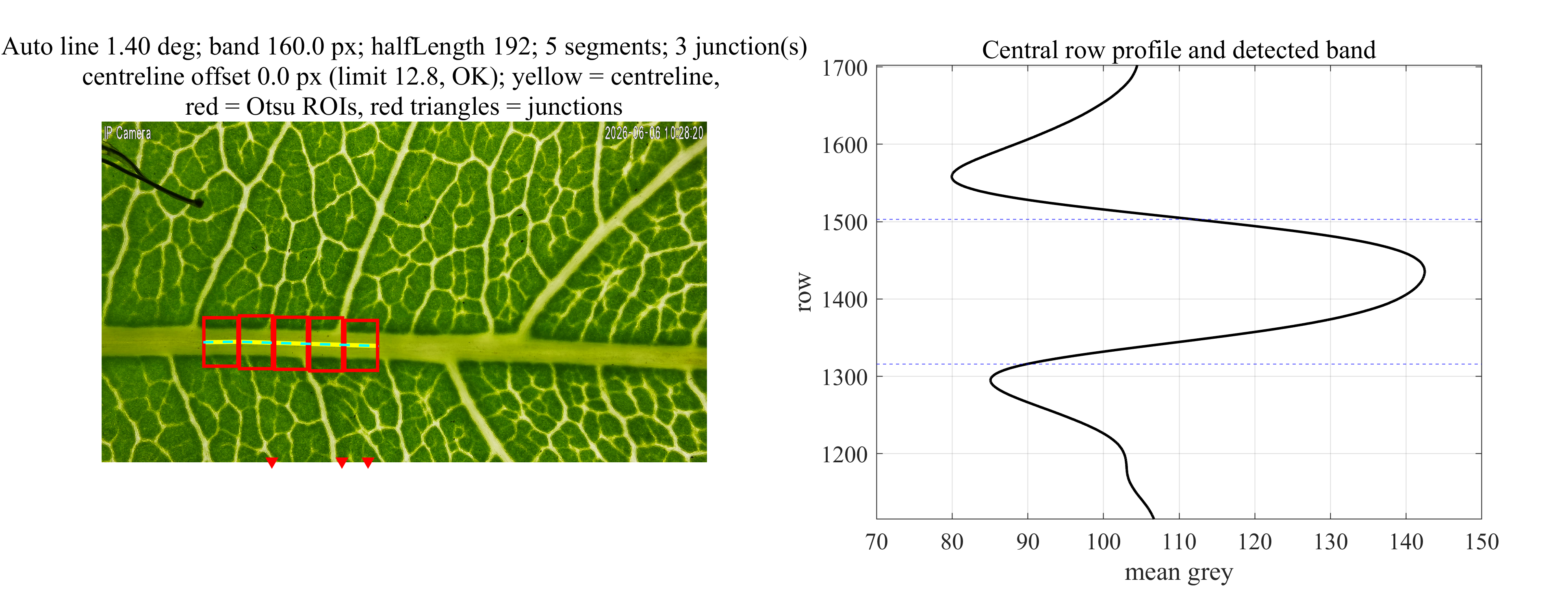

**Fig. S8 Vein ROI and segment placement.** Five ROIs (red rectangles) and measurement centerlines (yellow lines) were placed along the main vein; red triangles mark vein junctions. The right panel shows the row-average grey profile across the ROI. Five segments were placed between junctions to avoid branch points. This panel documents anatomical placement; the normal profile and two-edge Erf fit are shown in Fig. S7b.

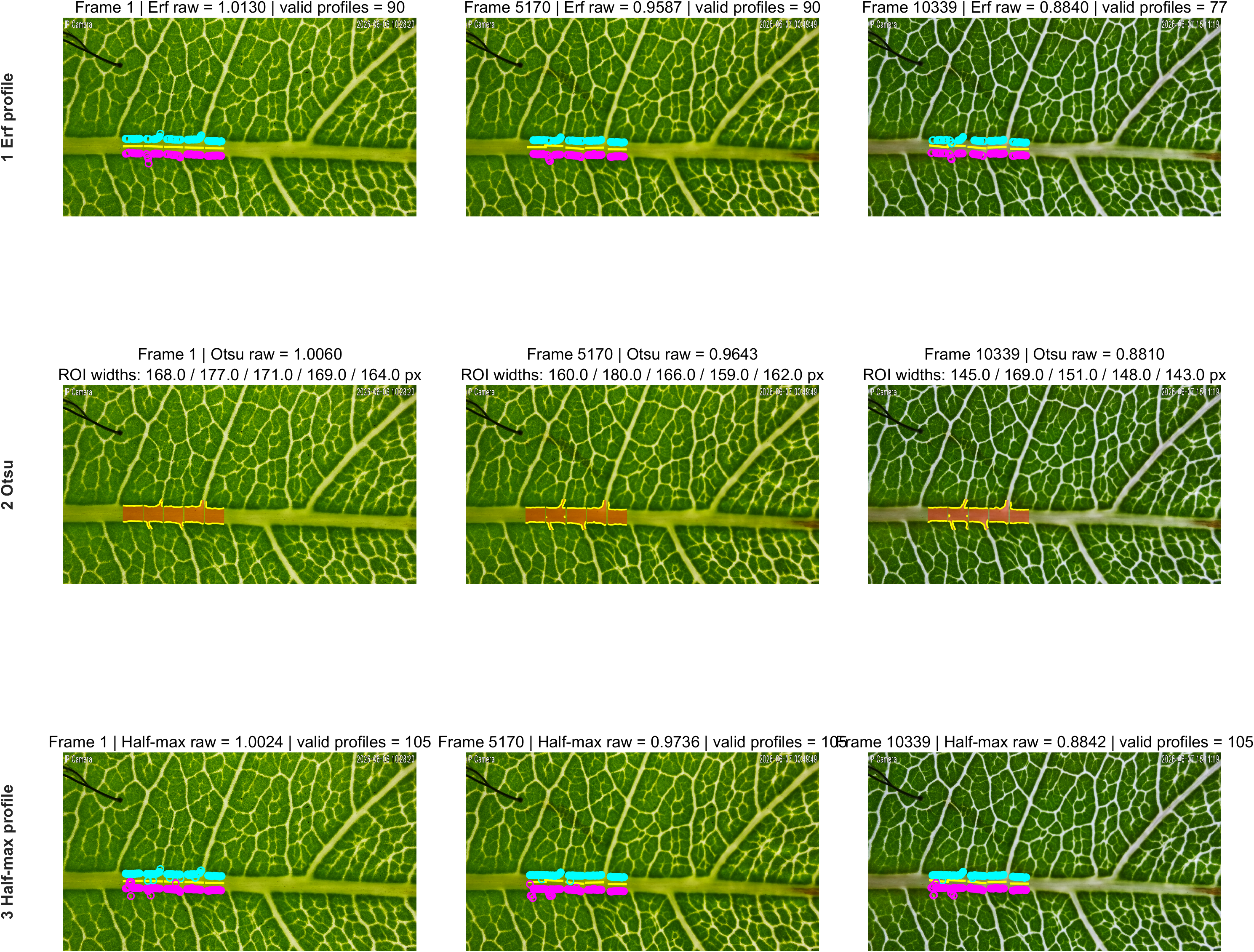

**Fig. S9 Frame-level edge tracking at early, middle and late dehydration.** Columns: frame 1, frame 5170 and frame 10339. Rows: Erf, Otsu and half-max. Colored overlays indicate detected vein edges; Otsu ROI widths are annotated. The three edge definitions track the same vein but differ in edge placement. This panel documents raw-image behavior; quantitative agreement is shown in Fig. S7c and full-run trajectories in Fig. S7d.

**Table S8 Vein width–water potential statistics by run.**

| Run | n | R^2^ | Slope  (% MPa^-1^) | Best lag  (min) | First difference r |
| --- | --- | --- | --- | --- | --- |
| 20260527 | 161 | 0.40 | 29.90 | 720 | 0.18 |
| 20260529 | 89 | 0.35 | 14.11 | -160 | 0.36 |
| 20260602 | 110 | 0.39 | 74.53 | 670 | 0.31 |
| 20260606 | 162 | 0.65 | 17.01 | 560 | 0.22 |
| 20260608 | 130 | 0.26 | -17.56 | -690 | 0.29 |
| 20260609 | 46 | 0.02 | 0.49 | 650 | 0.49 |
| 20260611 | 98 | 0.17 | 2.93 | 560 | 0.46 |
| 20260615 | 177 | 0.03 | -1.68 | 470 | 0.13 |
| 20260617 | 193 | 0.37 | 14.68 | 160 | 0.23 |
| 20260622 | 40 | 0.66 | -6.99 | 700 | 0.68 |
| 20260629 | 177 | 0.42 | 79.63 | 710 | 0.28 |

Linear fit of relative vein width against adjacent-leaf $\Psi$; slope in % MPa^-1^. Best lag is the lag maximizing the raw correlation within ±720 min. First-difference r is the correlation of paired first differences. n is the number of matched width–$\Psi$ observations after 10-min binning of the width series and interpolation of the PLCM $\Psi$ series. It is limited by width-series coverage and is therefore not the same quantity as the paired water-potential n in Table S7. Data are shown for the 11 PLCM runs; no-PLCM control series are retained in the source data but are not shown here.
