## Supplementary material for "Embolism before stomatal closure in *Triadica sebifera*: a same-site leaf-chamber microscope": Method S2: Operating procedure, file structure and outputs of the NewXylem pipeline

This document is the operating protocol of the NewXylem pipeline behind all NewXylem data in the companion manuscripts. Section 1 walks through the five GUI steps (I–V) with the run-folder structure and a dictionary of every output file; the caption of Fig. S10 also records the raw-image archive and the 173-frame software-output demonstration subset provided with the Supporting Information. The accompanying Method S1 validates the fixed-initial-frame state measurement—the sampling-interval dependence of adjacent-frame detection and the measured displacement bound. It accompanies the “Image analysis” subsection of Materials and Methods.

**1. The NewXylem processing pipeline**

**1.1 Architecture: a state path and an event path**

NewXylem processes the PLCM image stack (10 s frame interval, hardware-timed) through five modules: image input, vein extraction, threshold acquisition, illumination/noise correction with water-dynamics computation, and vulnerability-curve generation. Two analysis paths run on the same corrected images and the same threshold set. The main path (the _v0 sheets of Output.xlsx) is a fixed-initial-frame state measurement carrying the stepwise minimum-embolism-area filter (Section 1.5), i.e. a cumulative first-detection measure referenced to the initial frame on a fixed vein-mask denominator (Method S1, Table S5—a design that presupposes a drift-free field of view across the entire sequence, enforced by the PLCM’s circular leaf chamber, which clamps the leaf margin over its full perimeter (Section 1.5); residual displacement and shift response are measured, not assumed, in Method S1, Section 4.3 (Figs S2–S3). The auxiliary path runs two algorithms in parallel on the same corrected images, both without the area filter: a fixed-initial-frame state measurement and an adjacent-frame event measurement (each frame differenced against its predecessor); it is used for comparison animations and sensitivity displays only. All NewXylem quantitative data in the companion manuscripts (PEP time series, PEP at stomatal closure, $\Psi_{PEP,12}$, Weibull shape parameter c, and the coupling coefficient $\bar{C}$ in the companion validation study) derive from the main path; no manuscript datum derives from the no-filter comparison path (Section 1.5). The GUI operating sequence (steps I–V) is illustrated in Figs S4–S11.

**1.2 Image initialization (step I)**

NewXylem accepts only .jpg image sequences acquired by the PLCM camera. Step I (Fig. S10) initializes the run: the frame-acquisition-time table (one .xlsx per run, named and sheeted after the run ID, e.g. 20260606.xlsx / sheet “20260606”; two columns: frame number N and acquisition time) must be prepared in advance, without which the frame-by-frame computation, animation and data output of step IV cannot be time-stamped. Steps II-V must then be completed in sequence; if the program is restarted, all steps are repeated from step II. The synchronously measured LI-6800 gas-exchange and PSY-1 water-potential data are not pipeline inputs; they are required only for the step-V vulnerability-curve analysis (PEP versus leaf water potential) and for the coupling-coefficient analysis of the companion study. The run-folder structure - with the files required before the run and the files written by the pipeline distinguished - is shown below (run 20260606 as an example).

Run-folder structure (run 20260606 as the example).

[IN] = input file that must be prepared BEFORE running NewXylem;

[OUT] = output file PRODUCED by NewXylem (steps IV-V) or by the step-V analysis;

[OUT/IN] = intermediate file produced by an auxiliary script from NewXylem output and consumed by the Cavitools comparison pipeline;

“required” = the minimum inputs, without which the pipeline cannot run.

**Data volume.** The full acquisition of one run is approximately 20 GB (8,000–10,000 frames at 10-s intervals). The 2026 image archive analyzed in this study comprises 11 runs and is estimated at approximately 220 GB; it is therefore not included in the lightweight reproduction package. The Supporting Information instead provide an interval-sampled software-output demonstration subset (see the jpg line below and Fig. S10). The complete image sequences are available from the corresponding author upon reasonable request.

20260606\	run folder (named by run ID)

+- A (1).jpg - A (10339).jpg	[IN, required] PLCM leaf images, 10 s frame interval	(full acquisition; journal deposition: interval-sampled software-output demonstration subset, every 600, every 600 s, 173 frames, continuously renumbered A (1).jpg - A (173).jpg; subset A (k) = original A (1+60(k-1)), so subset A (173) = A (10321); mapping in subset_frame_map.csv)

+- 20260606.xlsx (sheet “20260606”) [IN, required] frame-acquisition-time table (N, Time)

+- png\A (1).png ... [OUT/IN] cropped frames + vein mask for the Cavitools comparison run; exported from the vein-extraction parameters (sheet <run>VeinFun of Output.xlsx); same image sequence and vein mask as the NewXylem main path; this run: full sequence (10,339 frames; 10,339 frames; 173 frames in the provided demonstration subset)

+- subset_frame_map.csv / subset_log.txt [OUT] new-to-original frame mapping and sampling log of the provided demonstration subset (makeSubset600s output)

|

+- Output\	[OUT]	NewXylem (steps IV-V) + step-V analysis products

| +- 20260606Output.xlsx per-frame metrics (sheets Leaf/LeafV/LeafM, _v0, Ori ...)

| +- 20260606_c.xlsx illumination-corrected gray-value series

|+- 20260606AE.xlsx [IN] LI-6800 raw data (gas-exchange log; archived in Output\ for this run)

|+- 20260606WaterP.xlsx [IN] PSY-1 raw data (water-potential log)

| +- 20260606_Pnfull.xlsx [OUT, step V] LI-6800 record aligned to frame times

| +- 20260606_WPfull.xlsx [OUT, step V] PSY-1 water potential aligned to frame times

| +- 20260606Leaf.tif / .fig whole-leaf mask + vulnerability curve

| +- 20260606LeafVein.tif / .fig vein mask + vulnerability curve

| +- 20260606LeafMesophyll.tif / .fig mesophyll mask + vulnerability curve

| +- 20260606OriginAndCorrectedLVM.tif/.fig raw vs corrected series

| +- Leaf120260606.mp4 video1, 6-panel comparison animation

| +- minEmbolismArea20260606.mp4 video2, 3-panel main-path animation

|

+- wujiu59\	[OUT]	Cavitools comparison run (this study)

+- wujiu59.csv / wujiu59.xlsx

+- Processed\Processed-A (n).png	Cavitools processed frames

+- Preview\

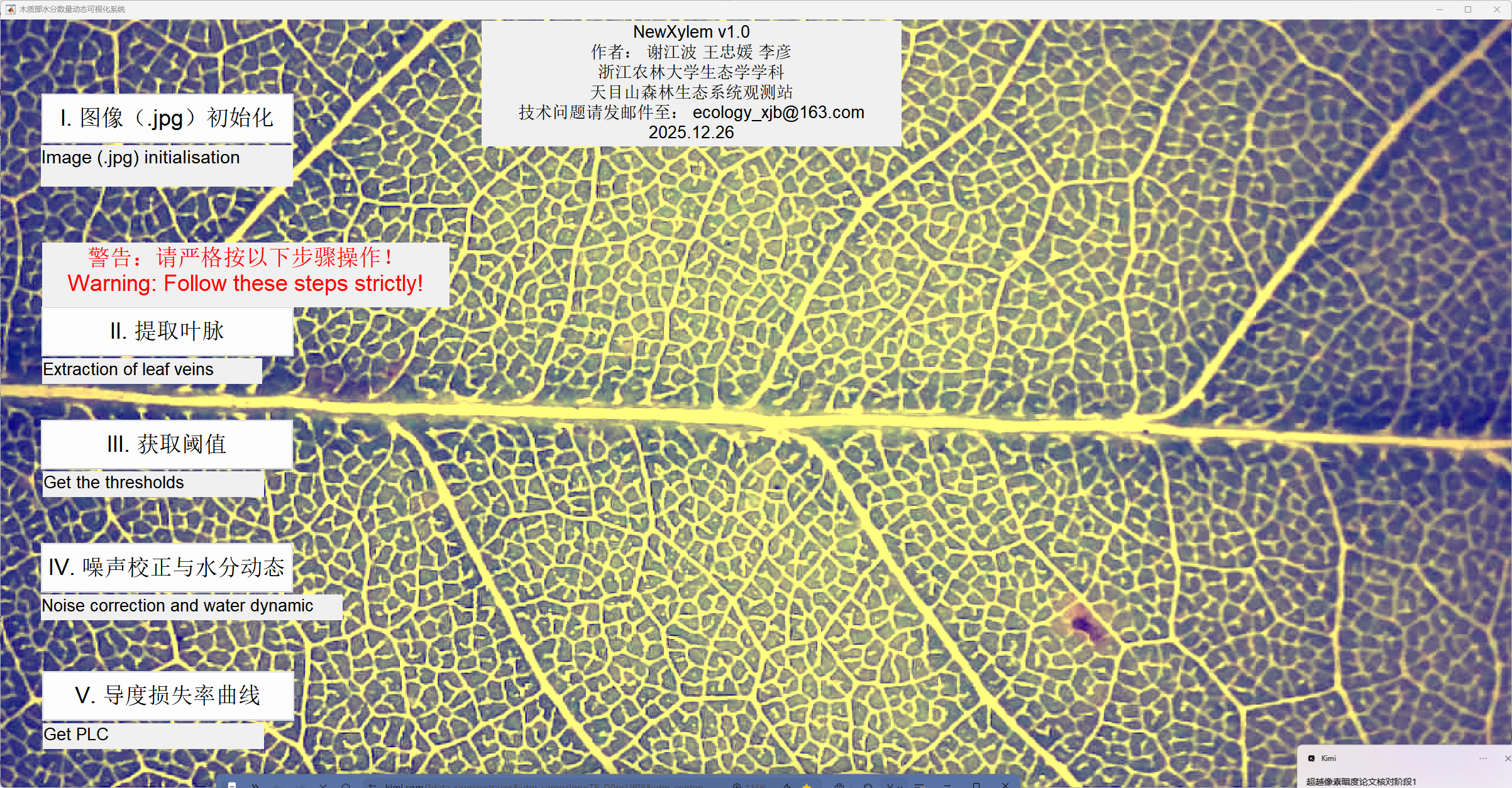

**Fig. S10 Main program (step I, image initialization).** Button I is the image-initialization pushbutton. NewXylem currently accepts only .jpg image sequences acquired by the PLCM camera; the frame-acquisition-time table (<run>.xlsx, sheet <run>: frame number and acquisition time) must be prepared in advance, without which the frame-by-frame computation, animation and data output of step IV cannot be time-stamped. Steps II-V must be completed in sequence; if the program is restarted, all steps are repeated from step II. The synchronously measured LI-6800 gas-exchange and PSY-1 water-potential data are not pipeline inputs; they are required only for the step-V vulnerability-curve analysis (PEP versus leaf water potential) and for the coupling-coefficient analysis of the companion study. Each dehydration run (~24 h, 10-s frame interval) yields 8,000–10,000 JPG images (~20 GB per run), giving an estimated total of approximately 220 GB for the 11 runs in the 2026 archive analyzed here. This complete image archive is not included in the lightweight reproduction package; a 173-frame software-output demonstration subset (every 60th frame, i.e. one frame every 600 s, from run 20260606) is therefore provided with the Supporting Information; the subset frames are continuously renumbered A (1).jpg to A (173).jpg, where subset A (k) equals full-sequence A (1+60(k-1))—thus subset A (173) = A (10321), not the terminal frame—and the new-to-original frame-number and timestamp mapping is provided in subset_frame_map.csv. The subset was not recalibrated and is intended only to demonstrate software outputs, not to reproduce the quantitative results; all parameters below are tuned for the native 10 s series. The complete image sequences are available from the corresponding author upon reasonable request.

Tables S9 and S10 document the contents of the run folder in full: Table S9 lists every sheet written into <run>Output.xlsx, and Table S10 the remaining output files. The 18 per-frame metrics exported in sheets <run>Leaf, <run>LeafV and <run>LeafM are defined in Table S11 (Section 1.6). The PEP series used in the companion manuscripts is the emEDnoemvein column of sheet <run>LeafV_v0.

**Table S9. Sheets of <run>Output.xlsx (step IV; sheet names carry the run ID).**

| **Sheet** | **Content** |
| --- | --- |
| <run>VeinFun | Vein-extraction parameter written at step II: thresholdH, the grayscale threshold of the vein mask (slider value; 2 flags the automatic extractor). |
| <run>Ori / <run>LVM | Per-frame illumination series: N (frame index), Time (Excel serial), L, V, M (mean grayscale: V of the vein mask, M of the mesophyll mask, L = mean of V and M), timeInterval (seconds since the first frame + 1), HSM / dmyHSM / HSMn (timestamps, UTC+8). Ori = uncorrected series; LVM = illumination-corrected series (identical when no correction is applied). |
| <run>LeafV | Vein-layer per-frame metrics, 18 columns (defined in Table S11). The companion manuscripts instead use the cumulative first-event PEP column in <run>LeafV_v0. |
| <run>Leaf / <run>LeafM | Same 18-column structure for the whole-leaf and mesophyll layers. |
| <run>LeafV_v0 / <run>Leaf_v0 | Main-path fixed-initial-frame outputs (no adjacent-frame _near columns): nine columns each, including net optical state and candidate post-embolism refilling. There is no <run>LeafM_v0 sheet. |
| Sheet1–Sheet3 | Empty default sheets created by MATLAB; no content. |

**Table S10. Other output files of a run folder.**

| **File** | **Sheet** | **Content** |
| --- | --- | --- |
| <run>_c.xlsx | <run>LeafVM_c | LeafV_c, LeafM_c: illumination-corrected mean-grayscale series of the vein and mesophyll layers (used for the vulnerability-curve plots). |
| <run>_Pnfull.xlsx | <run>Pn | N, dmyHSM, A (net assimilation), E (transpiration): LI-6800 record aligned to frame times (step V analysis). |
| <run>_WPfull.xlsx | <run>waterPotential | N, dmyHSM, WP: PSY-1 stem water potential aligned to frame times (step V analysis). |
| <run>Leaf / LeafVein / LeafMesophyll .tif/.fig | — | Layer masks plus the fitted vulnerability curves. |
| <run>OriginAndCorrectedLVM .tif/.fig | — | Raw vs illumination-corrected L/V/M series. |
| Leaf1<run>.mp4 | — | video1: six-panel adjacent-frame (event-view) comparison animation, no-filter path. |
| minEmbolismArea<run>.mp4 | — | video2: three-panel main-path animation (fixed-initial-frame, area-filtered). |

**1.3 Leaf-vein extraction and layer separation (step II)**

In transmission mode, the formation of an air–water interface scatters incident light: embolized veins darken, and refilled veins brighten as transmission recovers. All NewXylem thresholds are bidirectional: darkening beyond the embolism threshold counts as embolism; brightening beyond the repair threshold is recorded as a brightening candidate. Vein and mesophyll are separated by a pre-defined binary mask drawn before each run and held fixed across the sequence, so the spatial definition of “vein pixels” is identical at every time point. Three layers are carried through the pipeline — the vein layer (xylem embolism detection), the mesophyll layer (tissue-level water dynamics, used as a reference), and the whole-leaf layer (illumination-correction reference) — each with its own PEP output; only the vein layer is validated and used in the companion manuscripts. The vein mask is extracted interactively at step II (Fig. S11): algorithm 1 slides a threshold until extraction is satisfactory over the whole leaf, and algorithm 2 provides direct extraction when algorithm 1 is incomplete.

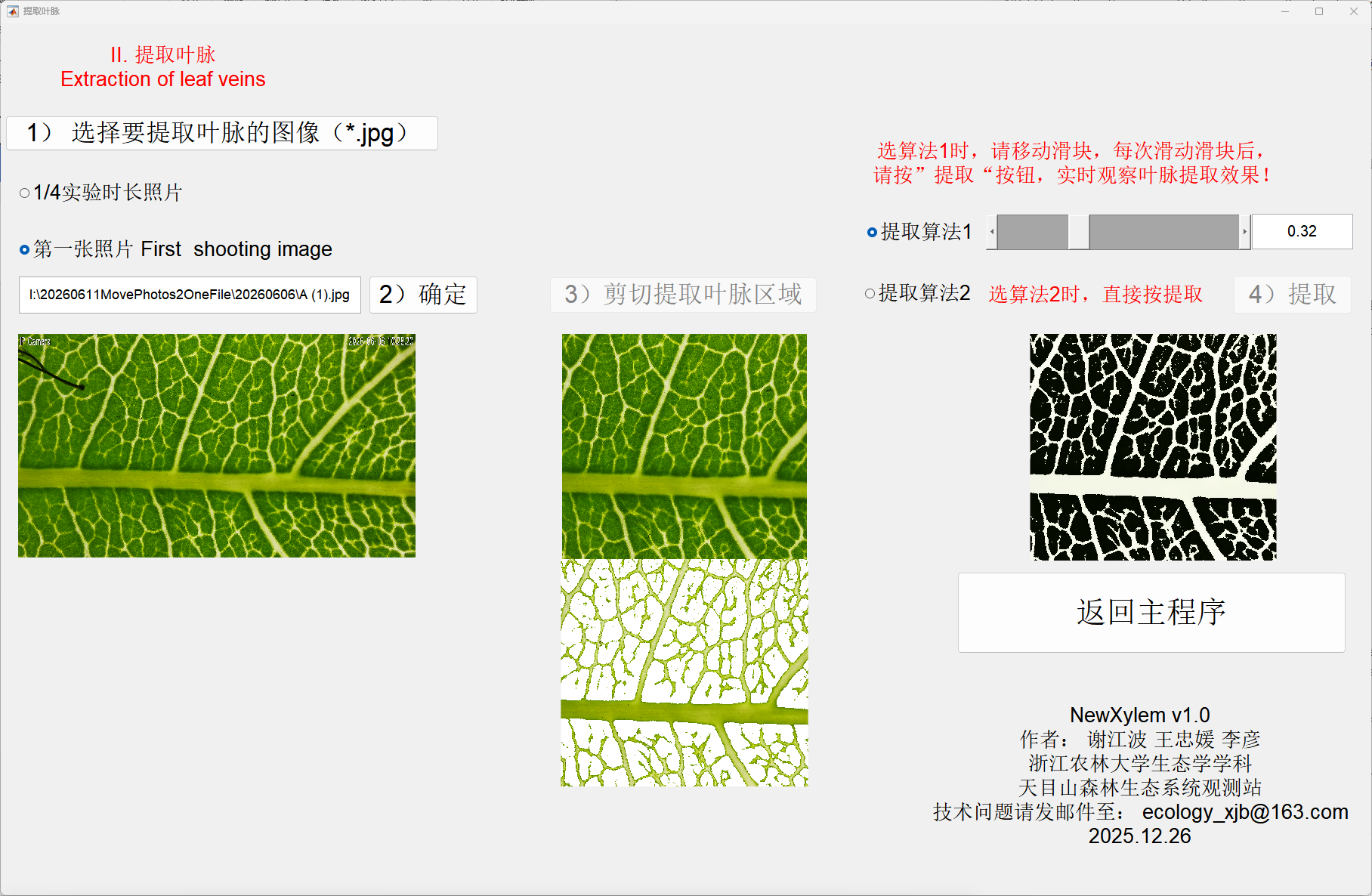

**Fig. S11 Leaf vein extraction (step II).** Two algorithms are provided: algorithm 1 lets the user slide a threshold until vein extraction is satisfactory over the whole leaf; if algorithm 1 is incomplete, algorithm 2 is recommended for direct extraction.

**1.4 Threshold acquisition and minimum embolism area (step III)**

For a user-selected contrast frame, per-layer thresholds are initialized as the 1st percentile of negative frame differences (darkening = embolism) and the 99th percentile of positive differences (brightening = refilling), then fine-tuned interactively against a pseudo-color overlay. Because the main and auxiliary paths share this threshold set, any difference between them is attributable to the differencing paradigm and the area filter alone. At the end of step III (Fig. S13), the minimum embolism area is set by sliding a threshold until elongated patchy embolism first appears (recommended 200–300 px); this initializes the area filter whose frame-varying schedule is described in Section 1.5.

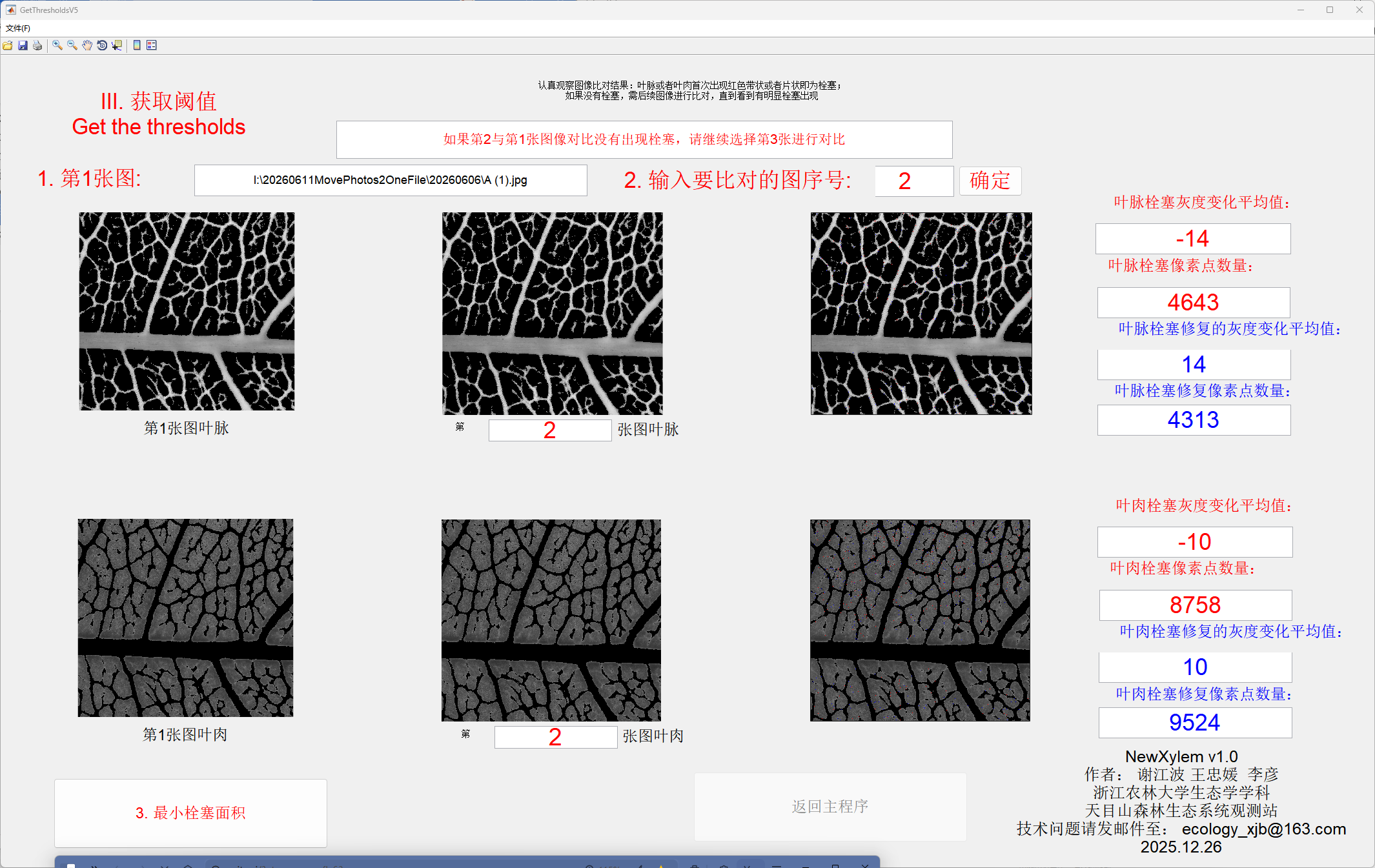

**Fig. S12 Threshold acquisition (step III).** Four thresholds are set in total, for the vein and mesophyll layers. The initial frame is fixed as the first image of the sequence; a later frame is entered in edit box 2 until red embolism appears in the veins (highlighted pixels are embolism candidates — the 1st percentile of negative differences, i.e. the darkest regions relative to the initial frame; an embolism threshold between −15 and −13 is recommended and can be matched to the individual leaf, species and dehydration rate). Pressing pushbutton 3 (lower left) then opens the minimum-embolism-area page, which sets the minimum connected area that embolism candidates must exceed to be counted as embolism.

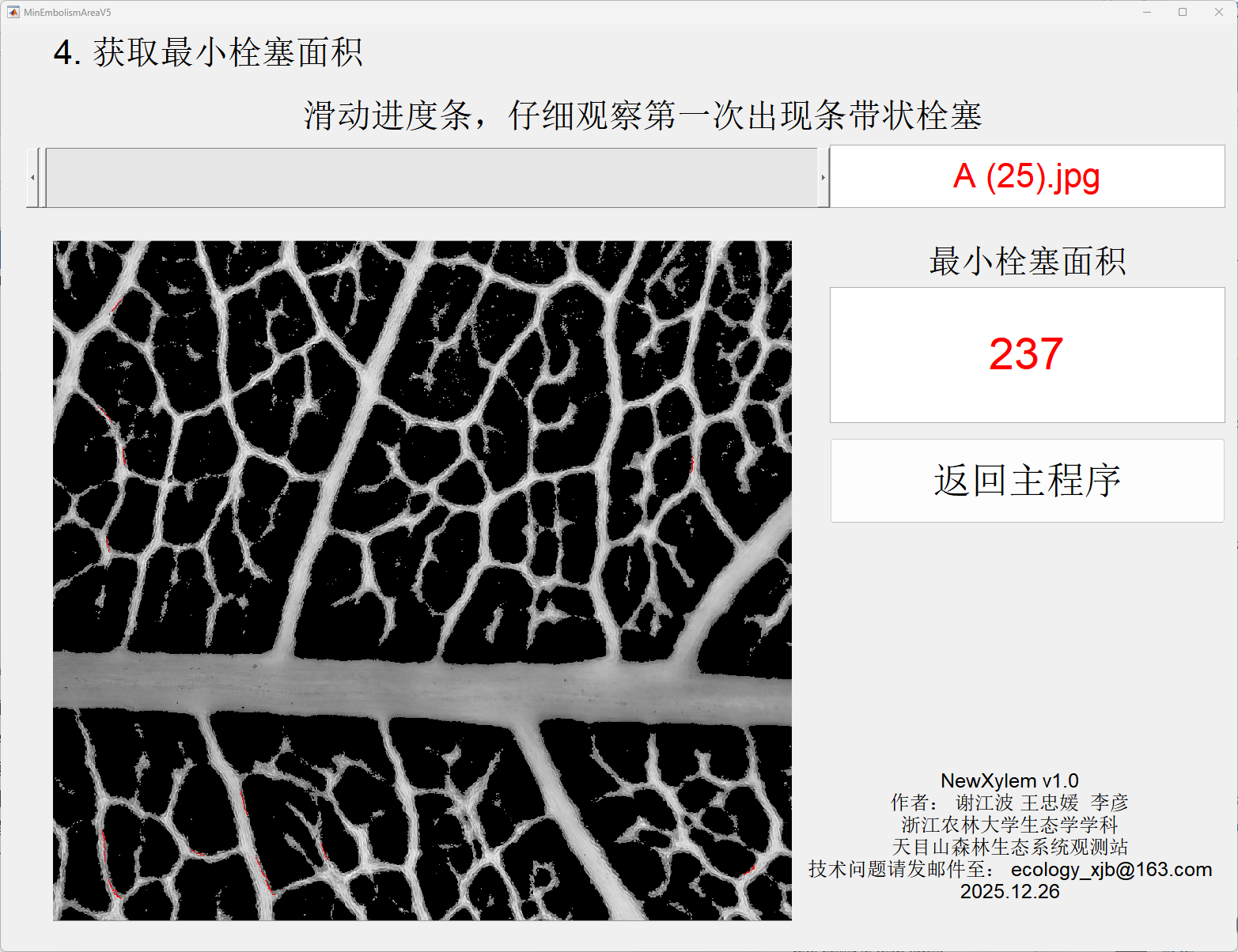

**Fig. S13 Minimum embolism area (end of step III).** Slide the upper slider until elongated patchy embolism (red elongated clusters) first appears in the veins; the recommended minimum embolism area is 200–300 px. Press “Return to main program” to confirm the minimum-area threshold and proceed to noise correction and frame-by-frame embolism computation.

**1.5 Illumination correction and parameter schedules (step IV)**

LED output drifts in discrete steps over long-duration sequences (tens to hundreds of hours). NewXylem defines an LED stabilization window (default 360 frames, user-editable), detects illumination jumps with a sliding window (width 10, adaptive threshold), and applies a layered step correction to the vein, mesophyll, and whole-leaf gray-value series separately. Without this step, illumination jumps would be parsed as simultaneous brightening (spurious refilling) events.

During dehydration the leaf shrinks and vein boundaries move; because the main path references a fixed initial frame, boundary movement can masquerade as embolism or refilling at vein edges. NewXylem controls this at two levels. (i) Physical locking: the circular PLCM chamber clamps the leaf margin over its full perimeter (patent-pending), imposing a fixed-boundary condition that suppresses gross in-plane motion. (ii) Model-based suppression: for the shrinkage that survives the lock, the leaf-width trajectory during dehydration is a monotone-decreasing logistic function (Brodribb et al., 2021, Fig. 3d), whose first derivative — shrinkage speed — is a symmetric peak (slow early, maximal mid-dehydration, slow late). The symSegment function (a custom MATLAB function of the NewXylem pipeline; it generates a symmetric mountain-shaped vector — ascending in fixed frame blocks from a user-set minimum to a mid-sequence maximum, then mirrored — so that the boundary-band width tracks shrinkage speed) converts this derivative shape into a per-frame dilation radius extendVM (default range 10–20 px, GUI-adjustable), defining a boundary band along every vein–mesophyll interface; brightening within the band is forced to background on both layers, removing the refilling-direction artifact channel. Residual mid-lamina displacement is quantified, not assumed away, in Method S1, Section 4.3 (Figs S2–S3).

The main path applies bwareaopen (the connected-component area-opening function of the MATLAB Image Processing Toolbox) with a per-frame minimum area scheduled by logistic interpolation (logisticSegmentInt, a custom NewXylem function) between user-set platforms. Under the default schedule the threshold holds at its upper platform (typically 200–300 px, run-specific, GUI-adjustable) for the first ~90% of the sequence and drops to zero in the final segment. The two-phase shape is deliberate. Early-to-mid sequence: because first-occurrence accounting permanently locks early detections into PEP, false positives at this stage are irreversible, and the embolism–hydration contrast is weakest — so the threshold is held high to reject small ambiguous clusters. Final segment: as embolism approaches saturation, remaining patent tissue fragments into small islands and new embolism appears only as small-area patches; relaxing the threshold to zero (when shrinkage-driven artifacts have subsided, Section 1.5) prevents truncation of the vulnerability-curve tail (P₈₈ region). The platforms are user-adjustable in the GUI to match species, individual leaves, and dehydration rates (leaf traits vary substantially within a single tree; Fuchs et al., 2021). A no-filter path is retained solely for comparison animations and sensitivity displays; it enters no manuscript data.

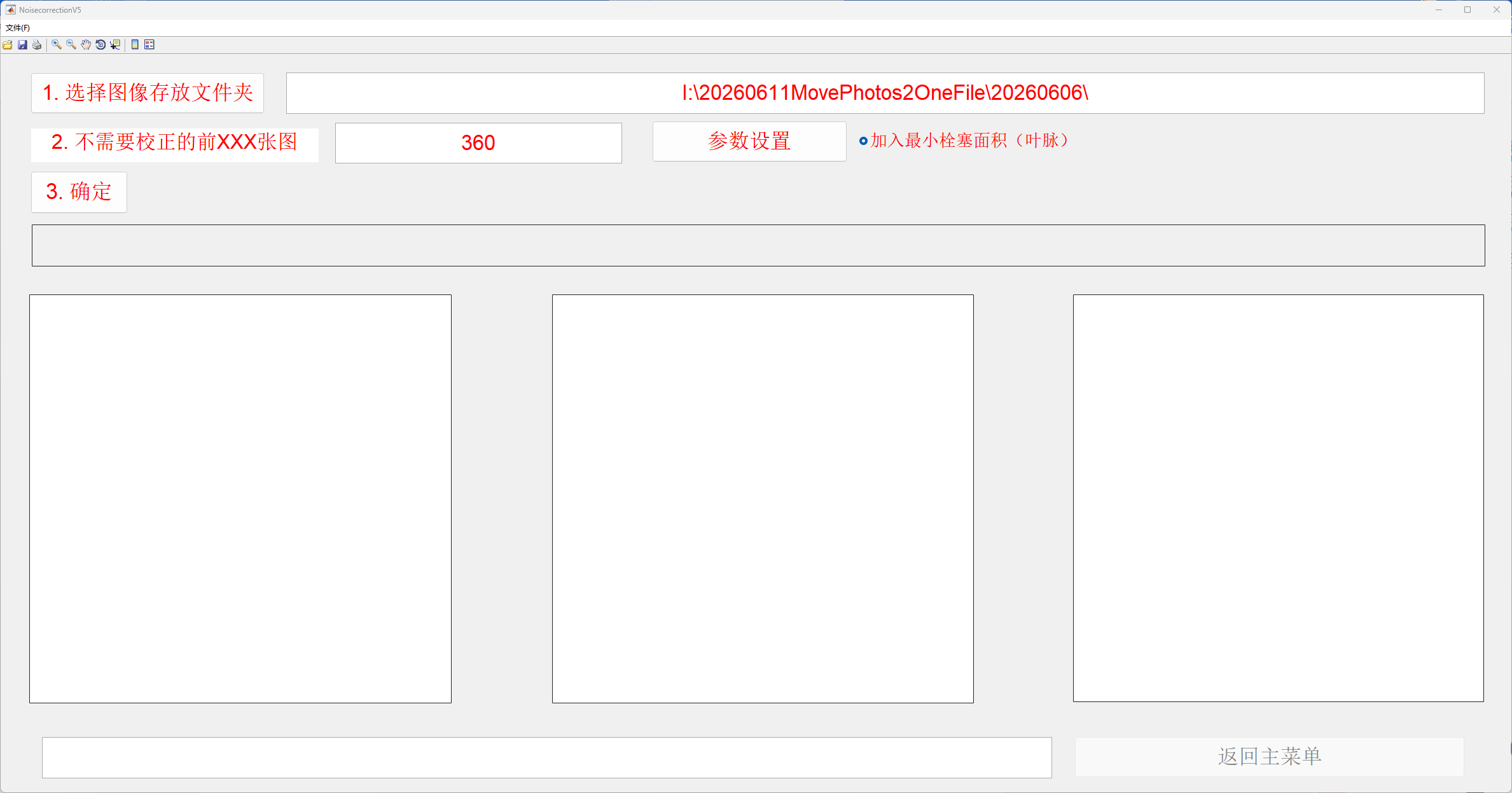

**Fig. S14 Noise correction, frame-by-frame embolism computation, animation and data output (step IV).** Enter in edit box 2 the number of leading frames that need no noise correction; under the current camera configuration the first 360 frames (10 s per frame, i.e. the first hour of images) are uncorrected. Press “Parameter settings” to open the page for the displacement and minimum-embolism-area schedules (area filtering is enabled by default; Fig. S15).

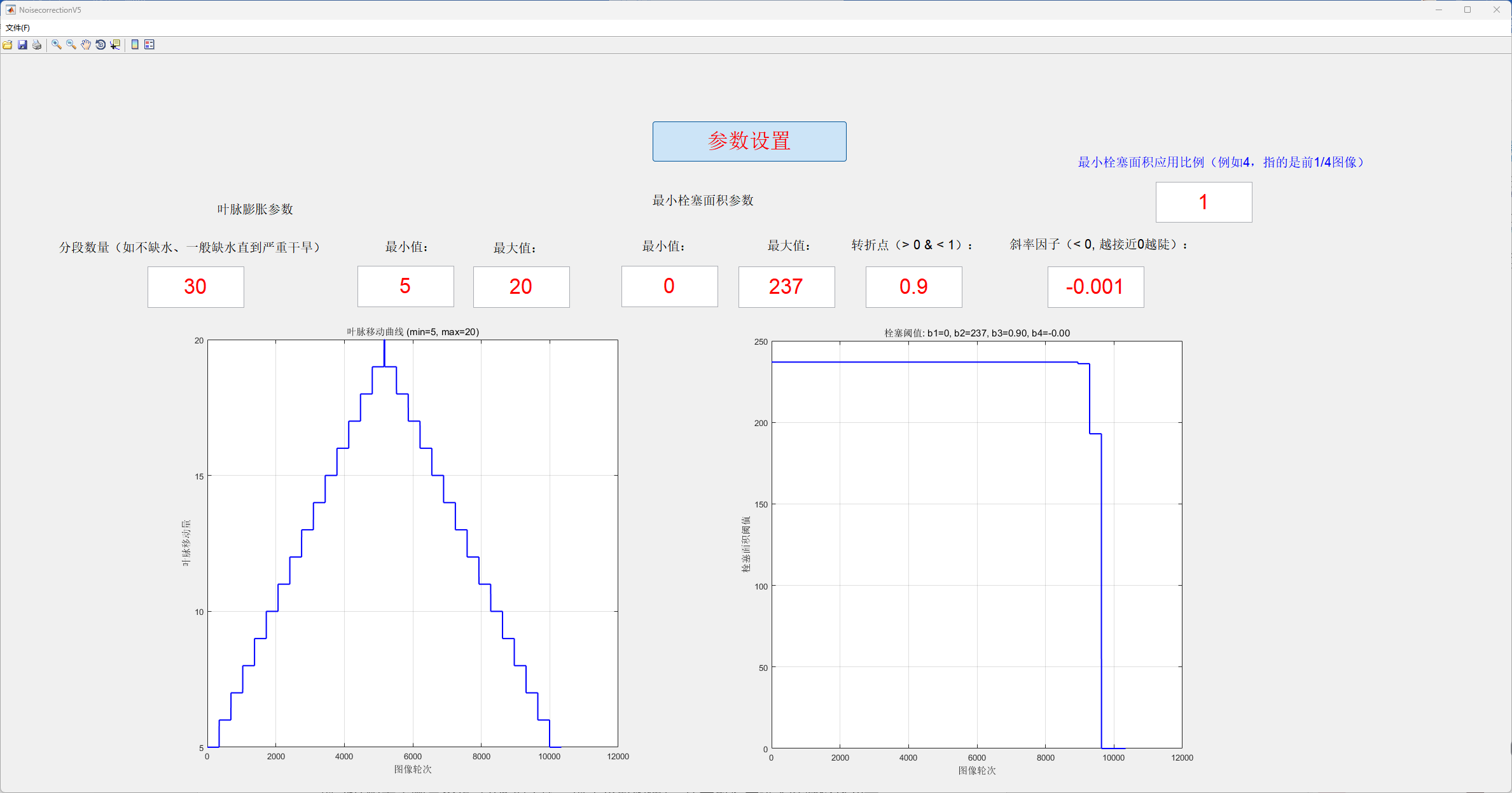

**Fig. S15 Parameter settings for vein displacement and the frame-varying minimum embolism area (settings page of step IV).** (a) Model-based suppression: for the shrinkage that survives the lock, the leaf-width trajectory during dehydration is a monotone-decreasing logistic function (Brodribb et al., 2021, Fig. 3d), whose first derivative — shrinkage speed — is a symmetric peak (slow early, maximal mid-dehydration, slow late). The symSegment function (a custom MATLAB function of the NewXylem pipeline; it generates a symmetric mountain-shaped vector — ascending in fixed frame blocks from a user-set minimum to a mid-sequence maximum, then mirrored — so that the boundary-band width tracks shrinkage speed) converts this derivative shape into a per-frame dilation radius extendVM (default range 5–20 px, GUI-adjustable), defining a boundary band along every vein–mesophyll interface; brightening within the band is forced to background on both layers, removing the refilling-direction artifact channel. (b) Minimum-embolism-area schedule: under the default schedule the threshold holds at its upper platform (typically 200–300 px, run-specific, GUI-adjustable) for the first ~90% of the sequence and drops to zero in the final segment; the platforms are user-adjustable in the GUI to match species, individual leaves and dehydration rates (leaf traits vary substantially within a single tree; Fuchs et al., 2021). After the parameters are confirmed, pressing button 3 automatically completes noise correction, animation output and darkening/brightening data output for the vein, mesophyll and whole-leaf layers.

**1.6 Computation, output metrics and vulnerability-curve fitting (step V)**

At step V the pipeline runs both analysis paths on the corrected images: the main path (fixed-initial-frame + area filtering) renders three-panel embolism animations of the vein, mesophyll and whole-leaf layers, and the auxiliary path (both differencing paradigms, unfiltered) renders six-panel comparison animations; a full run on a >24 h sequence typically takes >7 h (Fig. S16). Each frame exports 18 metrics in the unfiltered dual-baseline sheets and nine in the fixed-reference _v0 sheets, spanning state, event, and recovery families (Table S9). Vulnerability curves are fitted with a Weibull function,

$$PEP=100\times(1-e^{\left[ -\left( \frac{\Psi}{a} \right)^{c} \right]})$$

where a is the scale parameter (a ≈ $\Psi_{PEP,50}$); exactly $\Psi_{PEP,50}$ = $a\cdot(ln 2)^(1/c)$ and $c$is the shape parameter (the “Weibull shape parameter” reported in the companion manuscripts; larger c = a steeper transition). Curves were fitted by transformed linear regression, with constrained nonlinear fitting as fallback when necessary.

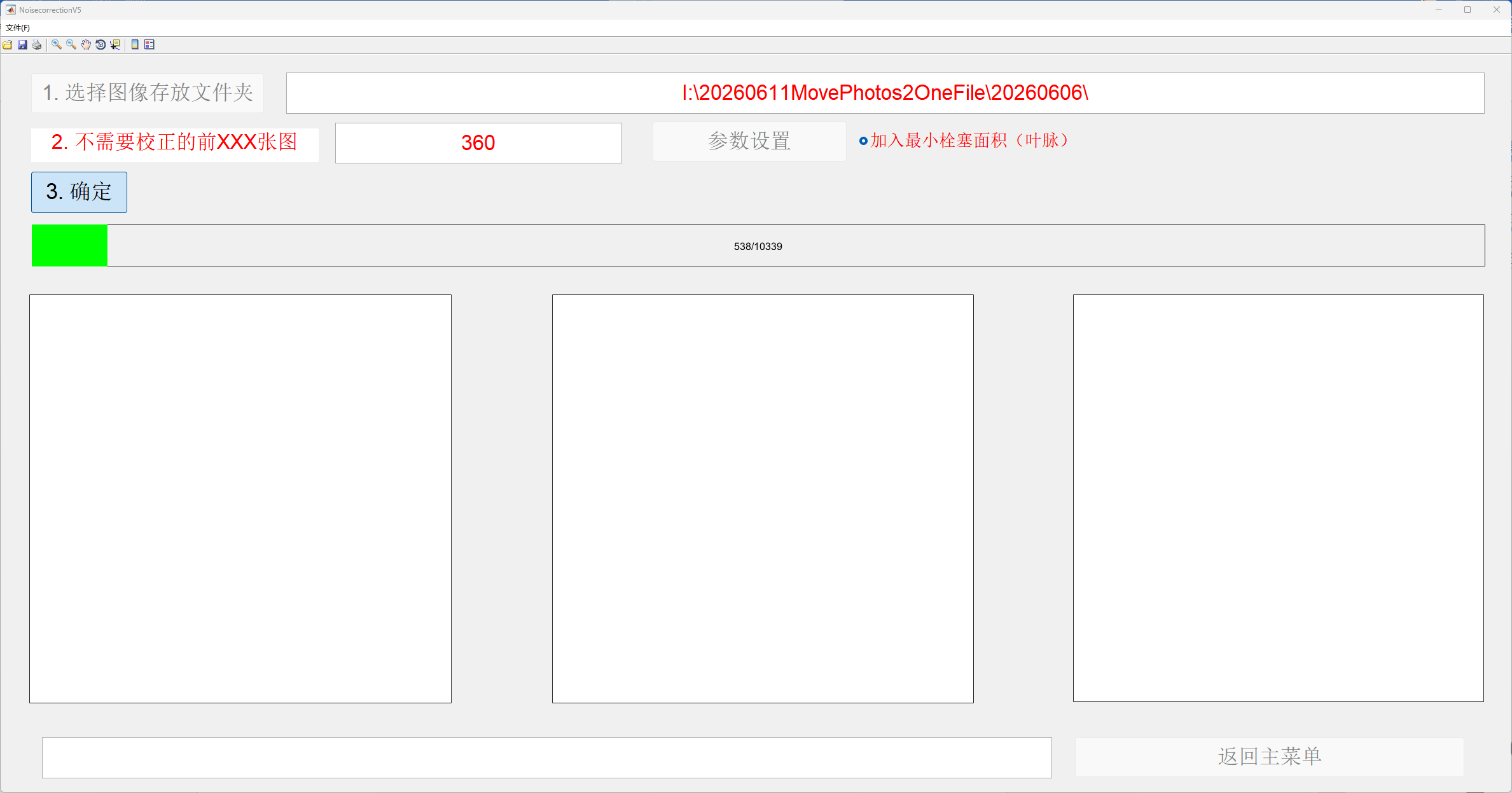

**Fig. S16 Computation process and duration (step V).** To allow direct comparison with adjacent-frame algorithms such as OSOV and Cavitools, this step runs a main path and an auxiliary path: the main path (fixed-initial-frame algorithm + area filtering) outputs three-panel embolism animations for the vein, mesophyll and whole-leaf layers; the auxiliary path (fixed-initial-frame differencing plus adjacent-frame differencing, both without area filtering) outputs six-panel animations of both algorithms for all three layers. Because dehydration is very long (typically >24 h), a 10 s-interval sequence usually contains 8,000–10,000 frames, and both paths are computed, a full run typically takes >7 h.

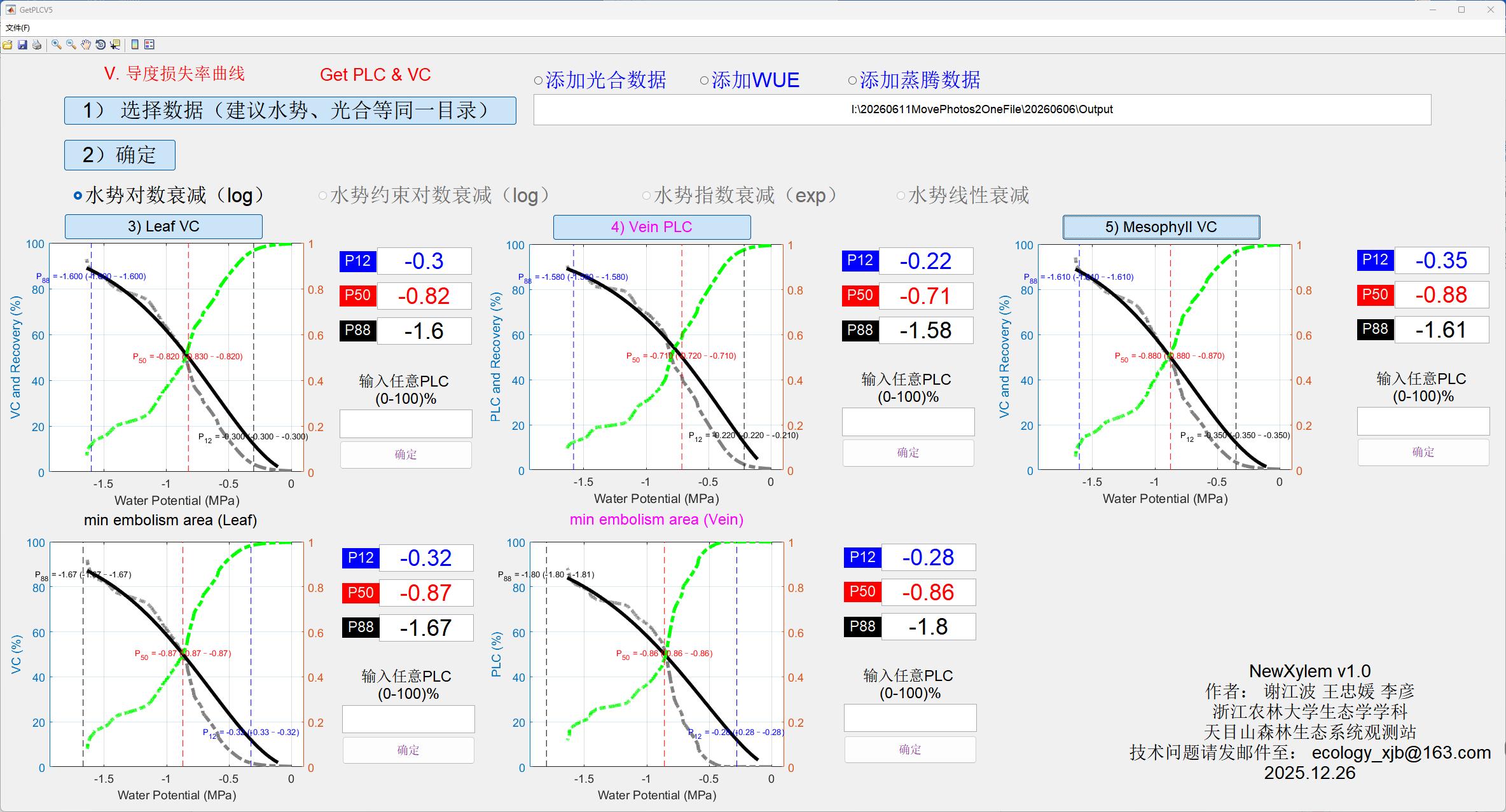

**Fig. S17 Vulnerability curves of the vein, mesophyll and whole-leaf layers.** Upper row: fixed-initial-frame curves without the minimum-area filter; lower row: fixed-initial-frame curves with the minimum-area filter. The mesophyll layer shares the vulnerability-curve panel in the first row, third column — the mesophyll is never area-filtered in the program. To date only the vein layer has been validated: at the leaf level both OSOV and Cavitools likewise focus on vein vulnerability curves, so only the vein layer is validated here for comparison; validation of the mesophyll and whole-leaf layers is ongoing.

These metrics are operationally defined by their respective image-differencing and bookkeeping rules; their physiological interpretation, particularly the attribution of brightening to conduit refilling and of net optical state to hydraulic conductivity, requires further experimental validation. Whole-leaf state and event counts combine the separately thresholded vein and mesophyll pixel states; mesophyll metrics are not direct measures of conduit embolism.

**Table S11. The 18 per-frame output metrics of NewXylem** (sheet [date]Leaf of Output.xlsx; analogous vein and mesophyll metrics use the suffixes vein and M in [date]LeafV and [date]LeafM).

| **Metric** | **Reference** | **Definition** |
| --- | --- | --- |
| d2leaf | t_0_, state | Current darkening vs t0. Use: descriptive fixed-reference optical contrast. Limit: no embolism-history memory; not a strict net-embolism or refilling metric. |
| emEDnoem | *t*_0_, state | Cumulative first-event embolism %; each pixel counted once. Use: accumulated embolism history and unidirectional-dehydration vulnerability curves. Limit: never decremented by brightening; not the current net state. |
| i2leaf | *t*_0_, state | Current brightening vs t0. Use: general optical-recovery diagnostics. Limit: may include never-embolized pixels; not strict post-embolism refilling. |
| reCanEm | *t*_0_, state | Transition-deduplicated brightening diagnostic under the existing bookkeeping rule. Use: exploratory optical recovery. Limit: not conditioned on a verified prior embolism register; not strict post-embolism refilling. |
| Photo2plc | *t*_0_, ratio | Ratio of pixels not currently dark to currently dark pixels. Use: optical-ratio diagnostics. Limit: not a direct photosynthetic-capacity measurement; unstable when the denominator approaches zero. |
| Photo2leaf | *t*_0_, state | 100 − emEDnoem. Use: complementary cumulative optical index. Limit: not current net functional or photosynthetic tissue when brightening occurs. |
| i2d | *t*_0_, ratio | Total brightening flux ÷ total darkening flux since t0. Use: relative optical-change diagnostics. Limit: not a state percentage; sensitive to near-zero denominators. |
| d2leaf_near | adjacent, event | Per-frame darkening vs the previous frame. Use: transient-event diagnostics. Limit: not a fixed-reference state; slow changes may be missed. |
| emEDnoem_near | adjacent, event | Per-frame newly darkened % under adjacent-frame bookkeeping. Use: event detection. Limit: not cumulative; sensitive to interval and thresholding. |
| i2d_near | adjacent, ratio | Per-frame brightening:darkening flux ratio. Use: short-timescale optical diagnostics. Limit: not a state metric; unstable near zero darkening. |
| reEDnore_near | adjacent, event | Per-frame brightened % between consecutive frames. Use: general brightening-event diagnostics. Limit: not strict post-embolism refilling. |
| Photo2plc_near | adjacent, ratio | Adjacent-frame capable:darkened ratio. Use: exploratory optical-ratio diagnostics. Limit: not direct photosynthetic capacity; denominator-sensitive. |
| Photo2leaf_near | adjacent, state | 100 − SumemEDnoem_near. Use: complementary adjacent-path cumulative optical index. Limit: not current net functional tissue. |
| SumemEDnoem_near | adjacent, state | Cumulative first-event % in the adjacent-frame path. Use: accumulated adjacent-path optical history. Limit: differs from fixed-reference PEP and remains cumulative under brightening. |
| netEmleaf | *t*_0_, history-aware state | Current net optical state: darkening enters the register, qualifying post-embolism brightening exits it, and neutral frames preserve state. Use: dehydration–rehydration or fluctuating-water-potential designs. Limit: optical state, not hydraulic PLC. |
| postEmRefillleaf | *t*_0_, event | Per-frame % of previously registered embolized pixels that brighten and exit the register. Use: candidate post-embolism optical-refilling events. Limit: event metric, not a state percentage or proof of restored conductivity. |
| netEmleaf_near | adjacent, history-aware state | State accumulated from adjacent-frame darkening/brightening events. Use: short-timescale diagnostics. Limit: sensitive to noise, missed slow changes and drift; not equivalent to fixed-reference netEmleaf. |
| postEmRefillleaf_near | adjacent, event | Per-frame embolized-to-bright transitions under adjacent-frame bookkeeping. Use: candidate short-timescale refilling diagnostics. Limit: interval- and threshold-sensitive; not proof of hydraulic recovery. |

**Scope, interpretation and data inclusion.** Table S11 is a software-output dictionary and does not imply that every listed output was analyzed or physiologically validated in this study. The history-aware net-state and strict post-embolism refilling metrics are intended primarily for dehydration–rehydration or fluctuating-water-potential designs and were not analyzed here. The reproduction package includes only the variables required to reproduce the analyses reported in the main text and Supporting Information. Unused whole-leaf, mesophyll, adjacent-frame and history-aware outputs are not part of the analyzed dataset, and their physiological meaning requires further experimental validation.

The current NewXylem implementation additionally outputs history-aware net optical-state metrics (netEmleaf and netEmleaf_near) and candidate post-embolism optical-refilling event metrics (postEmRefillleaf and postEmRefillleaf_near). These metrics were developed for dehydration–rehydration and fluctuating-water-potential designs. They were not analyzed or physiologically validated in the present study, and no results or claims regarding hydraulic recovery are based on them.
