## Supplementary material for "Embolism before stomatal closure in *Triadica sebifera*: a same-site leaf-chamber microscope": Method S3: Normalization principles and inferential constraints for dual-algorithm comparison

This document clarifies the mathematical relationship between the two algorithms outputs, explains why normalization can only serve as a visual aid, and establishes the inferential limit that prevents normalized values from being treated as equivalent measurements.

### 1. Mathematical definition of PEP for both algorithms

First, define the symbols to avoid confusion:

**Table S12 Symbol definitions for pixel-based embolism detection and normalization of Cavitools output**

| Symbol | Meaning |
| --- | --- |
| M | Total pixels within the fixed vein mask (same ROI for both algorithms) |
| $E_{i}^{NX}$ | Cumulatively registered embolized pixels detected by NewXylem through frame *i* |
| $E_{i}^{Cat}$ | Newly embolized pixels detected by Cavitools in frame *i* (frame-differenced) |
| $E_{final}^{Cat}=\sum_{j=1}^{N} E_{j}^{Cat}$ | Cumulative sum of all embolized pixels detected by Cavitools across the entire sequence |

**NewXylem (absolute proportion):**

$${NX}_{PEP,i}=\frac{E_{i}^{NX}}{M}\times100\%$$

*Physical meaning:* The cumulative proportion of vein pixels first detected as embolized relative to the initial frame; the register is non-decreasing and its upper bound is determined by mask coverage.

**Cavitools / OSOV (relative cumulative proportion):**

$${{Cat}_{PEPraw,i}=RelArea}_{i}=\frac{\sum_{j=1}^{i} E_{j}^{Cat}}{\sum_{j=1}^{N} E_{j}^{Cat}}\times100\%= \frac{\sum_{j=1}^{i} E_{j}^{Cat}}{E_{final}^{Cat}}\times100\%$$

*Physical meaning:* The proportion of embolism events that have occurred up to frame *i*, relative to the total detectable events across the entire dehydration sequence. By definition, RelArea = 100% at the end of dehydration, regardless of mask coverage.

### 2 Mathematical principles of normalization

Given that both algorithms use the same mask (M is identical), if we assume they identify the same embolized pixels in each frame, then the cumulative sums would also be equal. Under this assumption, the following relationship holds:

$${{Cat}_{PEP,raw,i}=RelArea}_{i}={NX}_{PEP,i}\times k$$

$$k=\frac{\sum_{j=1}^{N} E_{j}^{Cat}}{M}= \frac{{NX}_{PEP,final}}{100\%}$$

where $k$ is the normalization factor, with 0 < $k$≤ 1.

Key corollaries:

- If all masked veins eventually embolize, then *k* = 1, and the two algorithms are directly comparable in absolute terms.
- If only 70% of masked veins embolize ($\sum_{j=1}^{N} E_{j}^{Cat}$ = 0.7M), then $k$ = 0.7, and Cavitools 100% corresponds to NewXylem 70%.
- However, these corollaries are purely mathematical; their physical validity depends on the critical assumption that both algorithms identify the same pixels, which is discussed in Section 3.
- 3 Why normalization can only serve as “visual aid”, not “equivalent conversion”

The mathematical relationship above holds only if both algorithms identify the same embolized pixels in every frame. This premise fails for three fundamental reasons:

3.1 Increment-gated detection introduces non-linear, time-dependent bias (core issue)

Cavitools gates on the adjacent-frame increment: a fixed grayscale threshold (default 5 gray levels per interval) truncates slow darkening, and a fixed median kernel (default 9) erodes small dispersed clusters; together they systematically exclude early, small embolized patches:

Early micro-bubbles: appear as isolated faint dots whose per-interval darkening stays below the fixed grayscale increment threshold, and the median kernel erodes such small dispersed clusters—excluded by Cavitools.

Fine vein network embolism: small, narrow, slowly darkening patches whose per-interval increment falls below the same gate—excluded by Cavitools.

These embolisms may be retained by NewXylem.

Consequence: the two algorithms do not detect the same pixels, and the discrepancy is not a constant proportional scaling, but a time-varying selective under-detection. Early in dehydration Cavitools detects far fewer pixels than NewXylem; late in dehydration the two may converge.

3.2 Stepwise sampling vs. continuous tracking

Cavitools typically performs frame-differencing at 2–10 min intervals, yielding discrete sampling. NewXylem can track continuously. Even if physical embolism spreads at a constant rate, Cavitools exhibits stepwise jumps, while NewXylem produces a smooth curve. The two are mathematically non-equivalent on a frame-by-frame basis.

3.3 Differential robustness to image motion

Cavitools relies on frame-differencing, making it extremely sensitive to image motion. Motion artifacts generate false embolized pixels that are counted in CT, whereas NewXylem’s physical clamping and boundary suppression reduce this artefact channel. When CT contains noise, the conversion relationship breaks down entirely.

### 4 Correct procedure and mandatory annotation for normalized comparison

Procedure:

For each run, compute *k* = ${NX}_{PEP,final}/100$(NewXylem final PEP is used as a practical proxy for the Cavitools scale ceiling, not as absolute ground truth).

Normalization is a scale calibration (per-run *k* = ${NX}_{PEP,final}/100$) required here by the absolute-fraction definition of $\mathrm{PEP}$ in the water-flux conservation analysis; it does NOT imply equivalent detection standards between the two algorithms. Cavitools’ increment gate may cause under-detection of early embolism; normalization cannot restore this lost information. Raw and normalized values are explicitly distinguished where shown.

Multiply Cavitools RelArea by $k$ to obtain normalized PEP of Cavitools:

$${Cat}_{PEP,norm,i}={Cat}_{PEP,raw,i}\times k$$

${Cat}_{PEP,norm}$ now shares the same y-axis scale as PEP of NewXylem, facilitating visual comparison of curve shapes.

Mandatory qualifying statement (must appear in figure caption or text):

Normalization is provided solely for visual comparison of scale differences and does NOT imply equivalent detection standards between the two algorithms. Cavitools’ increment gate may cause under-detection of early embolism; normalization cannot restore this lost information.

### 5   Scope of inference

**Table S13. Mathematical basis, physical interpretation, and limitations of Cavitools PEP normalization**

| Dimension | Content |
| --- | --- |
| Mathematically | The conversion$k= \frac{\sum_{j=1}^{N} E_{j}^{Cat}}{M}$ is a valid linear scaling transformation. |
| Physically | Due to increment-gated detection, the two algorithms are not equivalent; the conversion does not recover lost information. |
| In the manuscript | Normalized Cavitools PEP is used for absolute-scale comparisons; Fig. 3 also shows raw values to expose algorithmic differences. |
| Exception | The coupling-coefficient (water-flux conservation) analysis uses normalized Cavitools PEP as a physical necessity (see Section 6); normalized values are not interpreted as evidence of equivalent detection. |

Summary: Normalization is a linear scale adjustment, not evidence of equivalent detection. Raw Cavitools values remain necessary for diagnosing missed events; normalized values are used only for absolute-scale comparisons and water-flux analysis, with the limitation stated above.

### 6 Exception for quantitative dual-algorithm comparison: per-run normalization of Cavitools PEP

The raw-first principle of Section 5 has one exception, required by the definition of *RelArea* itself rather than by any external analysis: because *RelArea* is forced to 100% at the final frame of every sequence (S1.1) whereas NewXylem PEP retains its measured final absolute fraction, any quantitative comparison of the two algorithms on an absolute-fraction basis — the PEP at stomatal closure and the Weibull vulnerability curves reported in this study—requires Cavitools output to be placed on the same scale, **so** Cavitools PEP was normalized per run as ${Cat}_{PEP,norm}=RelArea\times k$, with *k* = ${NX}_{PEP,final}/100$, where ${NX}_{PEP,final}$ is the last NewXylem vein-layer PEP value; if that value is NaN or ≤0, the maximum of the series is used instead. Per run, the ratio of the normalized to the raw value equals *k* exactly.

For the 11 runs of the 2026 batch, k had a median of 0.935 (IQR 0.823–0.983). In Fig. 3, raw Cavitools PEP (dashed blue) is shown alongside normalized Cavitools PEP (solid blue); normalized values are used for the absolute-scale comparisons.

Low-k days are diagnostic, not noise. The two runs with *k* ≈ 0.55 (20260611 and 20260615) are precisely the runs on which transpiration never reached a true plateau (a long low-conductance tail and a non-converging noisy band, respectively), i.e., dehydration did not run to completion. They are retained as diagnostic low-*k* runs rather than silently corrected.
